# Integrative Multivariate Outcome-Guided Clustering for High-Dimensional Multi-Omics Data

**DOI:** 10.64898/2026.12.03.771291

**Authors:** Boyi Hu, Minghua Liu, Yuanjia Wang, Annie J. Lee

**Affiliations:** Department of Neurology, College of Physicians and Surgeons, Columbia University, New York, NY, USA; The Gertrude H. Sergievsky Center, College of Physicians and Surgeons, Columbia University, New York, NY, USA; Taub Institute for Research on Alzheimer’s Disease and the Aging Brain, Columbia University, New York, NY, USA; Department of Biostatistics, Mailman School of Public Health, Columbia University, New York, NY, USA

**Keywords:** Latent class model, high-dimensional data, clustering, Bayesian group factor analysis

## Abstract

Clustering is widely used to identify subgroups within heterogenous populations, but existing approaches often analyze high-dimensional molecular data and clinical outcomes separately or are restricted to a single omics layer or outcome. We propose MVClust, a multivariate outcome-guided clustering method that integrates high-dimensional multi-omics data with multiple correlated clinical outcomes to identify molecularly distinct and clinically relevant subgroups. MVClust uses Bayesian group factor analysis (GFA) to capture shared and layer-specific variation across omics data. Because the latent GFA factors are identifiable only up to an orthogonal transformation, we apply a singular value decomposition to the GFA loading matrix to obtain a canonical, omics-defined latent representation. Subgroup membership is then linked to these canonical latent factors through an *ℓ*_1_-penalized multinomial logistic model, allowing a sparse subset of factors to drive subgroup separation, while a multivariate outcome model simultaneously characterizes subgroup-specific covariate–outcome associations and dependence among outcomes. We establish theoretical properties for recovery of the canonical latent representation and convergence rates for the MVClust parameter estimators. Simulation studies demonstrate improved subgroup recovery and effective identification of clustering-relevant latent features compared with outcome-guided clustering methods restricted to single omics layer and single outcome and Bayesian consensus clustering. Applied to transcriptomic and metabolomic data with four plasma biomarkers from the EFIGA cohort, MVClust identifies three subgroups with distinct biomarker profiles, risk-factor associations, molecular characteristics, and longitudinal cognitive trajectories.

## 1. Introduction

Clustering is widely used to identify subgroups within heterogeneous populations, revealing molecular or phenotypic subgroups that can provide insight into disease mechanisms and support precision medicine strategies. High-throughput technologies have enabled large-scale profiling of multiple omics layers, including transcriptomics, proteomics, and metabolomics which provide a more comprehensive characterization of molecular heterogeneity across individuals and may reveal the biological drivers of distinct subgroups. However, subgroups identified from molecular data alone may not correspond to clinically meaningful heterogeneity, such as differences in disease biomarkers or progression. Most multi-omics clustering methods are unsupervised: they detect subgroups from molecular data alone and compare clinical outcomes across the identified subgroups afterward. An important question remains: How can clinical outcomes be used to guide the identification of molecularly distinct and clinically relevant subgroups from multi-omics data?

The main statistical challenges in modeling and clustering multi-omics data are the high dimensionality of each omics layer and the complex dependence structure across omics layers. Traditional unsupervised clustering methods, such as K-means (Forgy, 1965), have been widely applied to high-dimensional molecular data for subgroup discovery. However, these methods typically analyze a single omics layer and therefore cannot adequately capture the complex correlations and complementary information across multiple omics layers. A common strategy to address this limitation is to use latent factor models, which represent high-dimensional multi-omics data using a smaller set of latent variables while capturing dependence across omics layers. One popular approach is Bayesian group factor analysis (GFA) (Virtanen et al., 2012; Zhao et al., 2016), which provides a probabilistic framework for jointly modeling multiple omics layers through shared and layer-specific latent factors. Bayesian GFA and its extensions have been used to capture dependencies across omics layers while substantially reducing dimensionality (Bunte et al., 2016). Building on a similar latent-variable representation-learning framework, iCluster (Shen et al., 2012) jointly models multiple high-dimensional omics layers through a shared latent variable model while simultaneously estimating molecular subgroups, and clustering based on factor analysis handles different distributional classes (Wang and Wang, 2024; Zhao et al., 2026). Despite their success in characterizing molecular heterogeneity, these methods are unsupervised and do not use clinical outcomes to guide subgroup discovery. Although latent factor models reduce dimensionality, many factors may still be needed to capture the variation in the original multi-omics data, and only a subset of these factors may distinguish subgroups that differ in clinical outcomes. Using clinical information to select relevant latent factors can focus subgroup discovery on the molecular variation most strongly associated with clinical heterogeneity.

Outcome-guided clustering methods provide a natural framework for addressing this challenge by incorporating outcome information into subgroup discovery. Early methods focused primarily on cross-sectional outcomes with low-dimensional feature spaces (Guo et al., 2006; Molitor et al., 2010). Subsequent developments based on joint latent class models incorporated longitudinal outcome trajectories (Proust-Lima et al., 2014; Sun et al., 2019; Sohn et al., 2023; Centofanti et al., 2024), but were limited to low-dimensional predictors. More recent methods extended these models to accommodate high-dimensional covariates in longitudinal settings (Yang and Wu, 2023; Lu and Chandra, 2024), yet they did not incorporate subgroup-specific latent structures. The latest outcome-guided clustering methods (Li et al., 2024; Hu et al., 2025) can accommodate high-dimensional molecular data, but are restricted to a single omics layer and a single clinical outcome. In aging and Alzheimer’s disease (AD) research, biomarkers can provide guidance by serving as early and sensitive indicators of disease-related changes, but no single biomarker fully captures the heterogeneity of aging and AD. Integrating multiple biomarkers therefore offers complementary information for subgroup discovery. Consequently, existing approaches either cannot account for the complex dependence among multiple high-dimensional omics layers or fail to jointly model multivariate clinical outcomes. These limitations motivate the development of a unified framework that simultaneously links multiple high-dimensional molecular modalities to subgroup membership while modeling subgroup-specific associations with multivariate clinical outcomes.

Here, we develop multivariate outcome-guided clustering (MVClust), a novel method that integrates multivariate clinically meaningful outcomes with high-dimensional multi-omics data to identify molecularly distinct and clinically relevant subgroups. MVClust integrates multi-omics features and multivariate outcomes for subgroup discovery through a joint likelihood: subgroup-membership probabilities are modeled as functions of a latent multi-omics representation, while associations between covariates and multivariate outcomes are allowed to vary across subgroups. To accommodate the dependence structure across multiple omics layers while performing dimension reduction, we adopt a Bayesian GFA framework to extract low-dimensional representations that capture both shared and layer-specific variation. Because the resulting GFA latent representation is identifiable only up to an orthogonal transformation, we construct a canonical representation of the estimated factors using a singular value decomposition (SVD) of the fitted multi-omics loading matrix. We then link subgroup membership to these canonical factors through an *ℓ*_1_-penalized multinomial logistic model to identify a sparse subset of factors that contribute to subgroup separation. To account for correlations among multivariate outcomes, we introduce a structured latent variable component that models their covariance structure. Model parameters are estimated using an expectation–maximization (EM) algorithm, and statistical inference is conducted through a bootstrap procedure. We establish convergence of the recovered GFA factor representation up to an orthogonal transformation and derive convergence rates for the MVClust parameter estimators while accounting for factor-score estimation error.

The paper is organized as follows. Section 2 presents MVClust and its estimation procedure, and Section 3 establishes the theoretical properties. Section 4 evaluates its performance through simulation studies, which demonstrate improved subgroup recovery and effective identification of clustering-relevant latent features compared with existing outcome-guided clustering approaches restricted to a single omics source and a single outcome. Section 5 applies MVClust to transcriptomic and metabolomic data, together with four plasma biomarkers, from the Estudio Familiar de Influencia Genetica en Alzheimer (EFIGA) cohort, and identifies three subgroups of older adults with distinct biomarker profiles, risk-factor associations, molecular characteristics, and longitudinal cognitive trajectories. Section 6 concludes with a discussion.

## 2. Methods

In this section, we first describe how Bayesian GFA transforms high-dimensional multi-omics data into a lower-dimensional latent representation. We then present the MVClust model, which links this representation to subgroup membership and models subgroup-specific multivariate clinical outcomes (Section 2.2). Next, we describe the estimation procedure (Section 2.3) and the corresponding computational algorithm (Section 2.4). Finally, we introduce the model selection strategy (Section 2.5).

### 2.1 Bayesian GFA

To integrate data across multiple omics layers and obtain a low-dimensional representation that captures both shared and layer-specific variation, we adopt a Bayesian GFA framework. Omics features obtained from different assays, biological sources, or tissue regions may exhibit substantial dependence across layers. Suppose *M* omics layers are measured on n subjects indexed by *i* = 1, …, *n*. For *m* = 1, …, *M* , let 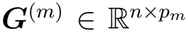 denote the data matrix for the *m*th omics data, where the *i*th row contains the *p*_*m*_-dimensional omics measurements for subject *i*. Bayesian GFA represents each omics data matrix as

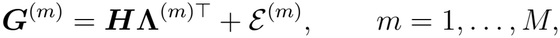

where ***H*** = (***ν***_1_, …, ***ν***_*n*_)^⊤^ ∈ ℝ^*n*×*q*^ is the latent factor-score matrix, ***ν***_*i*_ ∈ ℝ^*q*^ is the latent factor-score vector for subject 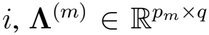 is the loading matrix for the *m*-th omics layer, and the matrix ℰ^(*m*)^ contains the corresponding random Gaussian errors.

Let

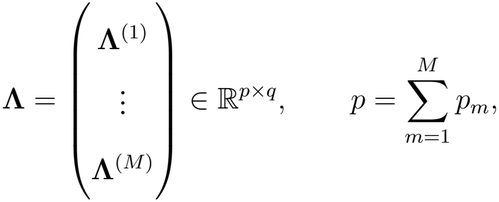

denote the stacked loading matrix across all omics layers. The latent factors can represent both shared and layer-specific sources of variation. A factor is shared when its corresponding loading column is active in multiple omics layers, thereby capturing cross-layer dependence, whereas a layer-specific factor has nonzero loadings only within a single layer. Structured sparsity-inducing priors on the loading matrices, including group-wise automatic relevance determination, spike-and-slab, and hierarchical shrinkage priors, determine which factors are active in each omics layer. As in conventional Bayesian GFA, we assume that the residual covariance of layer *m* is 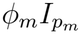, that is, one noise variance per layer. Posterior inference for the latent factor scores, loading matrices, and residual variances is usually performed using variational Bayesian methods (Virtanen et al., 2012) or Gibbs sampling (LeppÃĪaho et al., 2017).

### 2.2 MVClust Model

Building on the low-dimensional representation obtained from Bayesian GFA, MVClust integrates multi-omics information with multivariate clinical outcomes for subgroup discovery. We model subgroup-membership probabilities as functions of the latent omics representation, while allowing clinical outcome profiles and their associations with risk factors to differ across subgroups. This formulation captures heterogeneity in clinical characteristics through subgroups informed by molecular profiles.

Let ***ν***_*i*_ ∈ ℝ^*q*^ denote the latent factor scores for subject *i* under Bayesian GFA, and let ***y***_*i*_ = (*y*_*i*1_, …, *y*_*iJ*_)^⊤^ denote the multivariate clinical outcomes. For *k* = 1, …, *K*, let *f*_*y,k*_(***y***_*i*_; ***x***_*i*_) denote the conditional outcome density for subgroup *k*, where ***x***_*i*_ = (1, *x*_*i*1_, …, *x*_*iP*_)^⊤^ contains an intercept and *P* cross-sectional covariates. Let *π*_*ik*_ denote the probability that subject *i* belongs to subgroup *k*, with 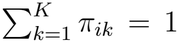. Because subgroup membership is unobserved, the outcome model for an arbitrary subject must account for all possible subgroups. We therefore marginalize over subgroup membership to obtain the conditional density of the multivariate outcomes ***y***_*i*_ given ***x***_*i*_ and ***ν***_*i*_:

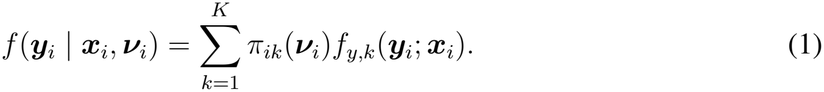

#### Canonical latent representation

Two issues remain with formulation (1). First, although Bayesian GFA reduces the dimensionality of multi-omics data, capturing substantial variation may still require many latent factors. The resulting latent representation may therefore remain high-dimensional relative to the sample size, making further selection necessary to identify directions relevant to subgroup membership. Second, the GFA latent factors ***ν***_*i*_ are identifiable only up to an orthogonal transformation. To obtain a canonical representation for downstream modeling and clearer interpretation, we apply singular value decomposition (SVD) to the stacked multi-omics loading matrix, yielding latent directions ordered by decreasing singular values. We then impose sparsity on the corresponding subgroup-membership regression coefficients to select informative canonical directions. Specifically, for the population loading matrix **Λ**_0_, write the singular value decomposition of **Λ**_0_ as **Λ**_0_ = ***V***_0_***DR***^⊤^, and define the population SVD-canonical factor scores as ***η***_*i*_ = ***R***^⊤^***ν***_*i*_. Let 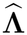 denote the stacked fitted GFA loading matrix and write its SVD as 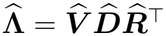. When the estimated GFA scores are stored row-wise in 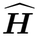, the SVD-canonical score matrix is 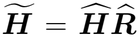, with columns ordered by decreasing singular values. Before using these scores in the subgroup-membership model, we center and scale each column across the *n* subjects to have mean zero and variance one. The resulting standardized score vector for subject *i* is denoted by 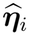. In practice, the latent representation obtained from Bayesian GFA may remain high-dimensional relative to the sample size. We therefore adopt a sparsity assumption: only a subset of the canonical multi-omics directions is associated with subgroup membership.

#### Membership model

Let ***z***_*i*_ = (*z*_*i*1_, …, *z*_*iK*_)^⊤^ denote the latent subgroup indicators, where *z*_*ik*_ = 1 if subject *i* belongs to subgroup *k* and *z*_*ik*_ = 0 otherwise. In the formulation (1), the subgroup-membership probability *π*_*ik*_(***ν***_*i*_) = Pr(*z*_*ik*_ = 1 | ***ν***_*i*_) is expressed as a function of the original GFA factor scores ***ν***_*i*_, which can also equivalently be expressed as a function of standardized SVD-canonical scores ***η***_*i*_. We therefore parameterize the subgroup-membership probabilities in the SVD-canonical coordinate system using a multinomial logistic regression:

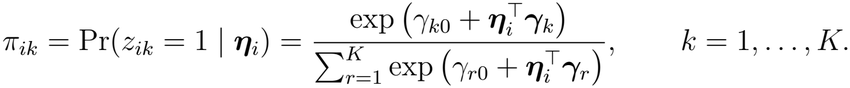

where *γ*_*k*0_ is the subgroup-specific intercept and ***γ***_*k*_ = (*γ*_*k*1_, …, *γ*_*kq*_)^⊤^ contains the coefficients associated with the SVD-canonical factors. We take the first subgroup as the reference class and impose *γ*_10_ = 0 and ***γ***_1_ = **0**. For *k* = 2, …, *K*, the vectors ***γ***_*k*_ are assumed to be sparse.

#### Outcome model

We next specify the subgroup-specific outcome models. To characterize heterogeneity in clinical outcomes, we allow associations between outcomes and covariates to differ across subgroups. Specifically, conditional on membership in subgroup *k*, the *j*th outcome is modeled as

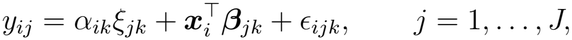

where 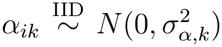 is a subject-specific random effect that induces dependence among the multiple outcomes within subject *i*. The loading *ξ*_*jk*_ determines the contribution of the shared random effect to outcome *j* in subgroup *k*. For identifiability, we set *ξ*_1*k*_ = 1 for *k* = 1, …, *K*. The vector ***β***_*jk*_ contains the subgroup- and outcome-specific fixed effects associated with ***x***_*i*_. The residual errors of subgroup *k* are independent with 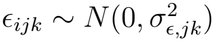.

Together, the subgroup-membership and outcome models define an outcome-guided clustering framework that integrates multi-omics information with multivariate clinical outcomes. Joint estimation of these model components allows clinical information to guide cluster identification driven by molecular profiles. Figure 1 summarizes the proposed MVClust framework and illustrates its application to cluster detection and characterization in the EFIGA cohort.

**Figure 1:**
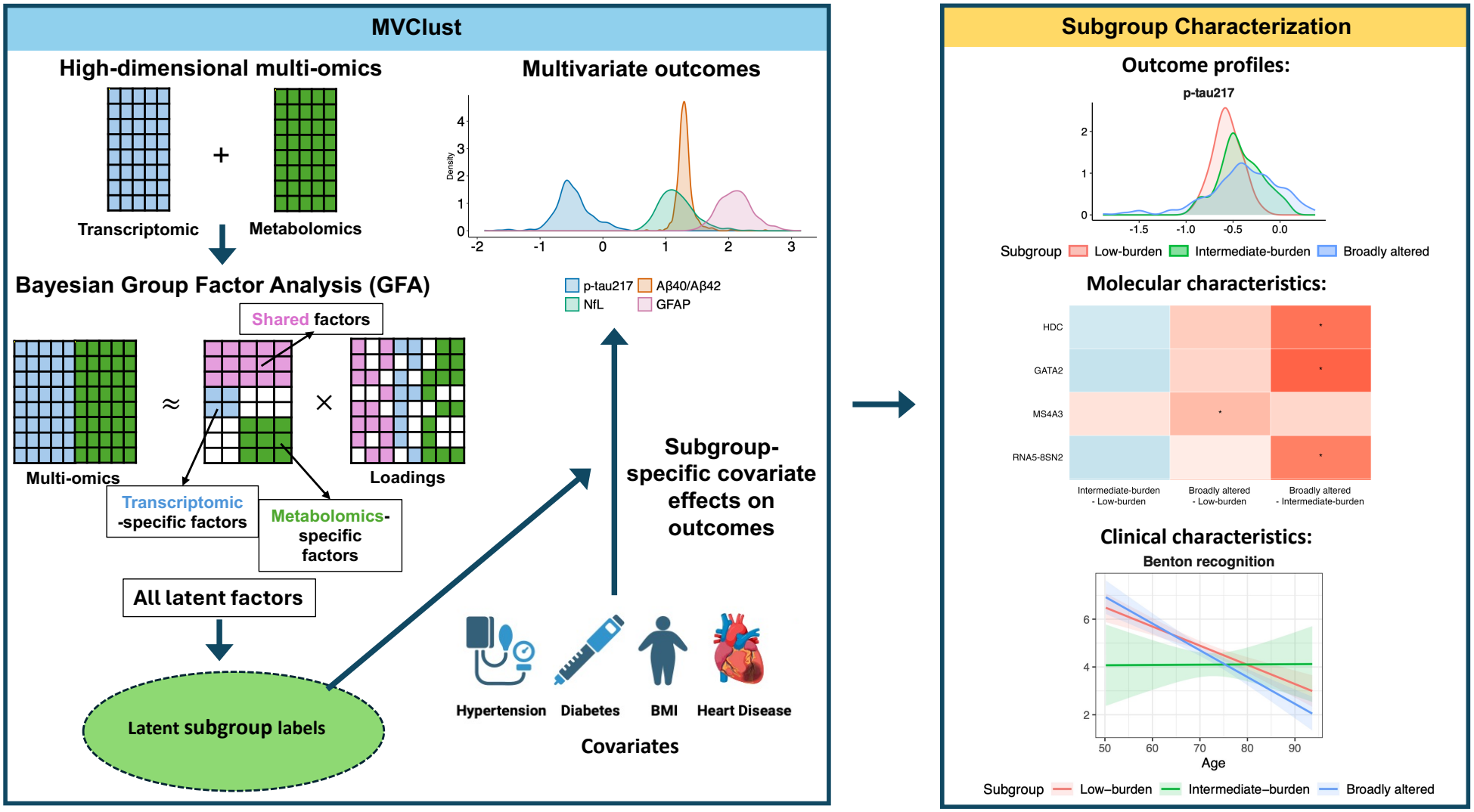
Overview of the MVClust framework and its application to EFIGA. Left, Bayesian group factor analysis (GFA) extracts shared and omics-specific latent factors from RNA-seq and metabolomic data. Following SVD canonicalization, the latent representation informs subtype-membership probabilities. MVClust integrates this representation with multivariate plasma biomarkers for outcome-guided subtype discovery, allowing associations between biomarkers and clinical covariates to differ across subtypes. Right, the three identified subtypes are characterized by log10-transformed plasma biomarker profiles (top), Gene Ontology Biological Process enrichment for Intermediate-burden versus Low-burden (middle), and subtype-specific associations between age and cognitive performance (bottom). Cognitive predictions are obtained from sex-adjusted linear mixed-effects models, with shaded bands indicating 95% confidence intervals.

### 2.3 Estimation

The latent factor scores entering the subgroup-membership model are not directly observed and are estimated from the multi-omics data under the Bayesian GFA model. These estimated scores ***η̂***_*i*_ are plugged into the subgroup-membership model and treated as fixed throughout the subsequent estimation procedure. Thus, MVClust is fitted conditionally on 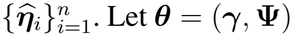 denote all the parameters of the MVClust model, where the two parameter blocks correspond to the omics based subgroup-membership model and the multivariate outcome model, respectively. Specifically, 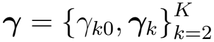 contains the parameters linking the estimated SVD-canonical multi-omics factor scores to subgroup membership, with *γ*_10_ = 0 and ***γ***_1_ = **0**, and 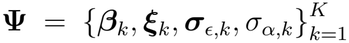 contains the parameters of the multivariate outcome model, where ***σ***_*ϵ,k*_ = (*σ*_*ϵ*,1*k*_, …, *σ*_*ϵ,Jk*_)^⊤^. Conditional on the estimated SVD-canonical factor scores, the plug-in observed-data likelihood is

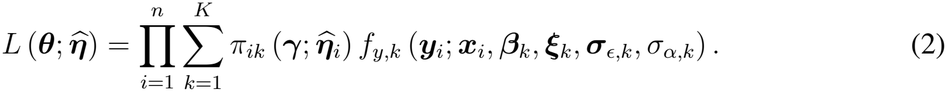

Direct maximization of (2) is computationally challenging. A common way to address this difficulty is to use the expectation–maximization (EM) algorithm, which treats latent variables as missing data. In our model, these variables are the latent subgroup indicators ***z***_*i*_ = (*z*_*i*1_, …, *z*_*iK*_)^⊤^ and the subject-specific random effects ***α***_*i*_ = (*α*_*i*1_, …, *α*_*iK*_)^⊤^. Then the complete data becomes 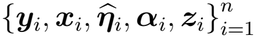. Let *f*_*y,k*|*α*_ (*y*_*ij*_; *α*_*ik*_, ***x***_*i*_, ***β***_*jk*_, *ξ*_*jk*_, *σ*_*ϵ,jk*_) denote the conditional density of outcome *j* given *α*_*ik*_ and *z*_*ik*_ = 1, and let *f*_*α,k*_(*α*_*ik*_; *σ*_*α,k*_) denote the random-effect density. The complete-data log-likelihood is

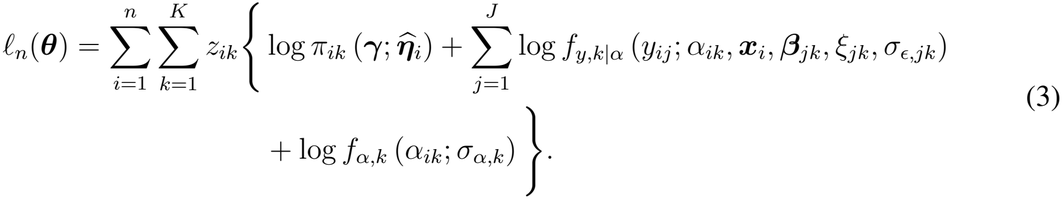

The complete-data log-likelihood (3) can be further decomposed as

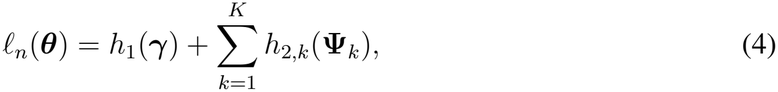

where

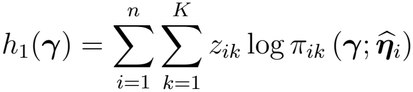

is the contribution from the subgroup-membership model, and

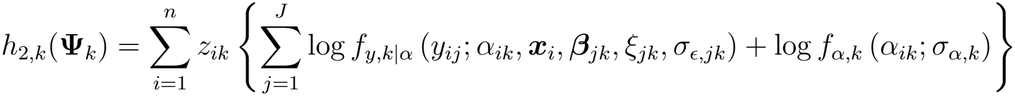

is the contribution from the outcome model for subgroup *k*. To encourage a sparse set of SVD-canonical multi-omics factors to be associated with subgroup membership, we maximize the penalized objective

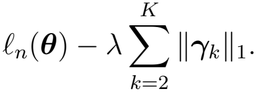

### 2.4 Algorithm for Model Fitting

We develop an EM algorithm for model fitting based on the complete-data likelihood. We first derive the marginal distribution of the outcome vector ***y***_*i*_ within subgroup *k* by integrating out *α*_*ik*_:

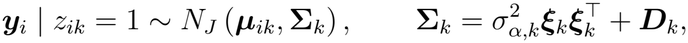

where 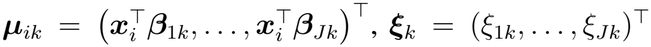, and 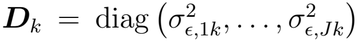.

Then the EM algorithm proceeds as follows.

#### E-step

Given the current parameter estimates ***θ***^(*s*)^, we compute the posterior probability that subject *i* belongs to subgroup *k*:

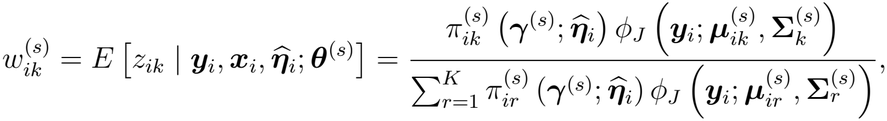

where *ϕ*_*J*_ (·; ***µ*, Σ**) denotes the *J*-dimensional Gaussian density. We also compute the first two conditional moments of the random effect *α*_*ik*_ for each individual and subgroup:

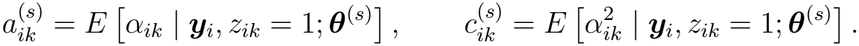

Under the Gaussian outcome model, 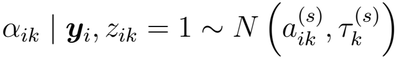, where

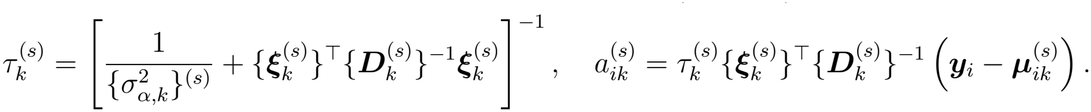

The second conditional moment is 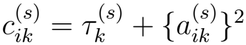.

#### M-step

As shown in (4), the maximization of the penalized objective decomposes into the separate maximization of two independent components. Therefore, at iteration *s*+1, the subgroup-membership parameters and the outcome-model parameters are updated separately.

Given the posterior subgroup weights 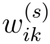, the coefficients ***γ*** are updated by solving the *ℓ*_1_-penalized weighted multinomial logistic regression problem

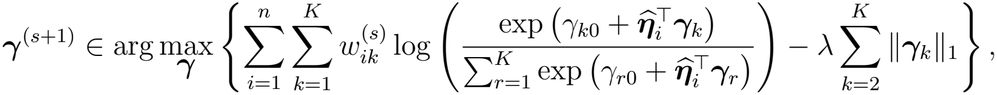

with *γ*_10_ = 0 and ***γ***_1_ = **0**. For the multivariate outcome model, let 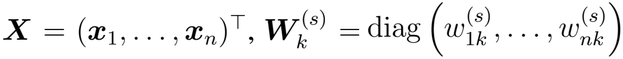, and define 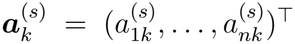. Also let ***y***_·*j*_ = (*y*_1*j*_, …, *y*_*nj*_)^⊤^. For *j* = 2, …, *J*, the regression coefficient ***β***_*jk*_ and the outcome-specific loading *ξ*_*jk*_ are updated jointly as

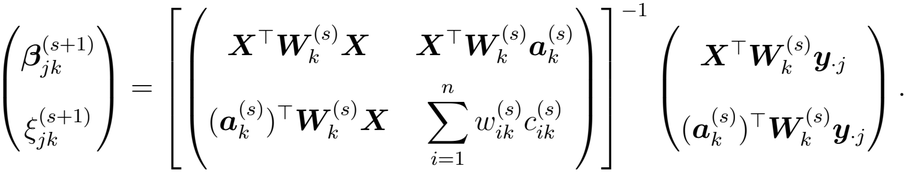

For the reference outcome *j* = 1, the loading is fixed at 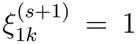 for identifiability, and the regression coefficient is updated as

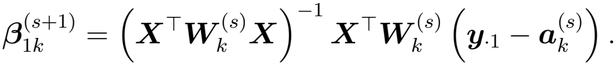

The residual variance for outcome *j* in subgroup *k* is updated by

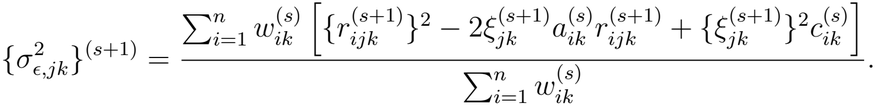

where 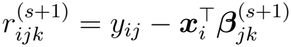. Finally, the random-effect variance is updated as

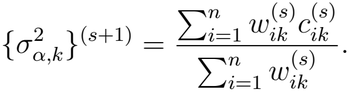

The E-step and M-step are repeated until convergence.

### 2.5 Model Selection

To determine the degree of sparsity in the subgroup membership model and the number of subgroups in MVClust, we evaluated the performance of candidate values of *K* and *λ* using repeated 5-fold or 10-fold cross-validation. For each combination of K and λ, MVClust was fitted using the fixed SVD-canonical multi-omics representation described above. The negative observed-data log-likelihood evaluated on the held-out subjects was used as the validation loss. The values of K and λ minimizing the validation loss were selected.

## 3. Theoretical Properties

MVClust is fitted in two stages. We first apply Bayesian GFA and SVD canonicalization to estimate the canonical factor scores, and then fit the subgroup model conditional on these estimates. Our theoretical analysis follows these two stages. Theorem 1 establishes that the leading estimated canonical scores recover their true counterparts at rate *ω*_*n*_. Theorem 2 gives a convergence rate for the MVClust estimators when the estimated scores replace the true scores.

To establish the score-recovery result in Theorem 1, we first separate the covariance due to latent factors from that due to residual noise. Previous Bayesian factor-model studies have addressed high-dimensional covariance modeling (Bhattacharya and Dunson, 2011) and posterior contraction of covariance structures (Pati et al., 2014; Chandra et al., 2025; Ohn and Kim, 2022). In our model, the population covariance has the decomposition

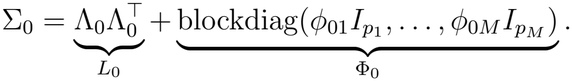

Here *L*_0_ describes the covariance due to latent factors acting within or across views, while Φ_0_ describes residual noise. The residual variance is constant within each view but may differ across views. Under this structure and the view-size condition stated in Lemma 1 in Section S1 of the Supplementary Materials, an operator-norm error bound for Σ_0_ implies bounds of the same order for *L*_0_ and Φ_0_.

Let *X*_*i*_ = Λ_0_*ν*_*i*_ + *ε*_*i*_, where *ν*_*i*_ ∼ *N* (0, *I*_*q*0_) and *ε*_*i*_ ∼ *N* (0, Φ_0_) are independent, and write Λ_0_ = *V*_0_*DR*^⊤^. The true SVD-canonical factor scores are *η*_*i*_ = *R*^⊤^*ν*_*i*_ with dimension *q*_0_. For a stationary GFA draw (Λ^(*t*)^, Φ^(*t*)^) with Λ^(*t*)^ ∈ ℝ^*p*×*q*^ of rank *q* ⩾ *q*_0_, let 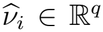 be the posterior-mean factor score under the fitted rank-*q* GFA model. Write 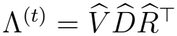 and define 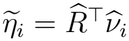. For *j* = 1, …, *q*, define the standardized estimated canonical scores as

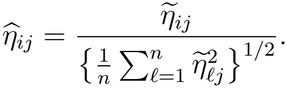

The following theorem compares the leading *q*_0_ coordinates of 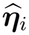with the true canonical scores *η*_*i*_.

### Theorem 1

*Suppose Assumptions* ***(A1)****–****(A3)*** *and the SVD ordering and sign conventions* ***(O)****–****(S)*** *of Section S1 in Supplementary Materials hold. Let s denote the factor-strength scale and* 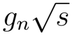 *a lower bound on the gap between consecutive nonzero singular values of* Λ_0_, *as in* ***(A2)***. *Let* 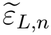 *denote the operator-norm posterior contraction rate under the Bayesian GFA model for L* = ΛΛ^⊤^ *toward L*_0_, *relative to the scale s of L*_0_, *and ε*_Φ,*n*_ *the operator-norm rate for* Φ *toward* Φ_0_, *as specified in* ***(A3)***. *Define*

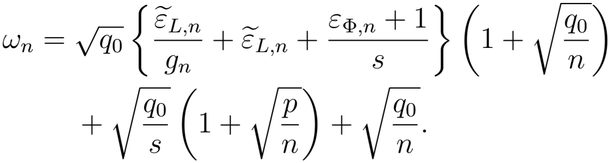

*If ω*_*n*_ = *o*(1) *and* log *q*_0_ = *o*(*n*), *then*

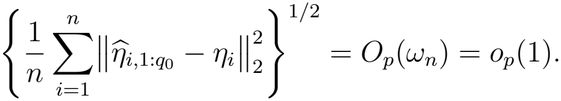

Let

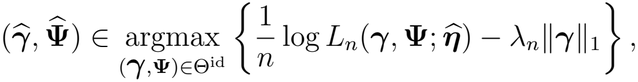

where 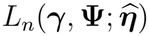 is the observed-data likelihood defined in (2), evaluated at the standardized conditional-expectation scores 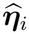of Theorem 1. This is the penalized observed-data criterion maximized by the EM algorithm of Section 2.4, divided by *n*, with *λ* = *nλ*_*n*_.

### Theorem 2

*Suppose the assumptions of Theorem 1 and Conditions* ***(B1)****–****(B8)*** *of Section S2 in Supplementary Materials hold. Let s*_*γ*_ *denote the number of nonzero entries of the true membership coefficients γ*_0_ = (***γ***_0,2_, …, ***γ***_0,*K*_), *all of which lie in the q*_0_ *informative canonical directions*

*by* ***(B6)***. *With ω*_*n*_ *as in Theorem 1, define*

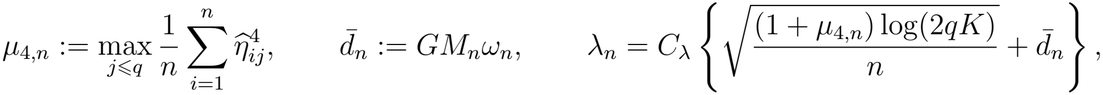

*where G is the coefficient bound in* ***(B2)*** *and the slowly diverging deterministic sequence M*_*n*_ *and constant C*_*λ*_ *are specified in* ***(B8)***. *Then the estimator* 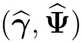 *defined above satisfies*

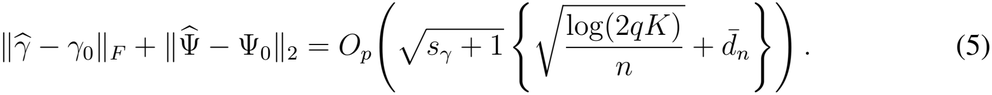

The proof of Theorem 2 uses the estimator only through the first-order optimality condition of the penalized criterion and its location in a neighborhood of the truth. Hence (5) also holds for any stationary point of the criterion that lies in that neighborhood with probability tending to one.

### Remark 1

Although each SVD-canonicalized GFA posterior-mean score column is standardized, a few subjects may still have unusually large scores. Such observations can amplify empirical fluctuations in the observed-data likelihood as the membership coefficients *γ* vary. The maximal empirical fourth moment *μ*_4,*n*_ measures this unevenness in the fitted scores and adjusts the tuning level *λ*_*n*_ accordingly: a larger value strengthens the *ℓ*_1_ penalty on *γ*. Under **(B7)**, *μ*_4,*n*_ = *O*_*p*_(1), so the stochastic part of *λ*_*n*_ retains the usual 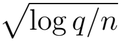 order. Separately, 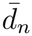 is a high-probability bound on the across-subject root-mean-square error in the true subgroup-membership linear predictors caused by replacing the true *q*_0_ SVD scores *η*_*i*_ with their estimated leading scores 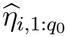.

## 4. Simulation

In this section, we conduct comprehensive simulation studies to evaluate the performance of MVClust. We first describe the data-generating scenarios and the evaluation metrics in Section 4.1, and then report the results in Section 4.2.

### 4.1 Data generation and evaluation metrics

We conducted simulation studies with three goals: to compare subgroup recovery with existing methods, to assess the estimation accuracy of the membership and outcome models, and to evaluate model selection. We considered three simulation scenarios with sample sizes *n* = 200, 400, and 600, *K* = 3 latent classes, *M* = 2 high-dimensional omics layers with *p*_1_ = 1000 and *p*_2_ = 800 features, and *J* = 3 continuous outcomes. For each scenario and sample size, we generated 100 replicate data sets. Across the three scenarios, we evaluated MVClust under different relationships between subgroup-relevant latent signals and major directions of variation in the multi-omics data. Scenarios 1 and 2 shared the same 29-dimensional population latent structure, with both shared and layer-specific factors, and the same sparse subgroup-membership mechanism based on five latent factors. They differed only in how these five factors were aligned with the population SVD directions. In Scenario 1, the loading structure was constructed so that at least 95% of the overall subgroup-related signal was concentrated in the first five SVD-canonical factors, so subgroup-relevant information was closely aligned with the dominant directions of multi-omics variation. Scenario 2 was designed to separate subgroup relevance from overall omics variation. While retaining the same underlying subgroup mechanism as Scenario 1, the most informative subgroup-relevant factors were positioned at SVD ranks 1, 2, 6, 10, and 14, with at least 95% of the overall subgroup signal concentrated in these directions. Scenario 3 was a more challenging setting, with a higher-dimensional latent representation with 80 population SVD factors and an exactly sparse subgroup-membership mechanism in which 20 factors were informative. The first eight SVD factors represented dominant signals and jointly accounted for 97% of the total squared subgroup-membership coefficient energy, whereas the remaining 12 informative factors had weaker effects and were dispersed across non-leading SVD ranks. This scenario therefore combines strong leading signals with weaker subgroup information distributed over a broad range of the SVD spectrum.

In all scenarios, two binary covariates were independently generated from Bernoulli(0.5) to mimic vascular risk indicators. A subject-specific latent random effect, generated from a standard normal distribution, induced dependence among the three continuous outcomes. Conditional on latent class membership, the outcomes were generated from class-specific linear models with covariate effects, random-effect loadings, and Gaussian random noises. Details of the data-generating models are in Section S3 of the Supplementary Materials. We compared MVClust with Bayesian consensus clustering (BCC) and ogClust, an outcome-guided clustering method restricted to a single omics layer and a single outcome, which we applied to each outcome separately. Clustering performance was measured by the adjusted Rand index (ARI), which measures the agreement between the estimated subgroup assignments and the true latent class labels while correcting for agreement expected by chance. Estimation accuracy was measured by the normalized mean squared error (NMSE) and normalized bias of the model parameters, and by the mean squared error of the estimated membership probabilities. Before computing these quantities, we matched the estimated class labels, and for the multinomial model the SVD-derived factors, to their true counterparts to account for label switching and factor permutation. We also compared cross-validation (CV), AIC, and BIC for selecting the tuning parameter and the number of subgroups.

### 4.2 Simulation Results

Across Scenarios 1–3, the ARI of MVClust increased with sample size in all three scenarios, from 0.599 to 0.667 in Scenario 1, from 0.577 to 0.650 in Scenario 2, and from 0.614 to 0.684 in Scenario 3 as n increased from 200 to 600. In contrast, BCC and ogClust had substantially lower ARIs than MVClust across all settings (at most 0.07 for BCC and 0.14 for ogClust across the three outcomes). The lower ARI of BCC likely reflects how subgroup structure is embedded in the simulated data. The subgroups were not generated to form directly separable groups in the observed omics feature space. Instead, subgroup membership depended on latent factors underlying the multi-omics observations. Although the outcomes may exhibit a clearer subgroup structure, BCC seeks a consensus clustering supported across the different data sources. Because the two omics layers do not directly exhibit the same well-separated clustering pattern, the outcome-driven partition may not be strongly represented in the consensus clustering.

We further examined the estimation accuracy for the multinomial subgroup-membership model and the subgroup-specific outcome model. As shown in Table 2, estimation generally improved with sample size across Scenarios 1–3. For the CV-selected models, the NMSE of the multinomial model parameters decreased from 0.810 to 0.617 in Scenario 1, from 0.928 to 0.812 in Scenario 2, and from 0.991 to 0.669 in Scenario 3 as n increased from 200 to 600. The NMSE of the outcome-model parameters decreased more substantially, from 0.124 to 0.031, from 0.091 to 0.035, and from 0.156 to 0.042, respectively. The mean squared error of estimated membership probability also decreased with sample size, reaching 0.012, 0.017, and 0.018 at n = 600 in Scenarios 1-3, and normalized bias was generally small, particularly at larger sample sizes. Detailed tuning-parameter and cluster-number selection results are in the Supplementary Section S4. Overall, compared with AIC and BIC, CV provided the most robust model-selection performance across sample sizes, achieving increasingly accurate recovery of the true number of subgroups while retaining a relatively small subset of subgroup-informative SVD-canonical factors.

## 5. Application to EFIGA

### 5.1 Cohort and Data Description

We apply MVClust to the Estudio Familiar de Influencia Genética en Alzheimer (EFIGA), a longitudinal, family-based cohort of Caribbean Hispanic older adults recruited since 1998 in the Dominican Republic, Puerto Rico, and New York (Vardarajan et al., 2014). Caribbean Hispanics have a higher risk of late-onset Alzheimer’s disease (AD) than non-Hispanic Whites (Lee et al., 2011), yet they remain underrepresented in multi-omics studies of neurodegeneration (Kalia et al., 2026). EFIGA measured four plasma biomarkers of distinct disease processes: p-tau217 and A*β*40/A*β*42 for tau and amyloid pathology, neurofilament light chain (NfL) for neuroaxonal injury, and glial fibrillary acidic protein (GFAP) for astrocytic activation, with higher values indicating greater pathology. Because these processes vary in severity across individuals, no single biomarker captures the heterogeneity of aging and AD. Transcriptomic and metabolomic profiles may reveal the molecular states that underlie this heterogeneity.

In this study, we investigate whether multi-omics and biomarker data jointly identify subgroups of older adults that differ both biologically and clinically. This is challenging because the omics layers are high-dimensional and dependent, the biomarkers are correlated, and risk-factor effects may differ across subgroups. We address four questions: (1) Do the data identify subgroups with distinct biomarker and clinical profiles? (2) Do risk-factor associations with the biomarkers differ across subgroups? (3) Do the subgroups differ in cognitive trajectories, although cognition was not used in fitting? and (4) Which molecular features characterize the subgroups?

We analyzed 611 EFIGA participants (one per pedigree) with transcriptomic (3,291 features) and metabolomic (2,747 features) profiles and all four biomarkers. In MVClust, the four biomarkers are the outcomes, the transcriptomic and metabolomic data define subgroup membership, and the covariates, which have subgroup-specific effects, are age, sex, education, APOE *ε*4 (the strongest common genetic risk factor for late-onset AD), and vascular and metabolic factors (hypertension, diabetes, heart disease, and body mass index [BMI]). Longitudinal cognitive measures (Mukherjee et al., 2023), not used in model fitting, provide an independent clinical characterization.

### 5.2 Results for EFIGA data

According to five-fold cross-validation, the MVClust model with *K* = 3 and *λ* = 0.01 had the lowest validation loss. Based on their overall clinical and molecular profiles, we named the three subgroups Low-burden, Intermediate-burden, and Broadly altered. The subgroups differed in their plasma biomarker profiles, associations between risk factors and biomarkers, cognitive trajectories, and molecular characteristics.

#### 5.2.1 Subgroup identification and biomarker profiles

Our first goal was to determine whether jointly modeling multi-omics data and four plasma biomarkers identifies subgroups with distinct biomarker and clinical profiles. We applied Bayesian GFA with 200 factors to the transcriptomic and metabolomic data, which explained approximately 45% of the total variation (Figure S1), and obtained canonical factors by SVD (Section 2.2). The canonical factors captured variation in both omics layers: some loaded mainly on transcripts (e.g., factors 1 and 2) and others mainly on metabolites (e.g., factors 5, 6, and 15) (Figure 2). Using these factors, MVClust identified three subgroups by 5-fold cross-validation (Supplementary Section S5): Low-burden (n = 304, 49.8%), Intermediate-burden (n = 52, 8.5%), and Broadly altered (n = 255, 41.7%) (Supplementary Table S3). The three subgroups carried distinct biomarker signatures (Figure 3a). The Low-burden subgroup had the lowest mean levels of all four biomarkers, whereas the other two subgroups differed in which biomarkers were elevated: the Intermediate-burden subgroup had the highest mean A*β*40/A*β*42 and NfL, and the Broadly altered subgroup had the highest mean p-tau217 and GFAP (log10 scale). Importantly, the proportion with clinical AD, which was not used in model fitting, differed across subgroups (13.5%, 21.2%, and 32.2%, respectively; p *<* 0.001), supporting the clinical relevance of subgroups defined from omics and biomarkers alone.

**Figure 2:**
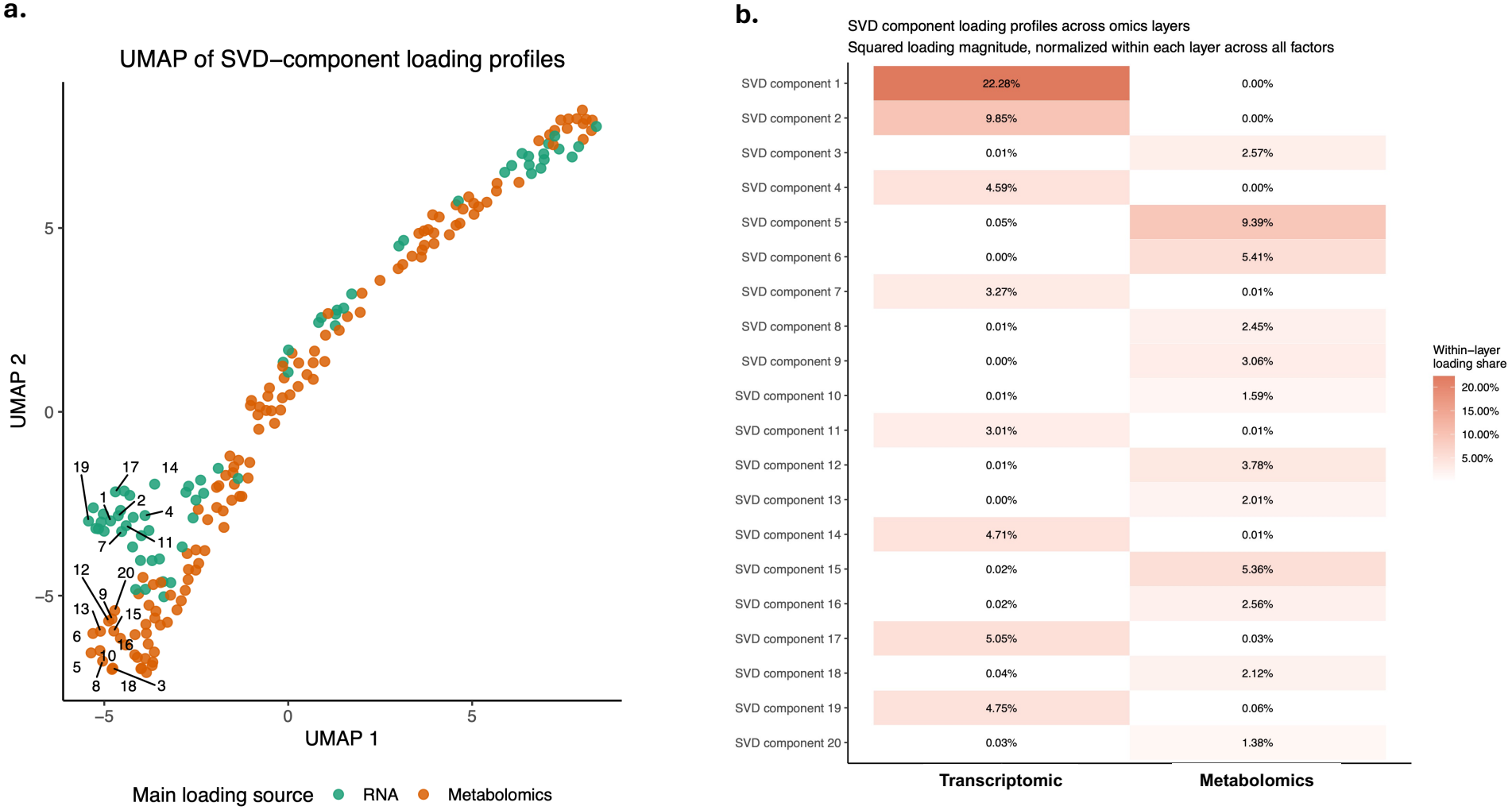
Loading structure of SVD-canonical components derived from Bayesian group factor analysis (GFA). a, UMAP visualization of 200 SVD components using normalized absolute feature loadings. Points are colored by the omics layer with the larger sum of squared loadings. Numbers identify the first 20 components, ordered by decreasing singular values. b, Loading profiles of the first 20 SVD components across transcriptomics and metabolomics. Percentages represent each component’s share of the total squared loading magnitude within an omics layer, normalized across all 200 components; they do not represent percentages of variance explained.

**Figure 3:**
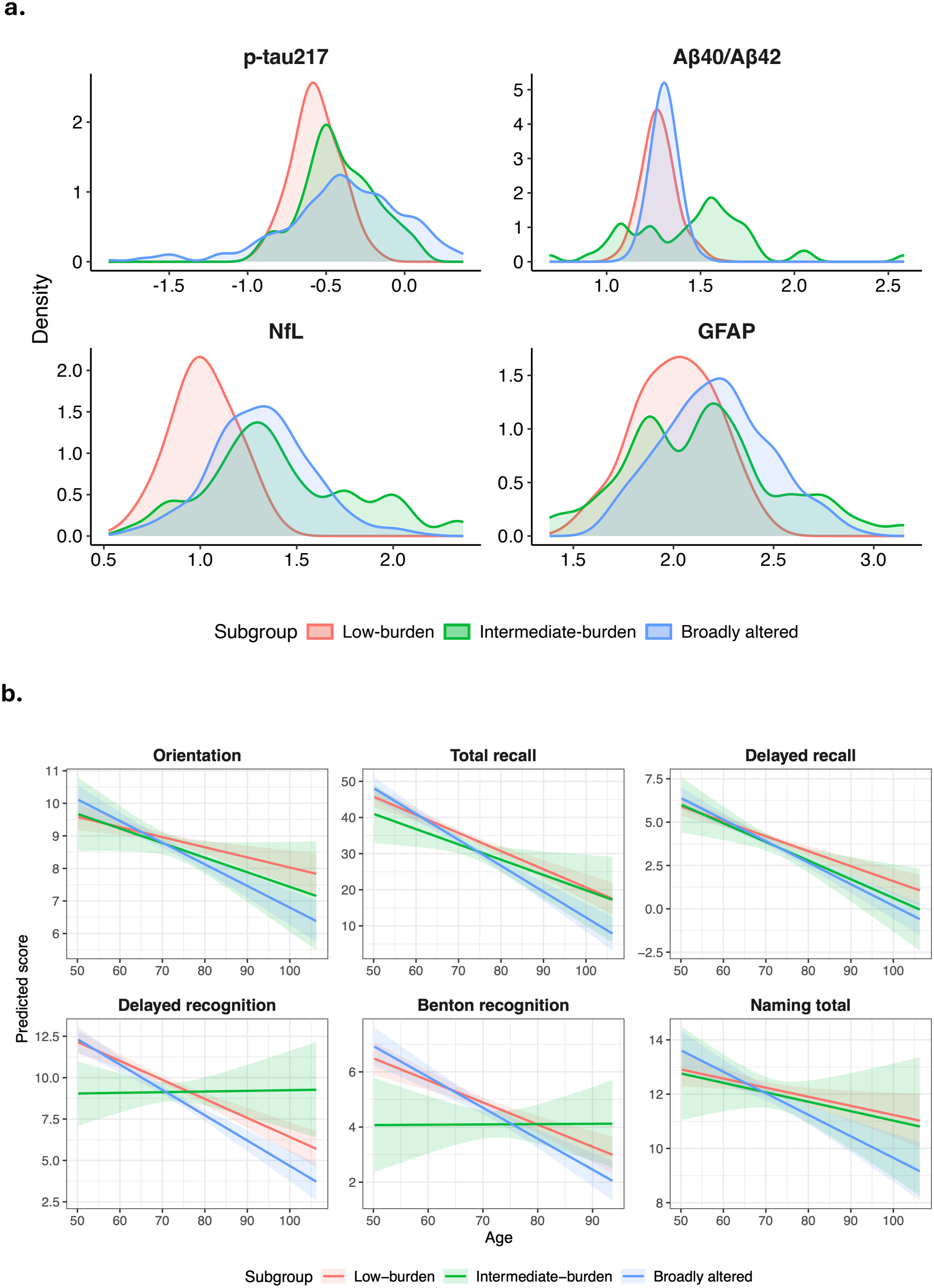
Clinical characteristics of MVClust-identified aging subgroups. a, Distributions of log10-transformed plasma p-tau217, A*β*40/A*β*42, NfL, and GFAP across the three subgroups. b, subgroup-specific predicted cognitive trajectories across age for orientation, total recall, delayed recall, delayed recognition, Benton recognition, and naming total. Predictions were obtained from separate linear mixed-effects models with age, sex, subgroup, and age-by-subgroup interactions as fixed effects and participant-specific random intercepts.

#### 5.2.2 Subgroup-specific risk-factor associations

To characterize subgroup-specific risk-factor associations, we examined the estimated association of each of the eight risk factors with each of the four plasma biomarkers within each subgroup (Web Table 1). We constructed 95% confidence intervals using a participant-level bootstrap with 200 replicates. In each bootstrap replicate, we sampled participants with replacement, carrying forward their biomarker values, covariates, and previously estimated SVD-canonicalized GFA scores. We then refitted MVClust with *K* = 3 and *λ* = 0.01. The associations varied substantially across subgroups. Age, the strongest risk factor for AD, was associated with higher NfL and GFAP, indicating greater neuroaxonal injury and astrocytic activation, in both the Low-burden and Broadly altered subgroups. Its link to core AD pathology differed: age was associated with higher amyloid burden (A*β*40/A*β*42) only in the Low-burden subgroup (*β* = 0.020, 95% CI: 0.008–0.038) and with higher tau pathology (p-tau217) only in the Broadly altered subgroup (*β* = 0.043, 95% CI: 0.016–0.066). Notably, APOE *ε*4 was associated with higher p-tau217 in both the Low-burden (*β* = 0.318, 95% CI: 0.113–0.559) and Broadly altered (*β* = 0.750, 95% CI: 0.446–1.152) subgroups, with the Broadly altered estimate more than twice as large, although the CIs overlap. Only in the Broadly altered subgroup was APOE *ε*4 also associated with higher A*β*40/A*β*42 (*β* = 0.311, 95% CI: 0.111–0.579), consistent with its known role in amyloid deposition, and diabetes with higher NfL (*β* = 0.531, 95% CI: 0.206–0.927). In the Intermediate-burden subgroup, higher BMI was associated with lower A*β*40/A*β*42 and GFAP, female sex with lower A*β*40/A*β*42, and hypertension with higher NfL. These results show that risk factors relate to different biomarkers in different subgroups.

**Table 1:** Clustering performance of different methods measured by the adjusted Rand index (ARI).

| Scenario | *n* | MVClust (CV) | BCC | ogClust<br>(Outcome 1 / 2 / 3) |
|---|---|---|---|---|
| 1 | 200 | 0.599 | 0.046 | 0.098 / 0.039 / 0.051 |
|  | 400 | 0.650 | 0.032 | 0.112 / 0.042 / 0.040 |
|  | 600 | 0.667 | 0.024 | 0.124 / 0.045 / 0.046 |
| 2 | 200 | 0.577 | 0.030 | 0.097 / 0.042 / 0.049 |
|  | 400 | 0.639 | 0.029 | 0.046 / 0.034 / 0.039 |
|  | 600 | 0.650 | 0.025 | 0.125 / 0.049 / 0.049 |
| 3 | 200 | 0.614 | 0.062 | 0.123 / 0.055 / 0.067 |
|  | 400 | 0.668 | 0.066 | 0.138 / 0.062 / 0.061 |
|  | 600 | 0.684 | 0.063 | 0.128 / 0.053 / 0.055 |

#### 5.2.3 Subgroups differ in longitudinal cognitive trajectories

To investigate whether subgroups derived without cognitive data capture clinically meaningful heterogeneity, we compared longitudinal trajectories across 15 cognitive measures in four domains: memory, language, executive function, and visuospatial function (Supplementary Table S3; Figure 3b; Web Table 2). Higher scores indicate better performance. For each measure, we fitted a linear mixed-effects model with age, sex, subgroup, and the age-by-subgroup interaction as fixed effects and a participant-specific random intercept. Overall, the subgroups differed in cognitive decline, mainly in memory. The age-by-subgroup interaction was significant (*p <* 0.05) for all five memory measures and one of five language measures, but for none of the executive function or visuospatial measures. Compared to the Low-burden subgroup, the Broadly altered subgroup declined faster in orientation (*β* = −0.04, *p* = 0.007), total recall (*β* = −0.21, *p* = 0.022), delayed recall (*β* = −0.04, *p* = 0.040), and naming (*β* = −0.05, *p* = 0.029), where *β* is the additional annual change in score. In contrast, relative to the Low-burden subgroup, the Intermediate-burden subgroup declined more slowly in delayed recognition (*β* = 0.12, *p* = 0.009) and Benton recognition (*β* = 0.08, *p* = 0.040), despite elevated A*β*40/A*β*42 and NfL, indicating possible cognitive resilience in recognition memory.

**Table 2:** Estimation performance under Scenarios 1–3. NMSE denotes the normalized mean squared error, NMSE 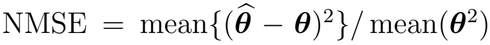 mean(***θ***^2^) and NBias denotes the normalized bias, NBias = mean 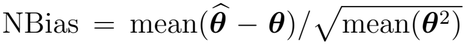where ***θ*** denotes the true parameter of interest and 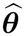 its estimate. For the multinomial logistic model, NMSE and NBias are calculated after matching the estimated class labels and SVD-derived latent factors to their true counterparts, accounting for factor permutation and sign indeterminacy. Probability MSE measures the mean squared difference between the estimated and true class-membership probabilities from the multinomial logistic model, after matching the estimated class labels to the true classes. For the outcome model, NMSE and NBias are calculated after matching the estimated class labels to their true counterparts.

| Scenario | *n* | Method | Multinomial |  | Outcome |  | Prob. |
|  |  |  | NMSE | NBias | NMSE | NBias | MSE |
|---|---|---|---|---|---|---|---|
| 1 | 200 | CV | 0.810 | -0.003 | 0.124 | 0.061 | 0.029 |
|  |  | AIC | 0.809 | 0.001 | 0.118 | 0.047 | 0.031 |
|  |  | BIC | 0.911 | -0.004 | 0.123 | 0.059 | 0.054 |
|  | 400 | CV | 0.650 | 0.002 | 0.050 | 0.036 | 0.016 |
|  |  | AIC | 0.728 | 0.005 | 0.051 | 0.035 | 0.024 |
|  |  | BIC | 0.841 | 0.002 | 0.050 | 0.033 | 0.043 |
|  | 600 | CV | 0.617 | -0.001 | 0.031 | 0.026 | 0.012 |
|  |  | AIC | 0.667 | 0.000 | 0.031 | 0.025 | 0.018 |
|  |  | BIC | 0.820 | -0.001 | 0.032 | 0.022 | 0.039 |
| 2 | 200 | CV | 0.928 | -0.007 | 0.091 | 0.006 | 0.035 |
|  |  | AIC | 0.923 | -0.004 | 0.090 | 0.004 | 0.035 |
|  |  | BIC | 0.977 | -0.005 | 0.088 | 0.002 | 0.063 |
|  | 400 | CV | 0.871 | -0.004 | 0.035 | 0.003 | 0.020 |
|  |  | AIC | 0.897 | -0.002 | 0.034 | 0.002 | 0.027 |
|  |  | BIC | 0.960 | -0.001 | 0.036 | -0.001 | 0.053 |
|  | 600 | CV | 0.812 | 0.001 | 0.035 | 0.000 | 0.017 |
|  |  | AIC | 0.830 | 0.002 | 0.035 | 0.000 | 0.021 |
|  |  | BIC | 0.925 | 0.003 | 0.035 | -0.002 | 0.047 |
| 3 | 200 | CV | 0.991 | 0.001 | 0.156 | -0.006 | 0.028 |
|  |  | AIC | 1.069 | 0.003 | 0.156 | -0.008 | 0.030 |
|  |  | BIC | 0.994 | 0.001 | 0.149 | -0.010 | 0.064 |
|  | 400 | CV | 0.852 | 0.005 | 0.053 | 0.005 | 0.020 |
|  |  | AIC | 0.855 | 0.006 | 0.053 | 0.005 | 0.021 |
|  |  | BIC | 0.956 | 0.001 | 0.057 | 0.004 | 0.056 |
|  | 600 | CV | 0.669 | 0.000 | 0.042 | -0.004 | 0.018 |
|  |  | AIC | 0.697 | -0.001 | 0.042 | -0.004 | 0.021 |
|  |  | BIC | 0.883 | 0.001 | 0.044 | -0.006 | 0.048 |

#### 5.2.4 Molecular features characterize the subgroups

To identify the molecular features that characterize the subgroups, we first ranked transcriptomic and metabolomic features by importance scores derived from the fitted MVClust model based on the 200 Bayesian GFA factors, which quantify each feature’s contribution to subgroup separation (Supplementary Section S5), and compared the 50 highest-ranked features between subgroups using linear regression on covariate-adjusted, normalized omics profiles. Since the GFA representation included only a subset of the measured genes, we then performed differential gene expression (DGE) and gene set enrichment analyses across all genes to identify additional subgroup-associated genes and pathways (Figure 4b).

**Figure 4:**
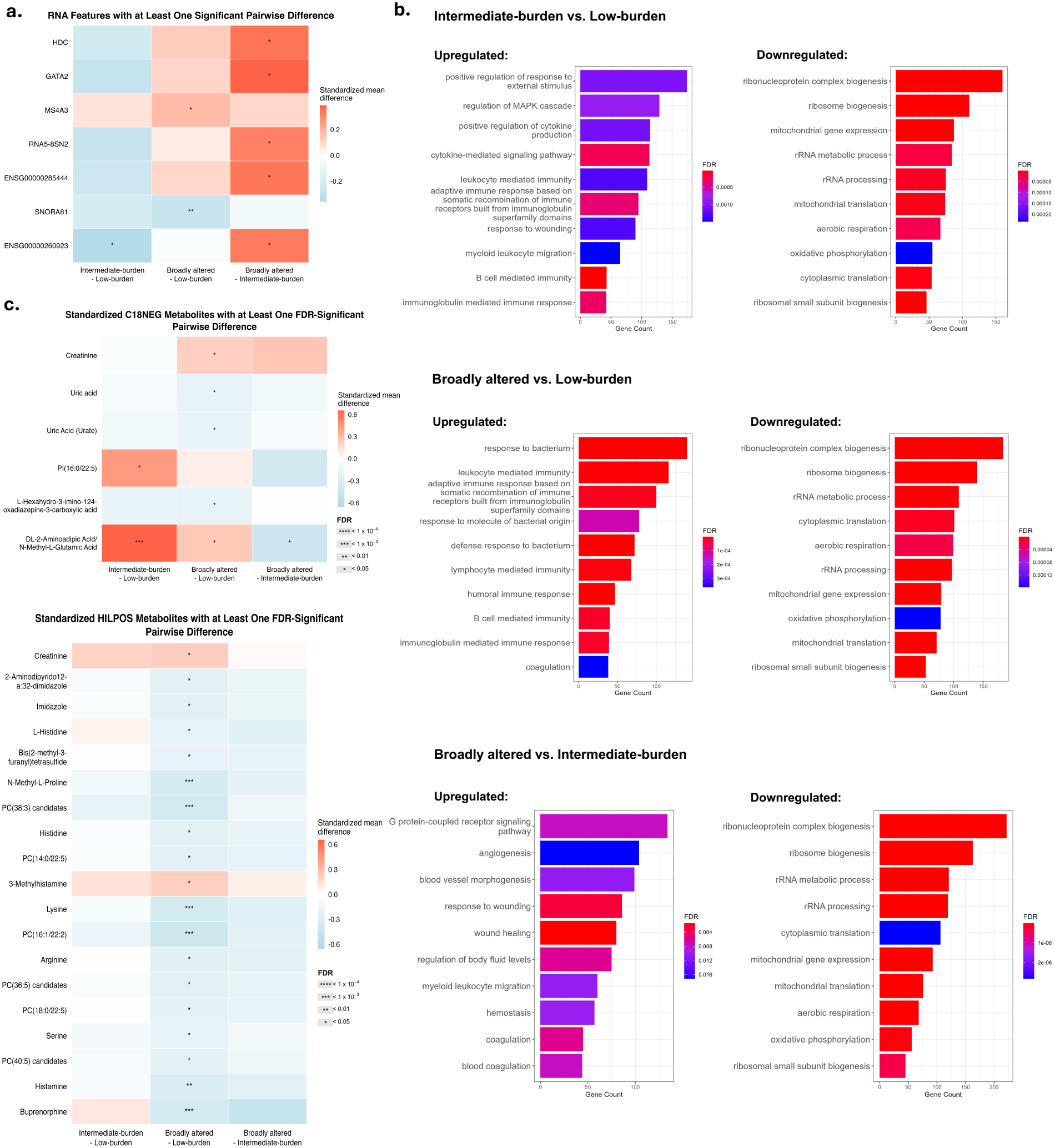
Molecular characteristics of the MVClust-identified subgroups. **a**, Pairwise differences in selected transcriptomic features with at least one unadjusted *P <* 0.05. **b**, Gene Ontology (GO) Biological Process enrichment results. **c** Pairwise differences in selected metabolomic features from the HILPOS and C18NEG platforms with at least one unadjusted *P <* 0.05.

The Broadly altered subgroup showed a broad transcriptional signature that was most evident at the pathway level (Figure 4b). Compared with the Low-burden subgroup, the Broadly altered subgroup had upregulated immune-related processes, including defense response to bacterium and humoral immune response, consistent with its higher GFAP, and downregulated ribosome biogenesis, mitochondrial translation, and oxidative phosphorylation (Web Table 7). Compared with the Low-burden subgroup, the Intermediate-burden subgroup showed the same directions of change but to a lesser extent (Web Table 8). Compared with the Intermediate-burden subgroup, the Broadly altered subgroup had downregulated ribosome biogenesis, mitochondrial translation, and oxidative phosphorylation and upregulated wound healing and coagulation (Web Table 9). At the gene level, only one gene differed significantly after FDR correction, between the Broadly altered and Intermediate-burden subgroups (Web Tables 4–6).

The Broadly altered subgroup also showed a distinct metabolomic profile (Figure 4c–d; Web Table 10). Of the 44 highest-ranked metabolomic features, 24 differed significantly between the Broadly altered and Low-burden subgroups (FDR *<* 0.05): 20 were lower in the Broadly altered subgroup, including histidine, lysine, arginine, serine, and several phosphatidylcholines, and 4 were higher, including creatinine and 3-methylhistamine. Compared with the Low-burden subgroup, the Intermediate-burden subgroup had only two differing features, both higher, a phosphatidylinositol and 2-aminoadipic acid/N-methyl-L-glutamic acid, and the latter was also higher than in the Broadly altered subgroup. These results indicate altered amino acid and phospholipid metabolism in both subgroups compared to the Low-burden subgroup, more extensively in the Broadly altered subgroup.

## 6. Discussion

We developed MVClust, a multivariate outcome-guided clustering framework for identifying clinically meaningful subgroups from high-dimensional multi-omics data and multiple correlated outcomes. The proposed approach addresses two challenges that commonly arise in biomedical subtyping studies: integrating multiple high-dimensional molecular modalities while accounting for their complex dependence, and incorporating multiple clinically informative outcomes into subgroup discovery. MVClust integrates these two components to incorporate both multi-omics and clinical outcome information into subgroup discovery. The theoretical results establish recovery of the canonical GFA representation under suitable conditions and derive convergence rates for the subgroup-membership and outcome-model parameter estimators while accounting for GFA factor-estimation error. Simulation studies further supported the practical advantages of this formulation. Compared with outcome-guided clustering restricted to a single outcome and a single omics source, as well as Bayesian consensus clustering, MVClust achieved substantially higher agreement with the true latent classes while identifying a sparse set of multi-omics latent factors relevant to subgroup separation. The EFIGA application illustrates these methodological advantages in a complex aging and Alzheimer’s disease setting.

Several limitations suggest directions for future work. First, the current MVClust formulation models the multivariate clinical outcomes cross-sectionally. Although longitudinal cognition was subsequently used to characterize the EFIGA subgroups, longitudinal outcomes do not directly contribute to subgroup estimation. Extending the framework to jointly model multivariate longitudinal trajectories would enable subgroup identification based simultaneously on molecular profiles and heterogeneous patterns of clinical progression. Second, the current outcome model is designed for continuous multivariate outcomes. Extensions to accommodate mixtures of continuous, binary, ordinal, and time-to-event outcomes would broaden the applicability of the framework to studies with more heterogeneous clinical phenotypes. Finally, the EFIGA analysis was restricted to participants with available transcriptomic, metabolomic, biomarker, and clinical covariate data, and some identified subgroups contained relatively few participants. Replication in independent cohorts will therefore be important for assessing the reproducibility of our findings from the EFIGA cohort.

In summary, MVClust provides a flexible and unified framework for outcome-guided molecular subgroup identification by integrating multiple high-dimensional omics layers with multivariate clinical outcomes. More broadly, the framework can be applied to other scientific settings in which population heterogeneity is characterized by high-dimensional features and dependent outcomes.

## Supporting information

Supplementary Web Tables

## Acknowledgments

This work was supported by the National Institutes of Health under grant nos. K01AG084849 (A.J.L.), P30AG06646 (A.J.L.), U19AG078109 (A.J.L.), R01AG097722 (Y.W.), R01NS073671 (Y.W.), and R01MH123487 (Y.W.), the Alzheimer’s Association and the National Alzheimer’s Coordinating Center New Investigator Award (NIAP24-1276422; A.J.L.), the Carol and Gene Ludwig Pilot Grant in Neurodegeneration (A.J.L.), and the Columbia University Research Stabilization Fund (A.J.L.).

## Supplementary materials

Supplementary material is available with the online version of this article.

## Data Availability

Clinical, transcriptomic, and metabolomic data from the Estudio Familiar de Influencia Genetica en Alzheimer (EFIGA) cohort are available upon reasonable request from the Columbia University Alzheimer’s Disease Research Center (https://www.neurology.columbia.edu/research/research-programs-and-partners/alzheimers-disease-research-center-adrc/investigators/investigator-resources).

