## Supplementary Information for "Integrative Multivariate Outcome-Guided Clustering for High-Dimensional Multi-Omics Data"


### S1. Proof of Theorem 1

#### Identification of the covariance components

**Lemma 1.** *Let*

$$\Sigma = BB^\top + \Phi, \qquad \Sigma^\star = B^\star(B^\star)^\top + \Phi^\star,$$

*where* $B, B^\star \in \mathbb{R}^{p \times r}$*, and*

$$\Phi = \begin{pmatrix} \phi_1 I_{p_1} & 0 & \cdots & 0 \\ 0 & \phi_2 I_{p_2} & \cdots & 0 \\ \vdots & \vdots & \ddots & \vdots \\ 0 & 0 & \cdots & \phi_V I_{p_V} \end{pmatrix}, \qquad \Phi^\star = \begin{pmatrix} \phi_1^\star I_{p_1} & 0 & \cdots & 0 \\ 0 & \phi_2^\star I_{p_2} & \cdots & 0 \\ \vdots & \vdots & \ddots & \vdots \\ 0 & 0 & \cdots & \phi_V^\star I_{p_V} \end{pmatrix},$$

*with* $p = \sum_{v=1}^{V} p_v$*. Let*

$$L := BB^\top, \qquad L^\star := B^\star(B^\star)^\top.$$

*Assume that, for each view* $v = 1, \ldots, V$*,*

$$p_v > \dim\{\mathrm{span}(B)\} + \dim\{\mathrm{span}(B^\star)\}.$$

*Then*

$$\max_{1 \le v \le V} |\phi_v - \phi_v^\star| \le \|\Sigma - \Sigma^\star\|,$$

*and*

$$\|L - L^\star\| \le 2\|\Sigma - \Sigma^\star\|.$$

*Proof.* This proof adapts an idea from Ohn et al. (2024). Fix $v \in \{1, \ldots, V\}$, and let

$$\mathcal{E}_v := \{x \in \mathbb{R}^p : x_j = 0 \text{ for all coordinates outside view } v\}.$$

Then $\dim(\mathcal{E}_v) = p_v$. Let

$$\mathcal{S} := \mathrm{span}(B) + \mathrm{span}(B^\star).$$

By assumption,

$$\dim(\mathcal{E}_v \cap \mathcal{S}^\perp) \ge p_v - \dim(\mathcal{S}) > 0.$$

Therefore, there exists a unit vector

$$w_v \in \mathcal{E}_v \cap \mathcal{S}^\perp, \qquad \|w_v\|_2 = 1.$$

Since $w_v \perp \mathrm{span}(B)$ and $w_v \perp \mathrm{span}(B^\star)$,

$$BB^\top w_v = 0, \qquad B^\star (B^\star)^\top w_v = 0.$$

Moreover, because $w_v$ is supported only on view $v$,

$$\Phi w_v = \phi_v w_v, \qquad \Phi^\star w_v = \phi_v^\star w_v.$$

Therefore,

$$(\Sigma - \Sigma^\star) w_v = (\phi_v - \phi_v^\star) w_v.$$

Taking Euclidean norms gives

$$\|\Sigma - \Sigma^\star\| \geq \|(\Sigma - \Sigma^\star) w_v\|_2 = |\phi_v - \phi_v^\star|.$$

Since this holds for every $v$,

$$\max_{1 \leq v \leq V} |\phi_v - \phi_v^\star| \leq \|\Sigma - \Sigma^\star\|.$$

Finally,

$$L - L^\star = (\Sigma - \Sigma^\star) - (\Phi - \Phi^\star),$$

so

$$\|L - L^\star\| \leq \|\Sigma - \Sigma^\star\| + \|\Phi - \Phi^\star\|.$$

Since $\Phi - \Phi^\star$ is block diagonal,

$$\|\Phi - \Phi^\star\| = \max_{1 \leq v \leq V} |\phi_v - \phi_v^\star|.$$

The preceding bound therefore yields

$$\|L - L^\star\| \leq 2\|\Sigma - \Sigma^\star\|.$$

□

#### Perturbation of the dominant SVD directions

**Lemma 2** (The dominant SVD block of an overfitted factor fit)**.** *Let $L_0 = V_0 D^2 V_0^\top$ have rank $q_0$ and let $L^{(t)} = \widehat{V} \widehat{D}^2 \widehat{V}^\top$ have rank $q \geq q_0$, with eigenvalues in nonincreasing order. Put $\widehat{V}_1 = \widehat{V}_{:,1:q_0}$ and $\widehat{D}_1 = \widehat{D}_{1:q_0,1:q_0}$. Under **(A1)–(A3)**,*

$$\max_{j \leq q_0} \|\widehat{v}_j - v_{0j}\|_2 = O_p\left(\frac{\widetilde{\varepsilon}_{L,n}}{g_n}\right), \qquad \|\widehat{D}_1 \widehat{V}_1^\top - D V_0^\top\|_F = O_p\left(\frac{\sqrt{q_0 s}\, \widetilde{\varepsilon}_{L,n}}{g_n}\right).$$

*The signs use rule **(S)** below. In addition, all the extra $q - q_0$ eigenvalues of $L^{(t)}$ are at most $\|L^{(t)} - L_0\| = O_p(s\, \widetilde{\varepsilon}_{L,n})$.*

*Proof.* The nonzero eigenvalues of $L_0$ lie between constant multiples of $s$. The gap between adjacent nonzero eigenvalues is at least a constant multiple of $s g_n$; the gap from the smallest nonzero eigenvalue to zero is at least a constant multiple of $s$. By Weyl's inequality and the individual-eigenvector Davis–Kahan bound, after possible sign changes, $\|\widehat{v}_j - v_{0j}\|_2 \lesssim \|L^{(t)} - L_0\| / (s g_n)$ uniformly in $j \leq q_0$. The anchor-margin assumption makes the largest absolute coordinate and its sign stable under this perturbation, so rule **(S)** selects these signs. Weyl's inequality also gives $|\widehat{\sigma}_j - \sigma_j| \lesssim \sqrt{s}\, \widetilde{\varepsilon}_{L,n}$. Summing the resulting rowwise bounds for $\widehat{\sigma}_j \widehat{v}_j^\top - \sigma_j v_{0j}^\top$ over $j \leq q_0$ proves the Frobenius bound. Finally, $\lambda_{q_0+1}(L_0) = 0$, so Weyl's inequality bounds every extra eigenvalue by $\|L^{(t)} - L_0\|$. □

### SVD conventions and factor-model assumptions

**SVD canonicalization conventions.** For a loading matrix $\Lambda$ with reduced singular value decomposition $\Lambda = VDR^\top$, each left/right singular-vector pair $(v_j, r_j)$ has a simultaneous sign ambiguity. We fix the pairs by:

**(O)** *Ordering.* The singular-vector pairs are ordered by strictly decreasing singular value, $\sigma_1 > \sigma_2 > \cdots > \sigma_{q_0}$. Under Assumption **(A2)** the singular values are distinct, so this order is unambiguous and fixes the column permutation.

**(S)** *Sign.* In each column $v_j$ of the *left* singular-vector matrix $V$, find the entry of largest absolute value and make it positive by changing the signs of both $v_j$ and $r_j$ if needed. Ties, if any, are broken by the smallest row index. This rule uses observed omics coordinates and is unchanged by a rotation of the latent factors.

Under the anchor separation in **(A2)**, rule **(S)** is stable under the stated perturbations. Thus the true canonical scores $\eta_i = R^\top \nu_i$ and the rotated fitted scores $\widehat{R}^\top \widehat{\nu}_i$ have a common sign orientation.

Assume:

**(A1)** (**Noise bounded**) The residual covariance is $\Phi_0 = \mathrm{blockdiag}(\phi_{01} I_{p_1}, \ldots, \phi_{0M} I_{p_M})$, with one noise variance per view, and there exist constants $0 < \underline{\phi} < \bar{\phi} < \infty$ such that

$$\underline{\phi} \leq \phi_{0m} \leq \bar{\phi}, \qquad m = 1, \ldots, M.$$

**(A2)** (**Factor strength and singular-value gap**) Let $M_0 := \Lambda_0^\top \Phi_0^{-1} \Lambda_0$. There exist a sequence $s = s_{n,p} \to \infty$ and constants $0 < c_{\min} \leq c_{\max} < \infty$ such that

$$c_{\min} s \leq \lambda_{\min}(M_0) \leq \lambda_{\max}(M_0) \leq c_{\max} s.$$

Moreover, the singular values $\sigma_1 > \sigma_2 > \cdots > \sigma_{q_0}$ of $\Lambda_0$ are distinct, with minimal consecutive gap bounded below by

$$\min_{1 \leq j \leq q_0 - 1} (\sigma_j - \sigma_{j+1}) \ \geq \ g_n \sqrt{s}$$

for a deterministic $g_n > 0$; the minimum over an empty set is ignored. Writing $\Lambda_0 = V_0 D R^\top$, let $a_j$ be the unique row index maximizing $|(V_0)_{aj}|$ in column $j$ and define the anchor margin

$$m_n := \min_{1 \leq j \leq q_0} \left\{ |(V_0)_{a_j j}| - \max_{a \neq a_j} |(V_0)_{aj}| \right\} > 0.$$

Assume $\widetilde{\varepsilon}_{L,n} / g_n = o(m_n)$ and $q_0 = o(n)$. Under the two-sided strength bounds, a growing $q_0$ requires $g_n$ to decrease; no fixed positive lower bound on $g_n$ is imposed.

**(A3)** (**Posterior contraction of low-rank and noise components**) Writing $\Sigma = L + \Phi$ with $L = \Lambda\Lambda^\top$ and $\Phi = \mathrm{blockdiag}(\phi_1 I_{p_1}, \ldots, \phi_M I_{p_M})$, there exist sequences $\widetilde{\varepsilon}_{L,n}, \varepsilon_{\Phi,n} \to 0$ such that, for every $\delta > 0$,

$$\mathbb{P}_{\Sigma_0} [ \Pi( \|L - L_0\| \leq s\, \widetilde{\varepsilon}_{L,n}, \ \|\Phi - \Phi_0\| \leq \varepsilon_{\Phi,n} \mid X_{1:n} ) \geq 1 - \delta ] \to 1.$$

The rate for $L$ is relative to the scale $s$ of the nonzero eigenvalues of $L_0$. An absolute rate tending to zero would confine the theory to weak factors, $s = o(\sqrt{n})$, because the leading eigenvalue of $L_0$, which is of order $s$, cannot be estimated by regular estimators with error of smaller order than $s/\sqrt{n}$.

**Remark 1** (Route to **(A3)**)**.** *Assumption **(A3)** concerns the posterior of the two covariance components; Lemma 1 is the route to it from the posterior of the full covariance $\Sigma = L + \Phi$. Apply the lemma to a posterior draw with $B = \Lambda$ (rank at most $q$) and $B^\star = \Lambda_0$ (rank $q_0$), with $V = M$ views. Its condition becomes the view-size condition*

$$p_m > q + q_0, \qquad m = 1, \ldots, M.$$

*Under this condition, suppose that for every $\delta > 0$*

$$\mathbb{P}_{\Sigma_0}\big[\Pi\big(\|\Sigma - \Sigma_0\| \le \tfrac{1}{2} s\,\widetilde{\varepsilon}_{L,n},\ \|(\Sigma - \Sigma_0)P_{\mathcal{S}^\perp}\| \le \varepsilon_{\Phi,n} \,\big|\, X_{1:n}\big) \ge 1 - \delta\big] \to 1, \qquad \mathcal{S} = \mathrm{span}(\Lambda) + \mathrm{span}(\Lambda_0).$$

*Then, on the same event, the lemma gives $\|L - L_0\| \le 2\|\Sigma - \Sigma_0\| \le s\,\widetilde{\varepsilon}_{L,n}$ and $\|\Phi - \Phi_0\| \le \varepsilon_{\Phi,n}$, which is **(A3)**. The first rate is relative to $s$ because the leading eigenvalues of $\Sigma_0$ are of order $s$. The second involves only directions orthogonal to both factor spaces, where $\Sigma_0 = \Phi_0$, so it does not grow with $s$. Since $q_0 \le q$, the view-size condition holds whenever $p_m > 2q$, as in the EFIGA analysis ($2q = 400 < 2{,}747$) and in Simulation Scenario 1 ($2q \approx 200 < 800$).*

#### Recovery of the leading factor scores

**Theorem 1** (Recovery of the true directions under an overfitted factor fit)**.** *Suppose **(A1)–(A3)** hold, $X_i = \Lambda_0 \nu_i + \varepsilon_i$, with independent $\nu_i \sim N(0, I_{q_0})$ and $\varepsilon_i \sim N(0, \Phi_0)$, and $\Lambda_0 = V_0 D R^\top$ is ordered and signed by **(O)–(S)**. Let a stationary first-stage draw have a loading matrix $\Lambda^{(t)} \in \mathbb{R}^{p \times q}$ of rank $q \ge q_0$ ($q \le p$), $L^{(t)} = \Lambda^{(t)} \Lambda^{(t)\top}$, and residual covariance $\Phi^{(t)}$. Write its ordered, signed SVD as $\Lambda^{(t)} = \widehat{V} \widehat{D} \widehat{R}^\top$, and let $\widehat{\nu}_i = \mathbb{E}_{\Lambda^{(t)}, \Phi^{(t)}}(\nu_i^{(t)} \mid X_i)$ denote its $q$-dimensional posterior-mean score, where $\nu_i^{(t)}$ is the latent factor vector in the fitted rank-$q$ model. Define $\eta_i = R^\top \nu_i$ and $\widehat{z}_i = \widehat{R}^\top \widehat{\nu}_i$, retaining the first $q_0$ coordinates $\widehat{z}_{i,1:q_0}$. Put*

$$a_n := \frac{\widetilde{\varepsilon}_{L,n}}{g_n} + \widetilde{\varepsilon}_{L,n} + \frac{\varepsilon_{\Phi,n} + 1}{s},$$

$$\omega_n := \sqrt{q_0}\, a_n (1 + \sqrt{q_0/n}) + \sqrt{\frac{q_0}{s}} \big(1 + \sqrt{p/n}\big) + \sqrt{\frac{q_0}{n}}.$$

*Define the standardized estimated canonical scores by*

$$\widehat{\eta}_{ij} := \frac{\widehat{z}_{ij}}{\widehat{h}_j}, \qquad \widehat{h}_j^2 := \frac{1}{n} \sum_{i=1}^n \widehat{z}_{ij}^2, \qquad j = 1, \ldots, q.$$

*If $\omega_n = o(1)$ and $\log q_0 = o(n)$, then the leading block satisfies*

$$\left\{ \frac{1}{n} \sum_{i=1}^n \|\widehat{\eta}_{i,1:q_0} - \eta_i\|_2^2 \right\}^{1/2} = O_p(\omega_n) = o_p(1). \tag{1}$$

*No accuracy requirement is imposed on the $q - q_0$ remaining scores.*

*Proof.* Write $\Sigma_0 = L_0 + \Phi_0$ and $\widehat{\Sigma} = L^{(t)} + \Phi^{(t)}$. Gaussian conditioning and the SVD give

$$\widehat{z}_{i,1:q_0} = \widehat{A} X_i, \quad \widehat{A} := \widehat{D}_1 \widehat{V}_1^\top \widehat{\Sigma}^{-1}, \qquad A_0 := D V_0^\top \Sigma_0^{-1}.$$

Thus the right singular vectors of the overfitted loading matrix disappear from the canonical score map. By **(A1)–(A3)**, $\|\widehat{\Sigma} - \Sigma_0\| = O_p(s\,\widetilde{\varepsilon}_{L,n} + \varepsilon_{\Phi,n})$, $\|\widehat{\Sigma}^{-1}\| = O_p(1)$, and $\|\Sigma_0^{-1}\Lambda_0\| = O(s^{-1/2})$ (the last follows from the Woodbury identity and the factor-strength bounds). Because $\widehat{V}_1^\top L^{(t)} = \widehat{D}_1^2 \widehat{V}_1^\top$,

$$\widehat{A} = \widehat{D}_1^{-1}\widehat{V}_1^\top\bigl(I - \Phi^{(t)}\widehat{\Sigma}^{-1}\bigr), \qquad \|\widehat{A}\|_F = O_p(\sqrt{q_0/s}).$$

Here the diagonal entries of $\widehat{D}_1$ are of order $\sqrt{s}$ with probability tending to one, by Weyl's inequality, and $\|I - \Phi^{(t)}\widehat{\Sigma}^{-1}\| \leq 1 + \|\Phi^{(t)}\|\|\widehat{\Sigma}^{-1}\| = O_p(1)$. The dominant-block lemma gives $\|\widehat{D}_1\widehat{V}_1^\top - DV_0^\top\|_F = O_p(\sqrt{q_0 s}\,\widetilde{\varepsilon}_{L,n}/g_n)$. Using the identity

$$\widehat{A} - A_0 = (\widehat{D}_1\widehat{V}_1^\top - DV_0^\top)\Sigma_0^{-1} - \widehat{A}(\widehat{\Sigma} - \Sigma_0)\Sigma_0^{-1},$$

and $\|\Sigma_0^{-1}\Lambda_0\| = O(s^{-1/2})$, we consequently obtain

$$\|(\widehat{A} - A_0)\Lambda_0\|_F = O_p\left\{\sqrt{q_0}\left(\frac{\widetilde{\varepsilon}_{L,n}}{g_n} + \widetilde{\varepsilon}_{L,n} + \frac{\varepsilon_{\Phi,n}}{s}\right)\right\}. \tag{2}$$

Also, $A_0\Lambda_0 = R^\top\{I - (I + \Lambda_0^\top\Phi_0^{-1}\Lambda_0)^{-1}\}$, so $\|A_0\Lambda_0 - R^\top\|_F = O(\sqrt{q_0}/s)$. Let $H^\top = [\nu_1, \ldots, \nu_n]$ and $E = [\varepsilon_1, \ldots, \varepsilon_n]$. Since $\|H\|/\sqrt{n} = O_p(1 + \sqrt{q_0/n})$ and $\|E\|/\sqrt{n} = O_p(1 + \sqrt{p/n})$, the signal term obeys

$$\frac{1}{\sqrt{n}}\|(\widehat{A}\Lambda_0 - R^\top)H^\top\|_F = O_p\{\sqrt{q_0}\,a_n(1 + \sqrt{q_0/n})\}.$$

For the noise term, $\|\widehat{A}E\|_F \leq \|\widehat{A}\|_F\|E\|$, so

$$\frac{1}{\sqrt{n}}\|\widehat{A}E\|_F = O_p\left\{\sqrt{\frac{q_0}{s}}\bigl(1 + \sqrt{p/n}\bigr)\right\}.$$

These bounds are valid although $\widehat{A}$ was fitted using $X_{1:n}$, because only operator-norm bounds are used for the data-dependent matrix $\widehat{A}$. They establish the asserted rate without the last $\sqrt{q_0/n}$ term for unstandardized scores.

For standardization, put $h_j^2 = n^{-1}\sum_i \eta_{ij}^2$ and $\widehat{h}_j^2 = n^{-1}\sum_i \widehat{z}_{ij}^2$, $j \leq q_0$. Gaussian concentration, $\log q_0 = o(n)$, and $q_0 = o(n)$ give $\max_j |h_j - 1| = o_p(1)$ and $\sum_{j \leq q_0}(h_j - 1)^2 = O_p(q_0/n)$. The reverse triangle inequality gives $\sum_j(\widehat{h}_j - h_j)^2 \leq n^{-1}\sum_i \|\widehat{z}_{i,1:q_0} - \eta_i\|_2^2 = O_p(\omega_n^2)$. Hence $\min_{j \leq q_0}\widehat{h}_j \geq 1/2$ with probability tending to one. Writing $\widehat{\eta}_{ij} = \widehat{z}_{ij}/\widehat{h}_j$ and using the triangle inequality in Frobenius norm adds at most $O_p(\sqrt{q_0/n})$ to the unstandardized error, proving (1). $\square$

### S2. Proof of Theorem 2

#### Model setup and assumptions

For $u \in \mathbb{R}^q$ and $\gamma = [\gamma_2, \ldots, \gamma_K]$ with $\gamma_1 = 0$,

$$\pi_{ik}(u; \gamma) = \frac{\exp(u^\top\gamma_k)}{\sum_r \exp(u^\top\gamma_r)}, \quad f_{ik}(\psi_k) = f_k(y_i; x_i, \psi_k), \quad \theta = (\gamma, \Psi),$$

where $f_k(y; x_i, \psi_k)$ is the conditional density of the clinical outcome for subtype $k$ given outcome covariates $x_i$. In the Gaussian outcome model it has subtype-specific mean $\mu_k(x_i; \psi_k)$ and covariance

$\Sigma_k(x_i; \psi_k)$. The probabilities $\pi_{ik}$ govern subtype membership; the densities $f_k$ govern outcomes within a subtype. $p_i = \sum_k \pi_{ik} f_{ik}$, $\tau_{ik} = \pi_{ik} f_{ik}/p_i$, $\zeta_{ik} := \pi_{ik} - \tau_{ik}$, $\mathcal{L}_n(\theta; u) = -\frac{1}{n}\sum_i \log p_i(\theta; u_i)$, $R(\theta) = \mathbb{E}\mathcal{L}_i$, $\Omega(\theta) = \|\gamma\|_1$ (a seminorm on the full parameter), and $\tau(\cdot)$ the local curvature seminorm defined below. The membership intercepts $\gamma_{k0}$ of the main text are suppressed in this section to lighten notation. They can be included as the coefficients of an additional constant column of $u_i$, which has unit second and fourth empirical moments; being unpenalized, they belong to the unpenalized block together with $\Psi$. Their score is $\partial m_i/\partial\gamma_{k0} = \zeta_{ik} \in [-1, 1]$, so the arguments below apply to them with only notational changes, with their range covered by the compactness in **(B2)**. The true SVD scores are $\eta_i \in \mathbb{R}^{q_0}$ and their estimates $\widehat{\eta}_i \in \mathbb{R}^q$ are the standardized conditional-expectation scores of Theorem 1, computed from the selected stationary draw, with active/noise split $\widehat{\eta}_i = (\widehat{\eta}_{i,\mathcal{S}_0}, \widehat{\eta}_{i,\mathcal{S}_0^c})$, $|\mathcal{S}_0| = q_0$. Theorem 1 applies to an overfitted rank-$q$ GFA fit and bounds only this leading block. Define

$$e_i := \widehat{\eta}_{i,\mathcal{S}_0} - \eta_i, \qquad r_n := \left\{\tfrac{1}{n}\sum_i \|e_i\|_2^2\right\}^{1/2}, \qquad d_n := \left\{\tfrac{1}{n}\sum_i \max_{1\le k\le K} |\gamma_{0,k,\mathcal{S}_0}^\top e_i|^2\right\}^{1/2},$$

and

$$m_i(\theta; u_i) := -\log\left\{\sum_{k=1}^{K} \pi_{ik}(u_i; \gamma) f_k(y_i; x_i, \psi_k)\right\}.$$

We use the predictor error $d_n \le G r_n$, where $\max_k \|\gamma_{0,k}\|_2 \le G$ and $\gamma_{0,1} = 0$. Thus $d_n$ is the root-mean-square error in the true membership linear predictors caused by estimating the $q_0$ genuine score directions. Under **(B6)**, the extra $q - q_0$ directions do not enter this definition because their true membership coefficients are zero. By Theorem 1, $r_n = O_p(\omega_n)$; a deterministic high-probability upper bound for $d_n$ is specified in **(B8)**. The fitted scores are column standardized as in Theorem 1 before the membership model is fitted, so that

$$\frac{1}{n}\sum_{i=1}^{n} \widehat{\eta}_{ij}^2 = 1 \qquad \text{exactly, for every } j = 1, \ldots, q. \tag{3}$$

If the columns are also centred, as in Section 2.2 of the main text, (3) still holds exactly when the variance uses divisor $n$, and the rate in Theorem 1 is unchanged, because centring changes the leading-block error by $O_p(\omega_n)$. Assume the conditional outcome model is correctly specified: given $(X_{1:n}, \nu_{1:n}, x_{1:n})$, the $Y_i$ are independent with densities $p_i^0(y) = \sum_k \pi_{ik}(\eta_i; \gamma_0) f_k(y; x_i, \psi_{0k})$. Let $W_n$ collect the randomization used to select the GFA draw, independent of the outcomes given the omics and the true factors. Set $\mathcal{F}_n := \sigma(X_{1:n}, \nu_{1:n}, x_{1:n}, W_n)$; the true and fitted scores are measurable with respect to $\mathcal{F}_n$. Define

$$\widehat{R}(\theta) := \mathbb{E}\big[\mathcal{L}_n(\theta; \widehat{\eta}) \mid \mathcal{F}_n\big] = \frac{1}{n}\sum_{i=1}^{n} \mathbb{E}\big[m_i(\theta; \widehat{\eta}_i) \mid \mathcal{F}_n\big]. \tag{4}$$

The population risk $R$ uses the true scores and has $\nabla R(\theta_0) = 0$. The fitted-score risk $\widehat{R}$ is random and is not minimized at $\theta_0$. The oracle argument is therefore centred at the working risk $\widetilde{R}$ of (11), which satisfies $\nabla\widetilde{R}(\theta_0) = 0$; Lemma 6 bounds the gradient gap $\nabla(\widehat{R} - \widetilde{R})$ uniformly over the parameter set. The true coefficient $\gamma_0$ has support $S^\star$, a set of $s_\gamma = |S^\star|$ nonzero entries $(j, k)$, all with $j \in \mathcal{S}_0$. The estimator is

$$\widehat{\theta} = (\widehat{\gamma}, \widehat{\Psi}) \in \operatorname{argmin}_{\theta\in\Theta^{\mathrm{id}}}\big\{\mathcal{L}_n(\theta; \widehat{\eta}) + \lambda_n \Omega(\theta)\big\}. \tag{5}$$

**Assumptions.** Throughout, $K$ and $d_\Psi := \dim(\Psi)$ are fixed, the observations are i.i.d., and $\eta_i \sim N(0, I_{q_0})$ on the active block.

**(B1)** *(Label identification.)* The mixture criterion is invariant under simultaneous permutation of the $K$ component labels. The parameter space is restricted to a compact convex label-identified subset $\Theta^{\mathrm{id}}$ containing one representative of each permutation-equivalence class in a neighbourhood of the truth; the true component parameters are distinct, so this representative is unique. All uniqueness statements below refer to $\Theta^{\mathrm{id}}$.

**(B2)** *(Compactness and bounded coefficients.)* There are constants $G, G_1 < \infty$, independent of $n$, with

$$\Theta^{\mathrm{id}} \subseteq \bigl\{(\gamma, \Psi) : \max_{2 \le k \le K} \|\gamma_k\|_2 \le G,\ \|\gamma\|_1 \le G_1\bigr\} \times \Theta_\Psi,$$

where $\Theta_\Psi$ is compact and its variance parameters are bounded away from $0$ and $\infty$: $0 < \underline{\sigma}^2 \le \lambda_{\min}(\Sigma_k) \le \lambda_{\max}(\Sigma_k) \le \bar{\sigma}^2 < \infty$ for $k = 1, \ldots, K$. The bound $G$ is chosen large enough that the truth is interior, $\max_k \|\gamma_{0,k}\|_2 < G$, so the constraint is inactive at $\theta_0$ and the Taylor expansions below are valid. ($G$ is a technical device ensuring compactness; both bounds are assumed for the parameter set used in the theorem.)

**(B3)** *(Outcome derivative envelopes.)* With $s_{ik}(\psi_k) := \nabla_{\psi_k} \log f_{ik}(\psi_k)$ and $H_{ik}(\psi_k) := \nabla^2_{\psi_k \psi_k} \log f_{ik}(\psi_k)$, there exist random envelopes $S_i, H_i, T_i$ (the last for third derivatives) and an envelope $R_i$ for the criterion level, such that on $\Theta^{\mathrm{id}}$

$$\max_k \sup_{\psi_k} \|s_{ik}(\psi_k)\|_2 \le S_i, \qquad \max_k \sup_{\psi_k} \|H_{ik}(\psi_k)\|_{\mathrm{op}} \le H_i, \qquad \sup_{\theta \in \Theta^{\mathrm{id}}} \max_k |\log f_{ik}(\psi_k)| \le R_i,$$

with sub-Weibull tails: for constants $\alpha > 0$ and $C_{\mathrm{env}} < \infty$,

$$\Pr(S_i > t) \vee \Pr(H_i > t) \vee \Pr(T_i > t) \vee \Pr(R_i > t) \le C_{\mathrm{env}} \exp\bigl(-t^\alpha / C_{\mathrm{env}}\bigr), \qquad t > 0. \tag{6}$$

In particular $\mathbb{E}(S_i^8 + H_i^4 + T_i^4) < \infty$; the additional strength of (6) is used only in the truncation steps, where it permits polylogarithmic rather than polynomial truncation thresholds. In addition, for some $M_S < \infty$, assume the cross-component moment bound

$$\sup_{i,r,k} \sup_{\psi_k \in \Theta_\Psi} \int \|s_{ik}(y; x_i, \psi_k)\|_2 f_r(y; x_i, \psi_{0r})\, dy \le M_S.$$

It holds for the stated Gaussian outcome family when the outcome covariates are bounded and the component parameters lie in the compact set above.

**(B4)** *(Identifiable subtype-specific outcome densities and fitted-score design.)* Write $u_i := \widehat{\eta}_i \in \mathbb{R}^q$, let $\pi_i^w := \pi_i(u_i; \gamma_0)$, and define the correctly specified working density $p_i^w(y) := \sum_k \pi_{ik}^w f_k(y; x_i, \psi_{0k})$. For fixed $\epsilon > 0$, put $I_n := \{i : \min_k \pi_{ik}^w \ge \epsilon\}$. For each $\theta$, define the vector of *intrinsic* mixture parameters

$$\begin{aligned}
\mathsf{t}_i(\theta) &:= \bigl((u_i^\top \gamma_k)_{k=2}^K,\ (\mu_k(x_i; \psi_k), \operatorname{vech} \Sigma_k(x_i; \psi_k))_{k=1}^K\bigr), \\
J_i &:= D_\theta \mathsf{t}_i(\theta_0).
\end{aligned}$$

The intrinsic dimension is fixed because $K$ and the outcome dimension are fixed. The following conditions hold with probability tending to one, with constants independent of $n$ and $q$:

(a) *Observable mixture identification.* $|I_n|/n \ge c_I > 0$; on $I_n$ the true subtype-specific Gaussian outcome distributions are uniformly distinct, with separated, globally anchored component labels. All candidate subtype-specific outcome means and covariance matrices belong to fixed compact sets, covariance eigenvalues are bounded above and away from zero, and mixtures with positive weights are globally identifiable up to the anchored labels. No candidate mixture with a zero weight can equal the true mixture, which has $K$ distinct components with weights at least $\epsilon$. At $\mathsf{t}_i(\theta_0)$ the intrinsic observed-data Fisher information has minimum eigenvalue at least $\iota > 0$ uniformly over $i \in I_n$. The outcome covariates $x_i$ are uniformly bounded, and the maps $\psi_k \mapsto (\mu_k, \Sigma_k)$ have bounded first and second derivatives on the parameter set.

(b) *Full augmented fitted design.* For fixed $0 < a \leq A < \infty$,

$$\lambda_{\min}\left(\frac{1}{n}\sum_{i \in I_n} J_i^\top J_i\right) \geq a, \qquad \lambda_{\max}\left(\frac{1}{n}\sum_{i=1}^{n} J_i^\top J_i\right) \leq A. \tag{7}$$

This assumption is on the observed outcome covariates jointly with all $q$ fitted-score columns.

(c) *Local Hessian stability.* For a fixed convex neighbourhood $\mathcal{N}$ of $\theta_0$ relative to the feasible set $\Theta^{\mathrm{id}}$ (so every $\theta \in \mathcal{N}$ satisfies **(B2)**), and a fixed $M < \infty$, with $\widetilde{R}$ the working risk (11),

$$\sup_{\theta \in \mathcal{N}} \|\nabla^2 \widetilde{R}(\theta) - \nabla^2 \widetilde{R}(\theta_0)\|_{\mathrm{op}} \leq \frac{\iota a}{4}, \qquad \|\nabla^2 \widetilde{R}(\theta_0)\|_{\mathrm{op}} \leq M. \tag{8}$$

**(B5)** *(Global separation of the fitted design.)* For the same $\mathcal{N}$ as in **(B4)**, there is a fixed $a_D > 0$ such that

$$\inf_{\theta \in \Theta^{\mathrm{id}} \setminus \mathcal{N}} \frac{1}{n} \sum_{i \in I_n} \min\{\|\mathsf{t}_i(\theta) - \mathsf{t}_i(\theta_0)\|_2^2, 1\} \geq a_D. \tag{9}$$

**(B6)** *(Sparsity in the canonicalized frame.)* The support $S^\star := \mathrm{supp}(\gamma_0)$, the set of nonzero entries $(j, k)$ of $\gamma_0$, satisfies $j \in \mathcal{S}_0$ for every $(j, k) \in S^\star$, and $s_\gamma := |S^\star|$; that is, every clustering-relevant canonical direction is a genuine factor direction, and $\gamma_{0,k} = 0$ on $\mathcal{S}_0^c$ for each $k$.

**(B7)** *(Growth and score moments.)* $q_0 = o(n)$, $q_0 \leq q \leq p$, $q \asymp n$, $(s_\gamma + 1) \log q = o(n)$, all $q$ raw fitted score columns have positive empirical second moments, and the standardized scores have $\mu_{4,n} := \max_{j \leq q} n^{-1} \sum_i \widehat{\eta}_{ij}^4 = O_p(1)$. The conditional outcome-envelope bound (26) also holds. The moment requirement concerns all $q$ scores and is not implied by Theorem 1 for the weak directions.

**(B8)** *(Predictor-error envelope and $\ell_1$ tuning.)* Assume $(s_\gamma + 1)\omega_n^2 \to 0$. Choose a deterministic $M_n \to \infty$ slowly enough that $(s_\gamma + 1) M_n^2 \omega_n^2 \to 0$, and set $\bar{d}_n := G M_n \omega_n$. The realized root-mean-square error $d_n$ in the true membership linear predictors satisfies $d_n \leq G r_n$; Theorem 1 gives $r_n / \omega_n = O_p(1)$. Consequently $\bar{d}_n$ is a *deterministic high-probability bound*, with $\Pr(d_n \leq \bar{d}_n) \to 1$ and $\bar{d}_n \to 0$. The slowly diverging $M_n$ is necessary for a probability tending to one: a fixed multiplier does not in general suffice for an $O_p$ bound.

Fix $\delta \in (0, 1)$ for the cone $\mathcal{C}_{\bar{L}}$ below. Using the *observed standardized fitted-score fourth moment* $\mu_{4,n}$ defined in **(B7)**, set

$$t_n := \sqrt{\frac{(1 + \mu_{4,n}) \log(2qK)}{n}} + \bar{d}_n, \qquad \lambda_n := C_\lambda t_n. \tag{10}$$

The objective (5) penalizes the membership coefficients by $\lambda_n \|\gamma\|_1$. The fourth moment enters its *tuning level* $\lambda_n$ through (10); there is no fourth-moment penalty on $\gamma$ or $\Psi$. The constant $C_\lambda$ is fixed and large enough to dominate the uniform empirical membership-score bound and the term $4\bar{d}_n$ on $\{d_n \leq \bar{d}_n\}$ (see the verification of (31)). Since $\mu_{4,n}$ is computed from the fitted scores before using the outcomes, $\lambda_n$ is $\mathcal{F}_n$-measurable. Conditions **(B7)–(B8)** yield $(s_\gamma + 1) t_n^2 = o_p(1)$.

**Remark 2** (Why the fitted-score fourth moment appears in $\lambda_n$)**.** *The fitted score columns have empirical second moment one by* (3)*. This controls the score fluctuation at a* fixed *parameter, but the oracle proof needs one bound that holds over the full parameter set and all $q(K-1)$ penalized coordinates. In the proof of Lemma 8, controlling that supremum produces weighted sums containing products of two fitted score columns, $u_{ij}u_{ij'}$, where $u_i = \widehat{\eta}_i$. Cauchy–Schwarz bounds their squared size by*

$$\sum_{i=1}^{n} u_{ij}^2 u_{ij'}^2 \leq \left(\sum_i u_{ij}^4\right)^{1/2} \left(\sum_i u_{ij'}^4\right)^{1/2} \leq n\mu_{4,n}.$$

*The corresponding uniform membership-score fluctuation is therefore of order $\sqrt{(1+\mu_{4,n})\log(2qK)/n}$; see* (27) *and its verification of* (31)*. The additional $\bar{d}_n$ in* (10) *covers the first-stage predictor bias. Thus $\mu_{4,n}$ adjusts the tuning level to the realized fitted design. Under **(B7)**, $\mu_{4,n} = O_p(1)$, and the stochastic part of $\lambda_n$ retains the usual $\sqrt{\log q/n}$ order.*

**Remark 3** (Role and strength of the assumptions)**.** *The fixed $\ell_1$ radius in **(B2)** controls the uniform likelihood fluctuation when $q$ grows; the Gaussian compactness and outcome derivative tails in **(B2)–(B3)** support the information and empirical-process calculations.*

*Conditions **(B4)(b)–(c)** and **(B5)** are imposed on the fitted scores $\widehat{\eta}_i$. Formulating an oracle inequality conditional on a realized design is common in high-dimensional penalized estimation (Bickel et al., 2009; van de Geer and Bühlmann, 2009; Negahban et al., 2012). Work with surrogate covariates or estimated factors provides closer examples of two-stage analyses (Loh and Wainwright, 2012; Bai and Ng, 2006; Fan et al., 2020). Those papers use assumptions and verification specific to their first-stage models; they do not establish the present conditions for Bayesian GFA. Theorem 1, together with $q_0 = o(n)$, implies that the empirical Gram matrix of the leading $q_0$ fitted-score columns converges to $I_{q_0}$ in operator norm. This controls the leading block over all subjects. It does not establish the lower bound on the informative subset $I_n$, the joint fitted-score and outcome-parameter design in **(B4)(b)**, the Hessian stability in **(B4)(c)**, or the global separation in **(B5)**. The eigenvalues of $n^{-1}\sum_i u_i u_i^\top$ can be reported as diagnostics for the full fitted-score design, but they cannot verify these conditions: $I_n$ and $J_i$ depend on the unknown true parameters. Thus **(B4)(b)–(c)** and **(B5)** remain explicit assumptions for the rank-$q$ GFA fit.*

*The fourth-moment requirement in **(B7)** concerns* all *standardized fitted-score columns, including the weak directions. The envelope in **(B8)** lets the tuning level $\lambda_n$ dominate the bias from estimated true directions, and **(B6)** sets the true coefficients on the extra directions to zero.*

#### Working-risk curvature and global separation

*Working fitted-score risk.* The fitted-score risk $\widehat{R}$ in (4) evaluates the negative log likelihood at all $q$ fitted directions with outcomes distributed according to $p_i^0$, conditional on $\mathcal{F}_n$. For comparison define

$$\widetilde{R}(\theta) := \frac{1}{n}\sum_i \int p_i^w(y)[-\log p_i(y;\theta,u_i)]\,dy. \tag{11}$$

Unlike the true-score population risk $R$, both risks here use all $q$ fitted score directions. The distinction between $\widehat{R}$ and $\widetilde{R}$ is only the true versus working distribution of $Y_i$. Set $a_i := \max_k |\gamma_{0,k,\mathcal{S}_0}^\top e_i|$, so that $d_n^2 = n^{-1}\sum_i a_i^2$, and put $w_i := \|\pi_i(\eta_i;\gamma_0) - \pi_i^w\|_1$. The softmax Jacobian gives

$$w_i \leq \min\{2a_i, 2\}, \qquad \frac{1}{n}\sum_i w_i^2 \leq 4d_n^2, \qquad \frac{1}{n}\sum_i w_i \leq 2d_n. \tag{12}$$

No score-error bound is imposed on the $q - q_0$ extra directions: their coefficients in $\gamma_0$ are zero by **(B6)**.

**Working-risk conditions used in the oracle argument.** Fix the constant $\delta \in (0,1)$ from **(B8)** and define $\bar{L} := (3 + 2\delta)/(1 - \delta)$ and $S^\star := \operatorname{supp}(\gamma_0)$. For $b = (b_\gamma, b_\Psi)$, put

$$\mathcal{C}_{\bar{L}} := \{b :\ \Omega(b_{\gamma, S^{\star c}}) \leq \bar{L}\Omega(b_{\gamma, S^\star})\}.$$

For constants $\kappa \in (0,1)$ and $c_0 > 0$ supplied by Lemma 3, set $\tau(b)^2 := \kappa b^\top \nabla^2 \widetilde{R}(\theta_0) b$ and $G(v) := v^2/2$. The following three properties concern the working risk $\widetilde{R}$, computed with *all* $q$ fitted directions:

*Two-point margin.* On the convex neighbourhood $\mathcal{N}$, for every $\theta_1, \theta_2 \in \mathcal{N}$,

$$\widetilde{R}(\theta_1) - \widetilde{R}(\theta_2) - \dot{\widetilde{R}}(\theta_2)^\top (\theta_1 - \theta_2) \geq G\bigl(\tau(\theta_1 - \theta_2)\bigr). \tag{13}$$

This margin is needed for arbitrary pairs: the oracle proof applies it before determining whether the estimator's error lies in a sparse cone.

*Restricted eigenvalue.* On $\mathcal{C}_{\bar{L}}$,

$$\tau(b)^2 \geq c_0 \bigl(\|b_\gamma\|_2^2 + \|b_\Psi\|_2^2\bigr) \qquad (b \in \mathcal{C}_{\bar{L}}). \tag{14}$$

This converts the local information bound into a Euclidean error rate once the sparse cone has been established.

*$\Psi$-identifiability.* For every $b = (b_\gamma, b_\Psi)$,

$$\tau(b)^2 \geq c_0 \|b_\Psi\|_2^2. \tag{15}$$

The outcome block is unpenalized, so it must remain identified even when $b_\gamma$ is outside the cone. When $\nabla^2 \widetilde{R}(\theta_0)$ is positive semidefinite, this condition is equivalent to the profiled $\Psi$ information having minimum eigenvalue at least $c_0/\kappa$. The proof below gives full curvature under **(B4)(b)**. If $q > |I_n|$, this design condition fails; for $q > n$ full curvature cannot hold in all gating directions and a separate restricted argument would be needed.

Lemma 3 derives these three properties for the working risk $\widetilde{R}$. Lemma 4 derives the separation of the fitted-score risk $\widehat{R}$, which is used, together with uniform control of $\mathcal{L}_n - \widehat{R}$, to show that the global minimizer lies in $\mathcal{N}$ with probability tending to one. No curvature condition on $\widehat{R}$ is used.

**Lemma 3** (Full two-point margin and identification)**.** *Under **(B3)**, **(B4)(a)–(c)** and **(B6)**, the working-risk conditions* (13), (14), *and* (15) *hold with probability tending to one. Specifically, take*

$$\kappa := \min\left\{\tfrac{1}{2}, \tfrac{\iota a}{2M}\right\}, \qquad \tau(b)^2 := \kappa b^\top \nabla^2 \widetilde{R}(\theta_0) b, \qquad c_0 := \frac{3\kappa\iota a}{4}.$$

*The two-point margin holds for* every *pair in $\mathcal{N}$, including pairs whose difference is outside the Lasso cone.*

*Proof.* Write $H_w := \nabla^2 \widetilde{R}(\theta_0)$. Under $p_i^w$ the usual observed-data information identity holds. If $\mathcal{I}_i^w$ is the intrinsic Fisher matrix, the chain rule gives

$$H_w = \frac{1}{n} \sum_i J_i^\top \mathcal{I}_i^w J_i \succeq \frac{\iota}{n} \sum_{i \in I_n} J_i^\top J_i \succeq \iota a\, I.$$

Second derivatives of $\mathsf{t}_i$ contribute zero at the truth because the expected intrinsic score vanishes. This calculation uses the *observed mixture* information, including posterior responsibilities; the gating information is not merely the Fisher information of a multinomial model with observed subtype labels.

Condition (8) now yields, for all $\theta \in \mathcal{N}$,

$$\nabla^2 \widetilde{R}(\theta) \succeq \tfrac{3}{4}\iota a I \succeq \tfrac{1}{2}\iota a I \succeq \kappa H_w,$$

where the last step uses $\|H_w\|_{\mathrm{op}} \leq M$. Integrating this matrix inequality along the segment from $\theta_2$ to $\theta_1$ proves

$$\widetilde{R}(\theta_1) - \widetilde{R}(\theta_2) - \dot{\widetilde{R}}(\theta_2)^\top(\theta_1 - \theta_2) \geq \tfrac{1}{2}\tau(\theta_1 - \theta_2)^2 \qquad (\theta_1, \theta_2 \in \mathcal{N}).$$

Finally $\tau(b)^2 = \kappa b^\top H_w b \geq \kappa\iota a\|b\|_2^2 \geq c_0\|b\|_2^2$ for *all* $b$, implying the required cone restricted eigenvalue and the $\Psi$-identifiability bound, even when $b_\gamma$ varies freely. □

**Lemma 4** (Separation at all fitted scores)**.** *Under **(B2)**, **(B4)(a)**, **(B5)** and $d_n \leq \bar{d}_n = o(1)$ from **(B8)**, there is a constant $c_{\mathrm{sep}} > 0$ such that, with probability tending to one,*

$$\inf_{\theta \in \Theta^{\mathrm{id}} \setminus \mathcal{N}} \{\widehat{R}(\theta) - \widehat{R}(\theta_0)\} \geq c_{\mathrm{sep}}.$$

*One may take $c_{\mathrm{sep}} = c_M a_D/2$, where $c_M > 0$ is the uniform mixture-identification constant in the proof.*

*Proof.* Working-score correct specification gives the exact identity

$$\widetilde{R}(\theta) - \widetilde{R}(\theta_0) = \frac{1}{n}\sum_i \mathrm{KL}\{p_i^w, p_i(\,\cdot\,; \theta, u_i)\}. \tag{16}$$

For $i \in I_n$, identifiable labelled Gaussian mixtures with nondegenerate intrinsic information satisfy, uniformly in $i$ and all feasible $\theta$,

$$\mathrm{KL}\{p_i^w, p_i(\,\cdot\,; \theta, u_i)\} \geq c_M \min\{\|\mathsf{t}_i(\theta) - \mathsf{t}_i(\theta_0)\|_2^2, 1\}. \tag{17}$$

To see the uniformity, Taylor expansion of KL at the true intrinsic parameter and the information lower bound $\iota$ give the quadratic bound nearby. Away from the true parameter, compactness of Gaussian mean/covariance sets and identification of the true mixture give a positive minimum. A zero-weight candidate does not identify its absent component's parameters, but it cannot reproduce the true $K$-component mixture. Candidate logits need not be bounded: replace them by their softmax weights, whose closed simplex is compact. True weights on $I_n$ lie in $[\epsilon, 1]$; softmax has a uniformly Lipschitz local inverse there, while logits escaping every fixed neighbourhood give weights a fixed distance from the true weights. The anchored mixture cannot equal the true $K$-component mixture at a boundary weight. This proves (17) with a fixed $c_M$. Equations (16)–(9) give a working-risk gap $c_M a_D$ outside $\mathcal{N}$.

It remains to transfer that gap to the actual conditional risk. For any mixture of subtype-specific Gaussian outcome densities,

$$|\log p_i(y; \theta, u_i)| \leq \max_k |\log f_k(y; x_i, \psi_k)|.$$

Uniformly bounded $x_i$, compact outcome parameters and covariance eigenvalue bounds provide a constant $C_R < \infty$ such that

$$\sup_{i,r,\theta} \int f_r(y; x_i, \psi_{0r})|\log p_i(y; \theta, u_i)|\, dy \leq C_R.$$

Using $p_i^0 - p_i^w = \sum_k (\pi_{ik}^0 - \pi_{ik}^w) f_k(\cdot; x_i, \psi_{0k})$ and (12) yields

$$\sup_{\theta \in \Theta^{\mathrm{id}}} |\widehat{R}(\theta) - \widetilde{R}(\theta)| \leq \frac{C_R}{n}\sum_i w_i \leq 2C_R d_n. \tag{18}$$

Consequently the contrast $\widehat{R}(\theta) - \widehat{R}(\theta_0)$ differs from the working contrast by at most $4C_R d_n$. On the high-probability event $d_n \leq \bar{d}_n$, this is eventually below $c_M a_D/2$. The claim follows. □

**Remark 4.** *For the Gaussian outcome model of Section 2, the envelope bounds hold with*

$$S_i \lesssim (1 + \|x_i\|_2)(1 + \|y_i\|_2)^2, \qquad H_i,\, T_i \lesssim (1 + \|x_i\|_2)^2(1 + \|y_i\|_2)^3,$$

*where the implied constants depend only on the bounds defining the compact parameter set and on* $0 < \underline{\sigma}^2 \leq \lambda_{\min}(\Sigma_k) \leq \lambda_{\max}(\Sigma_k) \leq \bar{\sigma}^2 < \infty$. *In our applications the covariates are bounded and* $y_i$ *is Gaussian conditional on subtype, so* $\|y_i\|_2$ *is sub-Gaussian and a fixed power* $(1+\|y_i\|_2)^m$ *is sub-Weibull with index* $\alpha = 2/m$. *Condition* (6) *therefore holds with* $\alpha = 2/3$.

**Remark 5.** *(boundedness of the mixture density). The criterion* $\mathcal{L}_i = -\log p_i$ *is not bounded below on* $\Theta^{\mathrm{id}}$, *and no lower bound on* $p_i$ *is assumed; none is needed. Every derivative of* $\mathcal{L}_i$ *used below depends on* $p_i$ *only through the posterior responsibilities* $\tau_{ik} = \pi_{ik} f_{ik}/p_i$, *which lie in* $[0, 1]$ *and sum to one: the scores are* $\nabla_{\gamma_k} \mathcal{L}_i = (\pi_{ik} - \tau_{ik})u$ *and* $\nabla_{\psi_k} \mathcal{L}_i = -\tau_{ik} s_{ik}(\psi_k)$, *and the higher derivatives are polynomial in* $\pi_i, \tau_i \in \Delta^{K-1}$ *with coefficients involving only* $u$, $s_{ik}$ *and* $H_{ik}$. *All bounds below therefore hold without any restriction on* $\inf p_i$.

**Label identification.** The mixture criterion is invariant under simultaneous permutations of the $K$ component labels. Throughout this section, the parameter space is restricted to a label-identified subset $\Theta^{\mathrm{id}}$ containing one representative from each permutation-equivalence class in a neighborhood of the truth. The true component parameters are assumed distinct, so the chosen representative is unique. All statements of uniqueness below refer to this label-identified parameter space.

**Outcome derivative envelopes.** Let

$$s_{ik}(\psi_k) := \nabla_{\psi_k} \log f_{ik}(\psi_k), \qquad H_{ik}(\psi_k) := \nabla^2_{\psi_k \psi_k} \log f_{ik}(\psi_k).$$

Assume that, on the compact parameter set, there are random envelopes $S_i, H_i, T_i$ satisfying

$$\max_k \sup_{\psi_k} \|s_{ik}(\psi_k)\|_2 \leq S_i, \qquad \max_k \sup_{\psi_k} \|H_{ik}(\psi_k)\|_{\mathrm{op}} \leq H_i,$$

with an analogous bound $T_i$ for the third derivatives, and that these envelopes have sub-Weibull tails. Condition (6) implies $\mathbb{E}(S_i^8 + H_i^4 + T_i^4) < \infty$ and hence all the moment bounds used below.

*Scope of the first-stage bound.* Theorem 1 controls only the leading $q_0$ coordinates of the rank-$q$ fit. The standardized extra columns are handled through (3), **(B7)**, and the conditions in **(B4)–(B5)**. No bound on the full $q$-dimensional factor-score error is used.

We establish the estimation guarantee for the subtype-membership coefficient by adapting the two-case argument of Elsener and van de Geer (2018), denoted as EvdG in the following writing. Since only the $\gamma$ block is penalized, the proof below treats the unpenalized outcome block directly rather than invoking their norm-penalty theorem. The rate is governed by the effective sparsity $s_\gamma$ of the true coefficient in the rotated coordinates — the number of nonzero membership coefficients — rather than by the ambient Bayesian-GFA dimension $q$, which enters only through $\log q$.

Write $\vartheta := (\gamma, \Psi) \in \mathbb{R}^d$, $d = q(K-1)+d_\Psi$, for the working parameter. Let $R_n(\vartheta; u) := \mathcal{L}_n(\gamma, \Psi; u)$, $R(\vartheta) := \mathcal{L}(\gamma, \Psi)$. The penalty is $\Omega(\vartheta) := \|\gamma\|_1$; its dual pairing on the penalized block uses $\|\cdot\|_\infty$.

#### Basic inequality for the global minimizer

Because $\widehat{\vartheta} := (\widehat{\gamma}, \widehat{\Psi})$ minimizes $R_n(\cdot; \widehat{\eta}) + \lambda_n \Omega(\cdot)$ over the compact convex feasible set $\Theta^{\mathrm{id}}$, comparison with any feasible $\vartheta$ gives the basic inequality $R_n(\widehat{\vartheta}; \widehat{\eta}) + \lambda_n \Omega(\widehat{\vartheta}) \leq R_n(\vartheta; \widehat{\eta}) + \lambda_n \Omega(\vartheta)$, whence, by directional optimality of the global minimizer on the convex feasible set,

$$-\dot{R}_n(\widehat{\vartheta};\widehat{\eta})^\top(\vartheta-\widehat{\vartheta}) \;\leq\; \lambda_n\Omega(\vartheta)-\lambda_n\Omega(\widehat{\vartheta}), \qquad \forall\,\vartheta\in\Theta^{\mathrm{id}}. \tag{19}$$

No subgradient argument is needed; (19) is the sole optimization property used. Because $\Omega$ is convex and $R_n(\cdot;\widehat{\eta})$ is differentiable, (19) is also the first-order optimality condition of the penalized criterion on the convex set $\Theta^{\mathrm{id}}$, so it holds at every stationary point of the criterion, not only at the global minimizer.

The working-risk curvature and identification conditions are stated in (13)–(15) and established in Lemma 3 before they are used in the oracle argument.

#### Ingredients for the oracle inequality

**Sparsity and effective sparsity.** The penalty is decomposable on the $\gamma$ block: $\Omega(\gamma)=\Omega(\gamma_S)+\Omega(\gamma_{S^c})$. It is a seminorm on $(\gamma,\Psi)$, so the final two-case argument is proved directly and does not apply EvdG's norm theorem literally.

$\Omega$-effective sparsity: For $L>0$, $\delta_\Omega(\tau,L,S):=\min\{\tau(b_S-b_{S^c}):\Omega(b_S)=1,\ \Omega^{S^c}(b_{S^c})\leq L\}$ and $\Gamma_\Omega^2(\tau,L,S):=\delta_\Omega^{-2}$.

**Lemma 5** (Effective sparsity for MVClust)**.** *Under Condition* (14)*, for $S=S^\star$ and any $0<L\leq\bar{L}$,* $\Gamma_\Omega(\tau,L,S)\leq\sqrt{s_\gamma/c_0}$.

*Proof.* For $b$ with $\Omega(b_S)=1$, Cauchy–Schwarz over the $s_\gamma$ nonzero coordinates gives $1=\|b_S\|_1\leq\sqrt{s_\gamma}\|b_S\|_2$. The vector $b_S-b_{S^c}$ (with zero $\Psi$-part) satisfies $\Omega\big((b_S-b_{S^c})_{S^c}\big)=\Omega(b_{S^c})\leq L\leq\bar{L}\,\Omega(b_S)$, so it lies in $\mathcal{C}_{\bar{L}}$, and Condition (14) gives $\tau(b_S-b_{S^c})^2\geq c_0\|b_S-b_{S^c}\|_2^2\geq c_0\|b_S\|_2^2\geq c_0/s_\gamma$ over the constraint set. Hence $\delta_\Omega\geq\sqrt{c_0/s_\gamma}$ for every $L\leq\bar{L}$. Only curvature on the cone is used. $\square$

**Lemma 6** (Uniform plug-in gradient gap)**.** *Suppose **(B2)**–**(B3)** hold and the conditional outcome model preceding* (4) *is correct. Then $\nabla\widetilde{R}(\theta_0)=0$ and, pathwise,*

$$\sup_{\theta\in\Theta^{\mathrm{id}}}\|\nabla_\gamma(\widehat{R}-\widetilde{R})(\theta)\|_\infty\leq 2d_n, \qquad \sup_{\theta\in\Theta^{\mathrm{id}}}\|\nabla_\Psi(\widehat{R}-\widetilde{R})(\theta)\|_2\leq 2KM_Sd_n.$$

*In particular* $\|\nabla_\gamma\widehat{R}(\theta_0)\|_\infty\leq 2d_n$.

*Proof.* Write $m_i(\theta;y):=-\log p_i(y;\theta,u_i)$ with $u_i=\widehat{\eta}_i$. The envelopes in **(B3)** permit differentiation under the integral sign. Since $p_i^w=p_i(\,\cdot\,;\theta_0,u_i)$, the working model is correctly specified at $\theta_0$, so $\int p_i^w(y)\nabla_\theta m_i(\theta_0;y)\,dy=-\nabla_\theta\int p_i(y;\theta,u_i)\,dy\big|_{\theta_0}=0$ for every $i$; averaging gives $\nabla\widetilde{R}(\theta_0)=0$.

For the gap, by (4) and (11),

$$(\widehat{R}-\widetilde{R})(\theta)=\frac{1}{n}\sum_i\int(p_i^0-p_i^w)(y)\,m_i(\theta;y)\,dy, \qquad p_i^0-p_i^w=\sum_r(\pi_{ir}^0-\pi_{ir}^w)f_r(\,\cdot\,;x_i,\psi_{0r}),$$

where $\pi_{ir}^0=\pi_{ir}(\eta_i;\gamma_0)$, so that $\int|p_i^0-p_i^w|\leq w_i$. For the membership block, $\nabla_{\gamma_k}m_i(\theta;y)=\zeta_{ik}(\theta;y)\,u_i$ with $|\zeta_{ik}|\leq 1$; hence $|\int(p_i^0-p_i^w)\zeta_{ik}(\theta;y)\,dy|\leq w_i$ for every $\theta$. By Cauchy–Schwarz, (12) and (3), for every coordinate $(j,k)$ and every $\theta$,

$$\big|\partial_{\gamma_{jk}}(\widehat{R}-\widetilde{R})(\theta)\big|\leq\frac{1}{n}\sum_i w_i|u_{ij}|\leq\Big(\frac{1}{n}\sum_i w_i^2\Big)^{1/2}\Big(\frac{1}{n}\sum_i u_{ij}^2\Big)^{1/2}\leq 2d_n.$$

For the outcome block, $\nabla_{\psi_k} m_i(\theta; y) = -\tau_{ik}(\theta; y) s_{ik}(y; \psi_k)$ with $0 \leq \tau_{ik} \leq 1$, so the uniform cross-component moment bound in **(B3)** gives

$$\left\| \int (p_i^0 - p_i^w)(y) \nabla_{\psi_k} m_i(\theta; y)\, dy \right\|_2 \leq \sum_r |\pi_{ir}^0 - \pi_{ir}^w| \int f_r(y; x_i, \psi_{0r}) \| s_{ik}(y; \psi_k) \|_2\, dy \leq M_S w_i.$$

Summing over the $K$ disjoint outcome blocks and averaging over $i$, $\|\nabla_\Psi (\widehat{R} - \widetilde{R})(\theta)\|_2 \leq K M_S n^{-1} \sum_i w_i \leq 2K M_S d_n$ by (12). The final claim follows from $\nabla \widetilde{R}(\theta_0) = 0$. □

**Lemma 7** (Pointwise conditional $\ell_\infty$ bound)**.** *Fix $\theta \in \Theta^{\mathrm{id}}$ and set, for $j \leq q$ and $2 \leq k \leq K$,*

$$T_{jk}(\theta) := \frac{1}{n} \sum_{i=1}^n \Big\{ \zeta_{ik}(\theta; \widehat{\eta}_i) - \mathbb{E}\big[\zeta_{ik}(\theta; \widehat{\eta}_i) \mid \mathcal{F}_n, x_i\big] \Big\} \widehat{\eta}_{ij},$$

*so that $\{T_{jk}(\theta)\}_{j,k}$ is the $\gamma$-block of $\dot{\mathcal{L}}_n(\theta; \widehat{\eta}) - \dot{\widehat{R}}(\theta)$. Then for every $t > 0$,*

$$\mathbb{P}\Big( \max_{j \leq q,\, k \leq K} |T_{jk}(\theta)| > t \;\Big|\; \mathcal{F}_n, x_{1:n} \Big) \leq 2qK \exp\Big( -\frac{n\, t^2}{2} \Big), \tag{20}$$

*and consequently*

$$\max_{j \leq q,\, k \leq K} |T_{jk}(\theta)| = O_p\Big( \sqrt{\tfrac{\log q}{n}} \Big). \tag{21}$$

*Proof.* The stationary GFA draw $(\Lambda^{(t)}, \Phi^{(t)})$, hence the posterior-mean map $C^{(t)} := \Lambda^{(t)\top} \widehat{\Sigma}^{-1}$ (so that $\widehat{\nu}_i = C^{(t)} X_i$), hence every score $\widehat{\eta}_{ij}$, is $\mathcal{F}_n$-measurable. Conditionally on $\mathcal{F}_n$ the scores are therefore *constants*, and the only randomness remaining in $T_{jk}$ enters through $\zeta_{ik}$, a function of $(y_i, x_i)$ and the now-fixed $\widehat{\eta}_i$. Given $(\mathcal{F}_n, x_{1:n})$ the responses $y_1, \ldots, y_n$ are independent, so the summands

$$\xi_i := \Big\{ \zeta_{ik}(\theta; \widehat{\eta}_i) - \mathbb{E}[\zeta_{ik}(\theta; \widehat{\eta}_i) \mid \mathcal{F}_n, x_i] \Big\} \widehat{\eta}_{ij}$$

are independent and mean zero *for every $\theta$*.

Since $\zeta_{ik} \in [-1, 1]$, the centered multiplier ranges over an interval of length at most 2, so $\xi_i$ ranges over an interval of length $b_i := 2|\widehat{\eta}_{ij}|$. By the unit column norms (3),

$$\sum_{i=1}^n b_i^2 = 4 \sum_{i=1}^n \widehat{\eta}_{ij}^2 = 4n.$$

Hoeffding's inequality, applied conditionally on $(\mathcal{F}_n, x_{1:n})$, gives

$$\mathbb{P}\big( |T_{jk}(\theta)| > t \mid \mathcal{F}_n, x \big) = \mathbb{P}\Big( \Big| \sum_i \xi_i \Big| > nt \;\Big|\; \mathcal{F}_n, x \Big) \leq 2 \exp\Big( -\frac{2n^2 t^2}{\sum_i b_i^2} \Big) = 2 \exp\Big( -\frac{nt^2}{2} \Big).$$

The exponent involves $\sum_i \widehat{\eta}_{ij}^2$, that is, the second moment of *coordinate $j$ alone*; the other $q - 1$ coordinates do not appear. This is the precise content of the phrase “governed by the per-coordinate variance”. (Bernstein's inequality, with conditional variance $\frac{1}{n} \sum_i \mathrm{Var}(\zeta_{ik} \mid \cdot) \widehat{\eta}_{ij}^2 \leq 1$, gives the same order with a smaller constant.)

Taking a union over the $q$ coordinates and the $K - 1$ non-reference classes gives (20). Choosing $t = \{2 \log(2qK/\alpha)/n\}^{1/2}$ makes the right-hand side at most $\alpha$; with $K$ fixed, $\log(qK) \asymp \log q$, and (21) follows on integrating over $\mathcal{F}_n$. The number of noise coordinates thus enters only inside a logarithm. □

#### Uniform empirical-process bounds

**Probabilistic tools for Lemmas 8 and 9.** Both lemmas are proved conditionally on $(\mathcal{F}_n, x_{1:n})$. Under this conditioning the fitted scores $\widehat{\eta}_{ij}$ are constants and the responses $y_1, \ldots, y_n$ are independent. All processes below are continuous in $\theta$ on the compact $\Theta^{\mathrm{id}}$, so suprema may be taken over a countable dense subset and are measurable. $(\epsilon_i)$, $(\epsilon_{ic})$ and $(\epsilon'_{ic})$ denote independent Rademacher variables, independent of all data, and $C_D$ denotes the absolute constant of Dudley's bound. We use:

(T1) *Symmetrization.* For independent $Z_1, \ldots, Z_n$ and a class of functions $\{(f_1, \ldots, f_n)\}$,

$$\mathbb{E} \sup_f \left| \sum_i \{f_i(Z_i) - \mathbb{E} f_i(Z_i)\} \right| \leq 2\, \mathbb{E} \sup_f \left| \sum_i \epsilon_i f_i(Z_i) \right|.$$

(T2) *Vector contraction* (Maurer, 2016, Theorem 3). Let $V \subseteq (\mathbb{R}^m)^n$ be countable and let $h_i$ satisfy $|h_i(v_i) - h_i(v'_i)| \leq L_i \|v_i - v'_i\|_2$ for all $v, v' \in V$, with constants $L_i > 0$. Then

$$\mathbb{E} \sup_{v \in V} \sum_{i=1}^n \epsilon_i\, h_i(v_i) \;\leq\; \sqrt{2}\, \mathbb{E} \sup_{v \in V} \sum_{i=1}^n \sum_{c=1}^m \epsilon_{ic}\, L_i\, v_{ic}.$$

This is Maurer's Theorem 3 with $\psi_i(v) := h_i(v_i)$ and $\varphi_i(v) := L_i v_i$, since $\psi_i(v) - \psi_i(v') \leq L_i \|v_i - v'_i\|_2 = \|\varphi_i(v) - \varphi_i(v')\|_2$. If moreover some $v^0 \in V$ has $h_i(v_i^0) = 0$ for all $i$, then both $\sup_v \sum_i \epsilon_i h_i(v_i)$ and $\sup_v \sum_i \epsilon_i \{-h_i(v_i)\}$ are nonnegative, so $\sup_v |\sum_i \epsilon_i h_i(v_i)| \leq \sup_v \sum_i \epsilon_i h_i(v_i) + \sup_v \sum_i \epsilon_i \{-h_i(v_i)\}$, and applying the bound to $h_i$ and to $-h_i$ gives

$$\mathbb{E} \sup_{v \in V} \left| \sum_i \epsilon_i\, h_i(v_i) \right| \;\leq\; 2\sqrt{2}\, \mathbb{E} \sup_{v \in V} \sum_{i,c} \epsilon_{ic}\, L_i\, v_{ic}. \tag{22}$$

(T3) *Sub-Gaussian maximal inequality.* If $Y_1, \ldots, Y_N$ are each sub-Gaussian with variance proxy $\sigma^2$, then $\mathbb{E} \max_{m \leq N} |Y_m| \leq \sqrt{2\sigma^2 \log(2N)}$. A Rademacher sum $\sum_i \epsilon_i w_i$ is sub-Gaussian with variance proxy $\sum_i w_i^2$.

(T4) *Dudley's bound.* If $(X_t)_{t \in \mathcal{T}}$ has increments $X_t - X_s$ sub-Gaussian with variance proxy $\rho(s,t)^2$, then $\mathbb{E} \sup_{t \in \mathcal{T}} (X_t - X_{t_0}) \leq C_D \int_0^{\mathrm{diam}_\rho(\mathcal{T})} \sqrt{\log N(\varepsilon, \mathcal{T}, \rho)}\, d\varepsilon$.

(T5) *McDiarmid's inequality.* If $F(y_1, \ldots, y_n)$ changes by at most $c_i$ when $y_i$ alone is changed, then $\Pr\big(F - \mathbb{E}F \geq t\big) \leq \exp\big(-2t^2 / \sum_i c_i^2\big)$.

**Representation through linear predictors.** For $x \in \mathbb{R}^K$ write

$$\mathrm{LSE}(x) := \log \sum_{k=1}^K e^{x_k}, \qquad \mathrm{sm}_k(x) := \frac{e^{x_k}}{\sum_r e^{x_r}}.$$

Since $\nabla \mathrm{LSE}(x) = \mathrm{sm}(x)$ has $\ell_1$ norm one, and by (42),

$$|\mathrm{LSE}(x) - \mathrm{LSE}(x')| \leq \|x - x'\|_\infty, \qquad |\mathrm{sm}_k(x) - \mathrm{sm}_k(x')| \leq 2\|x - x'\|_\infty. \tag{23}$$

For $\theta = (\gamma, \Psi)$ put

$$\beta_{ik} := \widehat{\eta}_i^\top \gamma_{0,k}, \qquad g_{ik}(\gamma) := \widehat{\eta}_i^\top (\gamma_k - \gamma_{0,k}) \;\; (g_{i1} \equiv 0), \qquad a_{ik}(\Psi) := \log f_{ik}(\psi_k),$$

and $v_i(\theta) := \big(g_i(\gamma), a_i(\Psi)\big) \in \mathbb{R}^{K-1} \times \mathbb{R}^K$, where $g_i := (g_{ik})_{k=2}^K$. Given $(\mathcal{F}_n, x_{1:n})$ the vector $\beta_i$ is fixed. Since $\pi_{ik}$ has logits $\widehat{\eta}_i^\top \gamma_k = \beta_{ik} + g_{ik}$,

$$\pi_{ik} = \mathrm{sm}_k(\beta_i + g_i), \qquad \tau_{ik} = \mathrm{sm}_k(\beta_i + g_i + a_i), \qquad m_i = \mathrm{LSE}(\beta_i + g_i) - \mathrm{LSE}(\beta_i + g_i + a_i), \tag{24}$$

the last because $p_i = \sum_k \pi_{ik} f_{ik} = \exp\{\mathrm{LSE}(\beta_i + g_i + a_i) - \mathrm{LSE}(\beta_i + g_i)\}$. Thus every quantity entering Lemmas 8–9 depends on $\theta$ only through $v_i(\theta)$, and on the ambient dimension only through the linear predictors $g_{ik}$. Two facts about the parameter set are used: on $\Theta^{\mathrm{id}}$,

$$\sum_{k=2}^K \|\gamma_k - \gamma_{0,k}\|_1 = \Omega(\gamma - \gamma_0) \le \Omega(\gamma) + \Omega(\gamma_0) \le 2G_1, \tag{25}$$

and, with $\Theta_\Psi$ the projection of $\Theta^{\mathrm{id}}$ onto $\Psi$ (compact and convex) and $D_\Psi := \mathrm{diam}(\Theta_\Psi)$, the mean value theorem and (6) give $|a_{ik}(\Psi) - a_{ik}(\Psi')| \le S_i \|\Psi - \Psi'\|_2$.

**Lemma 8** (Uniform $\ell_\infty$ bound over the parameter space)**.** *Let $K$ and $d_\Psi$ be fixed, let $\Theta^{\mathrm{id}}$ be compact with $\Omega(\gamma) \le G_1$ on it, and let the envelope $S_i$ of* (6) *satisfy the conditional moment bound*

$$\mathbb{E}\big[S_i^2 \mid \mathcal{F}_n, x_i\big] \le \bar{\sigma}_S^2 \qquad \textit{almost surely, for all } i. \tag{26}$$

*Define the maximal empirical fourth moment of the standardized fitted scores,*

$$\mu_{4,n} := \max_{j \le q} \frac{1}{n} \sum_{i=1}^n \widehat{\eta}_{ij}^4 \qquad (\ge 1 \textit{ by } (3) \textit{ and Jensen}),$$

*and, with $T_{jk}$ as in Lemma 7,*

$$Z := \sup_{\theta \in \Theta^{\mathrm{id}}} \max_{j \le q,\ 2 \le k \le K} \big|T_{jk}(\theta) - T_{jk}(\theta_0)\big|.$$

*Then there is an absolute constant $C$ such that, for every $\alpha \in (0, 1)$, with conditional probability at least $1 - \alpha$ given $(\mathcal{F}_n, x_{1:n})$,*

$$Z \ \le \ \kappa_n + \sqrt{\frac{8 \log\{q(K-1)/\alpha\}}{n}}, \qquad \kappa_n := C\Big\{G_1 \sqrt{\frac{\mu_{4,n} \log(2qK)}{n}} + D_\Psi\, \bar{\sigma}_S \sqrt{\frac{K d_\Psi}{n}}\Big\}. \tag{27}$$

*Consequently, if $\log q = o(n)$ and $\mu_{4,n} = O_p(1)$,*

$$\sup_{\theta \in \Theta^{\mathrm{id}}} \max_{j \le q,\ 2 \le k \le K} |T_{jk}(\theta)| = O_p\Big(\sqrt{\frac{\log q}{n}}\Big). \tag{28}$$

*Proof.* Fix $j \le q$ and $2 \le k \le K$ and write $Z_{jk} := \sup_{\theta \in \Theta^{\mathrm{id}}} |T_{jk}(\theta) - T_{jk}(\theta_0)|$.

*Step 1: reduction to a fixed Lipschitz map of $v_i(\theta)$.* Put $\xi_{ik}(\theta) := \zeta_{ik}(\theta; \widehat{\eta}_i) - \zeta_{ik}(\theta_0; \widehat{\eta}_i)$. By the definition of $T_{jk}$ in Lemma 7,

$$T_{jk}(\theta) - T_{jk}(\theta_0) = \frac{1}{n} \sum_{i=1}^n \big\{\xi_{ik}(\theta) - \mathbb{E}[\xi_{ik}(\theta) \mid \mathcal{F}_n, x_i]\big\}\, \widehat{\eta}_{ij}. \tag{29}$$

By (24), $\xi_{ik}(\theta) = \phi_{ik}(v_i(\theta))$ with

$$\phi_{ik}(g, a) := \mathrm{sm}_k(\beta_i + g) - \mathrm{sm}_k(\beta_i + g + a) - \big\{\mathrm{sm}_k(\beta_i) - \mathrm{sm}_k(\beta_i + a_i(\Psi_0))\big\},$$

a map that, given the data, does not depend on $\theta$, and that vanishes at $v_i(\theta_0) = (0, a_i(\Psi_0))$. By (23) and the Cauchy–Schwarz inequality $4x + 2y \leq \sqrt{20}\,(x^2 + y^2)^{1/2}$,

$$|\phi_{ik}(g, a) - \phi_{ik}(g', a')| \leq 4\|g - g'\|_\infty + 2\|a - a'\|_\infty \leq 2\sqrt{5}\,\big\|(g, a) - (g', a')\big\|_2.$$

Hence $h_i(w) := \widehat{\eta}_{ij}\,\phi_{ik}(w)$ is Lipschitz with constant $L_i := 2\sqrt{5}\,|\widehat{\eta}_{ij}|$ and vanishes at $v_i(\theta_0)$. (Indices with $\widehat{\eta}_{ij} = 0$ contribute nothing and are dropped.) Note also that $|\xi_{ik}| \leq 2$, because $|\zeta_{ik}| \leq 1$.

*Step 2: symmetrization and vector contraction.* By (29) and (T1), then (22) with the reference tuple $v^0 = (v_i(\theta_0))_i$, and finally splitting the supremum of a sum into a sum of suprema over the projections of $\Theta^{\mathrm{id}}$,

$$\begin{aligned}
\mathbb{E}\big[Z_{jk} \mid \mathcal{F}_n, x_{1:n}\big] &\leq \frac{2}{n}\,\mathbb{E}\bigg[\sup_\theta \bigg|\sum_i \epsilon_i\, h_i\big(v_i(\theta)\big)\bigg| \,\bigg|\, \mathcal{F}_n, x_{1:n}\bigg] \\
&\leq \frac{4\sqrt{2}}{n}\bigg\{\underbrace{\mathbb{E}\sup_\gamma \sum_i \sum_{k'=2}^{K} \epsilon_{ik'}\, L_i\, g_{ik'}(\gamma)}_{=:A} + \underbrace{\mathbb{E}\sup_{\Psi \in \Theta_\Psi} \sum_i \sum_{k'=1}^{K} \epsilon'_{ik'}\, L_i\, a_{ik'}(\Psi)}_{=:B}\bigg\},
\end{aligned} \tag{30}$$

the expectations in $A$ and $B$ being conditional on $(\mathcal{F}_n, x_{1:n})$.

*Step 3: the linear part $A$.* With $W_{k'j'} := \sum_i \epsilon_{ik'} L_i \widehat{\eta}_{ij'}$,

$$\sum_{i,k'} \epsilon_{ik'} L_i g_{ik'}(\gamma) = \sum_{k'=2}^{K} \sum_{j'=1}^{q} (\gamma_{k'} - \gamma_{0,k'})_{j'}\, W_{k'j'} \leq 2G_1 \max_{k',j'} |W_{k'j'}|$$

by Hölder and (25). Each $W_{k'j'}$ is a Rademacher sum with variance proxy

$$\sum_i L_i^2\, \widehat{\eta}_{ij'}^2 = 20 \sum_i \widehat{\eta}_{ij}^2\, \widehat{\eta}_{ij'}^2 \leq 20 \bigg(\sum_i \widehat{\eta}_{ij}^4\bigg)^{1/2} \bigg(\sum_i \widehat{\eta}_{ij'}^4\bigg)^{1/2} \leq 20\, n\, \mu_{4,n},$$

so (T3) over the $N = q(K - 1)$ pairs $(k', j')$ gives

$$A \leq 2G_1 \sqrt{40\, n\, \mu_{4,n}\, \log\{2q(K - 1)\}}.$$

This is the only place the multiplier $\widehat{\eta}_{ij}$ matters. It enters through the fourth moment $\mu_{4,n}$ rather than through $M_n := \max_{i,j} |\widehat{\eta}_{ij}|$, because the $i$-dependent Lipschitz constants in (T2) keep $|\widehat{\eta}_{ij}|$ paired with $|\widehat{\eta}_{ij'}|$ inside one sum.

*Step 4: the outcome part $B$.* Since $\sum_{i,k'} \epsilon'_{ik'} L_i a_{ik'}(\Psi_0)$ has mean zero and does not depend on $\Psi$, $B = \mathbb{E}\sup_\Psi (X_\Psi - X_{\Psi_0})$ with $X_\Psi := \sum_{i,k'} \epsilon'_{ik'} L_i a_{ik'}(\Psi)$. Given the data, the increments are sub-Gaussian with variance proxy

$$\sum_{i,k'} L_i^2 \{a_{ik'}(\Psi) - a_{ik'}(\Psi')\}^2 \leq \rho(\Psi, \Psi')^2, \qquad \rho(\Psi, \Psi') := \sqrt{20K} \bigg(\sum_i \widehat{\eta}_{ij}^2 S_i^2\bigg)^{1/2} \|\Psi - \Psi'\|_2.$$

$\Theta_\Psi \subset \mathbb{R}^{d_\Psi}$ has diameter $D_\Psi$, so $N(\varepsilon, \Theta_\Psi, \|\cdot\|_2) \leq (3D_\Psi/\varepsilon)^{d_\Psi}$ and

$$\operatorname{diam}_\rho(\Theta_\Psi) \leq \sqrt{20K}\, \bigg(\sum_i \widehat{\eta}_{ij}^2 S_i^2\bigg)^{1/2} D_\Psi =: \Delta_\rho.$$

By (T4) and the substitution $\varepsilon = \Delta_\rho u$,

$$\mathbb{E}_{\epsilon'} \sup_{\Psi} (X_\Psi - X_{\Psi_0}) \le C_D\, \Delta_\rho \sqrt{d_\Psi} \int_0^1 \sqrt{\log(3/u)}\, du \le 2C_D \sqrt{20K d_\Psi}\, D_\Psi \Big( \sum_i \widehat{\eta}_{ij}^2 S_i^2 \Big)^{1/2},$$

using $\int_0^1 \sqrt{\log(3/u)}\, du \le (1 + \log 3)^{1/2} < 2$. Taking the conditional expectation over $y_{1:n}$ and applying Jensen, (26) and (3),

$$B \;\le\; 2C_D \sqrt{20K d_\Psi}\, D_\Psi \Big( \sum_i \widehat{\eta}_{ij}^2\, \mathbb{E}[S_i^2 \mid \mathcal{F}_n, x_i] \Big)^{1/2} \le 2C_D \sqrt{20K d_\Psi}\, D_\Psi\, \bar{\sigma}_S \sqrt{n}.$$

*Step 5: conditional mean.* Inserting Steps 3 and 4 into (30),

$$\mathbb{E}\big[Z_{jk} \mid \mathcal{F}_n, x_{1:n}\big] \le \frac{4\sqrt{2}}{n} \Big\{ 2G_1 \sqrt{40 n \mu_{4,n} \log(2qK)} + 2C_D \sqrt{20K d_\Psi}\, D_\Psi \bar{\sigma}_S \sqrt{n} \Big\} \;\le\; \kappa_n$$

for a suitable absolute $C$ in $\kappa_n$. The bound does not depend on $(j, k)$.

*Step 6: concentration and union bound.* Given $(\mathcal{F}_n, x_{1:n})$, $Z_{jk}$ is a function of the independent $y_1, \ldots, y_n$. The conditional mean in (29) does not depend on $y_i$, and $|\xi_{ik}| \le 2$, so replacing $y_i$ changes each $T_{jk}(\theta) - T_{jk}(\theta_0)$, and hence $Z_{jk}$, by at most $c_i := 4|\widehat{\eta}_{ij}|/n$. By (3), $\sum_i c_i^2 = 16/n$, and (T5) gives $\Pr(Z_{jk} \ge \mathbb{E}[Z_{jk} \mid \cdot] + t \mid \mathcal{F}_n, x_{1:n}) \le \exp(-nt^2/8)$. A union bound over the $q(K-1)$ pairs $(j, k)$, with $t = \{8 \log(q(K-1)/\alpha)/n\}^{1/2}$ and Step 5, yields (27).

*Step 7: consequence.* By Lemma 7, $\max_{j,k} |T_{jk}(\theta_0)| = O_p(\sqrt{\log q/n})$. If $\mu_{4,n} = O_p(1)$, then $\kappa_n = O_p(\sqrt{\log q/n})$, since $K$, $d_\Psi$, $G_1$, $D_\Psi$ and $\bar{\sigma}_S$ are fixed; and the deviation term in (27) is $O(\sqrt{\log q/n})$ for fixed $\alpha$. Since $\alpha$ is arbitrary, the triangle inequality gives (28). $\square$

**Remark 6** (What the uniform bound gives Condition (31), and what it does not need)**.** *The $(j, k)$ entry of the $\gamma$-block of $\dot{\mathcal{L}}_n(\theta'; \widehat{\eta}) - \dot{\widehat{R}}(\theta')$ is $T_{jk}(\theta')$ (Lemma 7). By Hölder and the conditional bounds* (20) *and* (27)*, with probability tending to one and* simultaneously for all $\theta' \in \Theta^{\mathrm{id}} \supseteq \mathcal{N}$,

$$\Big| \sum_{j,k} T_{jk}(\theta')\, (\gamma_0 - \gamma')_{jk} \Big| \;\le\; \max_{j,k} |T_{jk}(\theta')|\; \Omega(\theta' - \theta_0) \;\le\; C_\varepsilon \sqrt{\frac{(1 + \mu_{4,n}) \log(2qK)}{n}}\; \Omega(\theta' - \theta_0),$$

*which is the empirical part of the $\gamma$-block of Condition* (31)*, at the level $C_\varepsilon \sqrt{(1 + \mu_{4,n}) \log(2qK)/n} = O_p(\sqrt{\log q/n})$. This observed score-moment factor permits **(B7)** to remain an $O_p(1)$ assumption while the bound holds with probability tending to one.*

*Three things are* not *needed. (i) No restriction to the cone*

$$\mathcal{C} := \big\{ \theta = (\gamma, \Psi) :\; \Omega(\gamma_{S^{\star c}}) \le L\, \Omega(\gamma_{S^\star} - \gamma_{0,S^\star}) \big\}, \qquad L := \frac{\overline{\lambda}}{(1 - \delta)\underline{\lambda}},$$

*of* (47)*, with $S^\star = \operatorname{supp}(\gamma_0)$ and $\underline{\lambda}$, $\overline{\lambda}$, $\delta$ as in Theorem 2. This matters: the proof of Theorem 2 invokes Condition* (31) *at $\widehat{\vartheta}$ in Case 2 precisely* in order to derive *membership in $\mathcal{C}$, so a bound valid only on $\mathcal{C}$ would be circular. (ii) No peeling over shells of $\Omega(\theta - \theta_0)$ and no two-stage refinement of the rate: the bound is uniform at the $\lambda_\varepsilon$ level, so there is no quadratic term $\Omega(\theta' - \theta_0)^2$ to absorb. (iii) No condition coupling $s_\gamma$ with $M_n$; the only requirement on the scores beyond* (3) *is $\mu_{4,n} = O_p(1)$.*

**Where these are used.** Lemma 6 bounds the gradient gap $\nabla(\widehat{R} - \widetilde{R})$ uniformly at the level $d_n$; it enters Condition (31) and forces the $\bar{d}_n$ term in $\lambda_\varepsilon$ and hence in the tuning (43). Lemmas 7 and 8 (the $\gamma$-block) and Lemma 10 (the outcome block) verify Condition (31) below, with $\lambda_\varepsilon \asymp \sqrt{\log q/n} + \bar{d}_n$ and $\lambda_* = O_p(\log q/n + \bar{d}_n^2)$; see the verification following Lemma 10.

Empirical process condition:

There are $\lambda_\varepsilon > 0$, $\lambda_* \geq 0$, $0 \leq \gamma_{\mathrm{c}} < 1$ such that, on an event of probability tending to one, for all $\vartheta' \in \mathcal{N}$,

$$\left|\big(\dot{\mathcal{L}}_n(\vartheta'; \widehat{\eta}) - \dot{\widetilde{R}}(\vartheta')\big)^\top (\vartheta_0 - \vartheta')\right| \;\leq\; \lambda_\varepsilon\, \Omega(\vartheta' - \vartheta_0) + \gamma_{\mathrm{c}}\, G\big(\tau(\vartheta' - \vartheta_0)\big) + \lambda_*. \tag{31}$$

**Lemma 9** (Uniform control of the criterion increment)**.** *Let $K$ and $d_\Psi$ be fixed, let $\Theta^{\mathrm{id}}$ be compact with $\Omega(\gamma) \leq G_1$ on it, and let the envelopes $S_i, R_i$ of* (6) *have $\sigma_S^2 := \mathbb{E}S_i^2 < \infty$ and $\sigma_R^2 := \mathbb{E}R_i^2 < \infty$ (implied by the sub-Weibull tails). Write the per-subject criterion increment relative to the truth $\theta_0$, at the* fitted *scores,*

$$D_i(\theta) := m_i(\theta; \widehat{\eta}_i) - m_i(\theta_0; \widehat{\eta}_i), \qquad \bar{D}_n(\theta) := \frac{1}{n} \sum_{i=1}^{n} \big\{ D_i(\theta) - \mathbb{E}[D_i(\theta) \mid \mathcal{F}_n, x_i] \big\}.$$

*Then there is an absolute constant $C$ such that*

$$\mathbb{E} \sup_{\theta \in \Theta^{\mathrm{id}}} |\bar{D}_n(\theta)| \;\leq\; C \Big\{ G_1 \sqrt{\frac{\log(2qK)}{n}} + D_\Psi\, \sigma_S \sqrt{\frac{K d_\Psi}{n}} \Big\}. \tag{32}$$

*Consequently, if*

$$\frac{\log q}{n} \longrightarrow 0, \tag{33}$$

*then* $\sup_{\theta \in \Theta^{\mathrm{id}}} |\bar{D}_n(\theta)| = O_p(\sqrt{\log q/n}) = o_p(1)$*, and*

$$\sup_{\theta \in \Theta^{\mathrm{id}}} \big| \mathcal{L}_n(\theta; \widehat{\eta}) - \widehat{R}(\theta) \big| = O_p\Big( \sqrt{\frac{\log q}{n}} \Big) = o_p(1), \tag{34}$$

*which is the form used in Lemma 11*(iii)*.*

*Proof.* We use (T1)–(T4) and the representation (24). Unlike Lemma 8, no concentration step is needed, because only $o_p(1)$ is required and it follows from (32) by Markov's inequality. Consequently no conditional moment bound on the envelopes and no bound on $M_n$ is used.

*Step 1: the increment is a fixed Lipschitz map of $v_i(\theta)$.* By (24), $D_i(\theta) = h_i(v_i(\theta))$ with

$$h_i(g, a) := \mathrm{LSE}(\beta_i + g) - \mathrm{LSE}(\beta_i + g + a) - \big\{ \mathrm{LSE}(\beta_i) - \mathrm{LSE}(\beta_i + a_i(\Psi_0)) \big\},$$

which, given the data, does not depend on $\theta$ and vanishes at $v_i(\theta_0) = (0, a_i(\Psi_0))$. By (23), the first term is 1-Lipschitz in $g$ and the second is 1-Lipschitz in $(g, a)$ jointly, both in $\|\cdot\|_\infty$; hence

$$|h_i(g, a) - h_i(g', a')| \leq 2\|g - g'\|_\infty + \|a - a'\|_\infty \leq \sqrt{5}\, \big\| (g, a) - (g', a') \big\|_2.$$

Thus all $h_i$ share the Lipschitz constant $L = \sqrt{5}$. This is the point at which the *increment*, rather than the criterion level $m_i(\theta)$, is essential: the level does not vanish at a common point of the class, whereas the increment vanishes at $\theta_0$, which is what the absolute-value form (22) of the contraction requires.

*Step 2: symmetrization and vector contraction.* Conditionally on $(\mathcal{F}_n, x_{1:n})$ the summands of $\bar{D}_n$ are independent, so (T1), then (22) with $L_i \equiv \sqrt{5}$ and reference tuple $(v_i(\theta_0))_i$, give

$$\mathbb{E}\Big[\sup_{\theta} |\bar{D}_n(\theta)| \,\Big|\, \mathcal{F}_n, x_{1:n}\Big] \leq \frac{4\sqrt{10}}{n} \Big\{ \mathbb{E} \sup_{\gamma} \sum_i \sum_{k=2}^{K} \epsilon_{ik}\, g_{ik}(\gamma) + \mathbb{E} \sup_{\Psi \in \Theta_\Psi} \sum_i \sum_{k=1}^{K} \epsilon'_{ik}\, a_{ik}(\Psi) \Big\}, \tag{35}$$

the expectations on the right being conditional on $(\mathcal{F}_n, x_{1:n})$.

*Step 3: the linear part.* With $W_{kj} := \sum_i \epsilon_{ik} \widehat{\eta}_{ij}$, Hölder and (25) give $\sum_{i,k} \epsilon_{ik} g_{ik}(\gamma) = \sum_{k,j} (\gamma_k - \gamma_{0,k})_j W_{kj} \leq 2G_1 \max_{k,j} |W_{kj}|$. Each $W_{kj}$ has variance proxy $\sum_i \widehat{\eta}_{ij}^2 = n$, *exactly*, by (3), so (T3) over the $q(K-1)$ pairs $(k, j)$ gives

$$\mathbb{E}_\epsilon \max_{k,j} \Big| \frac{1}{n} \sum_{i=1}^{n} \epsilon_{ik} \widehat{\eta}_{ij} \Big| \;\leq\; \sqrt{\frac{2 \log\{2q(K-1)\}}{n}}, \tag{36}$$

and hence $\mathbb{E} \sup_\gamma \sum_{i,k} \epsilon_{ik} g_{ik}(\gamma) \leq 2G_1 \sqrt{2n \log(2qK)}$. The supremum of a linear form over an $\ell_1$ ball is attained at a vertex, which is why the ambient dimension enters only through $\log q$.

*Step 4: the outcome part.* As in Step 4 of Lemma 8, but with unit weights: with $X_\Psi := \sum_{i,k} \epsilon'_{ik} a_{ik}(\Psi)$ the increments are sub-Gaussian with proxy

$$\rho(\Psi, \Psi')^2 := K \Big( \sum_i S_i^2 \Big) \|\Psi - \Psi'\|_2^2,$$

and (T4) with $N(\varepsilon, \Theta_\Psi, \|\cdot\|_2) \leq (3D_\Psi/\varepsilon)^{d_\Psi}$ gives

$$\mathbb{E} \sup_{\Psi} \sum_{i,k} \epsilon'_{ik} a_{ik}(\Psi) = \mathbb{E} \sup_{\Psi} (X_\Psi - X_{\Psi_0}) \leq 2C_D \sqrt{K d_\Psi}\, D_\Psi \Big( \sum_i S_i^2 \Big)^{1/2}.$$

*Step 5: unconditional bound.* Insert Steps 3 and 4 into (35) and take expectations over $(\mathcal{F}_n, x_{1:n}, y_{1:n})$. By Jensen and the i.i.d. assumption, $\mathbb{E}(\sum_i S_i^2)^{1/2} \leq \sqrt{n}\, \sigma_S$, so

$$\mathbb{E} \sup_{\theta} |\bar{D}_n(\theta)| \leq \frac{4\sqrt{10}}{n} \Big\{ 2G_1 \sqrt{2n \log(2qK)} + 2C_D \sqrt{K d_\Psi}\, D_\Psi\, \sigma_S \sqrt{n} \Big\},$$

which is (32). Markov's inequality gives $\sup_\theta |\bar{D}_n(\theta)| = O_p(\sqrt{\log q/n})$, since $n^{-1/2} \leq \sqrt{\log q/n}$ for $q \geq 3$, and this is $o_p(1)$ under (33).

*Step 6: from the increment to the criterion.* Since $D_i(\theta) = m_i(\theta; \widehat{\eta}_i) - m_i(\theta_0; \widehat{\eta}_i)$ and $\widehat{R}(\theta) = \frac{1}{n} \sum_i \mathbb{E}[m_i(\theta; \widehat{\eta}_i) \mid \mathcal{F}_n, x_i]$ by (4),

$$\mathcal{L}_n(\theta; \widehat{\eta}) - \widehat{R}(\theta) = \bar{D}_n(\theta) + \big\{ \mathcal{L}_n(\theta_0; \widehat{\eta}) - \widehat{R}(\theta_0) \big\}.$$

The second term is $\frac{1}{n} \sum_i \{ m_i(\theta_0) - \mathbb{E}[m_i(\theta_0) \mid \mathcal{F}_n, x_i] \}$, an average of conditionally independent mean-zero terms. By (24) and (23), $|m_i(\theta_0)| \leq \|a_i(\Psi_0)\|_\infty \leq R_i$, so its variance is at most $\sigma_R^2/n$ and Chebyshev's inequality makes it $O_p(n^{-1/2})$. Combining with Step 5 gives (34). $\square$

**Lemma 10** (Uniform bound for the outcome block of the score)**.** *Let $K$ and $d_\Psi$ be fixed, let $\Theta^{\mathrm{id}}$ be compact with $\Omega(\gamma) \leq G_1$ on it and $\Theta_\Psi$ convex with diameter $D_\Psi$, let the envelopes of* (B3) *satisfy $\mathbb{E}S_i^8 < \infty$ and $\mathbb{E}H_i^4 < \infty$, and suppose $\mu_{4,n} = O_p(1)$ and $\log q = o(n)$. Then*

$$\Xi_n := \sup_{\theta \in \Theta^{\mathrm{id}}} \big\| \nabla_\Psi \mathcal{L}_n(\theta; \widehat{\eta}) - \nabla_\Psi \widehat{R}(\theta) \big\|_2 \;=\; O_p\Big( \sqrt{\frac{\log q}{n}} \Big). \tag{37}$$

*Proof.* We use (T1)–(T3) and (24). Unlike Lemma 8, only a fixed number $d_\Psi$ of coordinates is involved, so no union bound over $q$ coordinates and no concentration step is needed; this is why the conditional envelope bound (26) is not required here.

*Step 0: coordinates.* Since $\partial m_i/\partial \psi_k = -\pi_{ik}\nabla f_{ik}/p_i = -\tau_{ik}s_{ik}(\psi_k)$, the coordinate $c = (k, l)$ of the outcome score deviation is

$$U_c(\theta) := -\frac{1}{n}\sum_{i=1}^{n}\bigl\{w_{ic}(\theta) - \mathbb{E}[w_{ic}(\theta) \mid \mathcal{F}_n, x_i]\bigr\}, \qquad w_{ic}(\theta) := \tau_{ik}(\theta; \widehat{\eta}_i)\, s_{ik,l}(\psi_k),$$

where differentiation under the conditional expectation defining $\widehat{R}$ is justified by dominated convergence with the envelope $|w_{ic}| \leq S_i$. As $\Xi_n \leq \sqrt{d_\Psi}\max_c \sup_\theta |U_c(\theta)|$ and $d_\Psi$ is fixed, it suffices to fix $c = (k, l)$ and show $\sup_\theta |U_c(\theta)| = O_p(\sqrt{\log q/n})$. We write $\sup_\theta |U_c(\theta)| \leq |U_c(\theta_0)| + \sup_\theta |U_c(\theta) - U_c(\theta_0)|$.

*Step 1: the point $\theta_0$.* The summands of $U_c(\theta_0)$ are conditionally independent and mean zero, with second moments at most $\mathbb{E}S_i^2$, so Chebyshev's inequality gives $U_c(\theta_0) = O_p(n^{-1/2})$.

*Step 2: the increment is a fixed Lipschitz map.* Include $\Psi$ itself, rather than $a_i(\Psi)$, in the contracted vector: put $u_i(\theta) := (g_i(\gamma), \Psi) \in \mathbb{R}^{K-1} \times \mathbb{R}^{d_\Psi}$. By (24), $w_{ic}(\theta) - w_{ic}(\theta_0) = h_i(u_i(\theta))$ with

$$h_i(g, \Psi) := \mathrm{sm}_k\bigl(\beta_i + g + a_i(\Psi)\bigr)\, s_{ik,l}(\psi_k) - \mathrm{sm}_k\bigl(\beta_i + a_i(\Psi_0)\bigr)\, s_{ik,l}(\psi_{0,k}),$$

which, given the data, does not depend on $\theta$ and vanishes at $u_i(\theta_0) = (0, \Psi_0)$. For $\Psi, \Psi' \in \Theta_\Psi$, writing $\tau = \mathrm{sm}_k(\beta_i + g + a_i(\Psi))$ and $\tau'$ likewise,

$$|h_i(g, \Psi) - h_i(g', \Psi')| \leq |\tau - \tau'|\,|s_{ik,l}(\psi_k)| + |\tau'|\,|s_{ik,l}(\psi_k) - s_{ik,l}(\psi_k')|.$$

By (23) and the Lipschitz property of $a_i$, $|\tau - \tau'| \leq 2\|g - g'\|_\infty + 2\|a_i(\Psi) - a_i(\Psi')\|_\infty \leq 2\|g - g'\|_2 + 2S_i\|\Psi - \Psi'\|_2$; moreover $|s_{ik,l}| \leq S_i$, $|\tau'| \leq 1$, and $|s_{ik,l}(\psi_k) - s_{ik,l}(\psi_k')| \leq H_i\|\Psi - \Psi'\|_2$ by the mean value theorem on the convex $\Theta_\Psi$. Hence

$$|h_i(g, \Psi) - h_i(g', \Psi')| \leq 2S_i\|g - g'\|_2 + (2S_i^2 + H_i)\|\Psi - \Psi'\|_2 \leq L_i\,\bigl\|(g, \Psi) - (g', \Psi')\bigr\|_2,$$

with $L_i := 2S_i + 2S_i^2 + H_i$. Note that $\mathbb{E}L_i^4 \lesssim \mathbb{E}S_i^4 + \mathbb{E}S_i^8 + \mathbb{E}H_i^4 < \infty$.

*Step 3: symmetrization and contraction.* By (T1) and (22) with the $i$-dependent constants $L_i$, applied for fixed data,

$$\begin{aligned}
\mathbb{E}\Bigl[\sup_\theta |U_c(\theta) - U_c(\theta_0)| \Bigm| \mathcal{F}_n, x_{1:n}\Bigr] \leq \frac{4\sqrt{2}}{n}\,\mathbb{E}\Bigl[\, &\mathbb{E}_\epsilon \sup_\gamma \sum_i \sum_{k'=2}^{K} \epsilon_{ik'} L_i g_{ik'}(\gamma) \\
&+ \mathbb{E}_{\epsilon'} \sup_{\Psi \in \Theta_\Psi} \sum_i \sum_{c'=1}^{d_\Psi} \epsilon'_{ic'} L_i (\Psi_{c'} - \Psi_{0,c'}) \Bigm| \mathcal{F}_n, x_{1:n}\Bigr],
\end{aligned}$$

where centring the second supremum at $\Psi_0$ is free because $\sum_{i,c'} \epsilon'_{ic'} L_i \Psi_{0,c'}$ has mean zero and does not depend on $\Psi$.

*Step 4: the two suprema for fixed data.* For the linear part, as in Step 3 of Lemma 8, Hölder and (25) bound it by $2G_1\mathbb{E}_\epsilon \max_{k',j'} |\sum_i \epsilon_{ik'} L_i \widehat{\eta}_{ij'}|$, and each of these Rademacher sums has variance proxy $\sum_i L_i^2 \widehat{\eta}_{ij'}^2 \leq (\sum_i L_i^4)^{1/2}(n\mu_{4,n})^{1/2}$ by Cauchy–Schwarz; by (T3),

$$\mathbb{E}_\epsilon \sup_\gamma \sum_{i,k'} \epsilon_{ik'} L_i g_{ik'}(\gamma) \leq 2G_1\sqrt{2\log(2qK)}\;(n\mu_{4,n})^{1/4}\Bigl(\sum_i L_i^4\Bigr)^{1/4}.$$

The $\Psi$-part is *linear* in $\Psi$, so no chaining is needed: by Cauchy–Schwarz and $\|\Psi - \Psi_0\|_2 \leq D_\Psi$,

$$\mathbb{E}_{\epsilon'} \sup_{\Psi} \sum_{c'} (\Psi_{c'} - \Psi_{0,c'}) \sum_i \epsilon'_{ic'} L_i \leq D_\Psi \, \mathbb{E}_{\epsilon'} \left\| \left( \sum_i \epsilon'_{ic'} L_i \right)_{c'} \right\|_2 \leq D_\Psi \sqrt{d_\Psi} \left( \sum_i L_i^2 \right)^{1/2}.$$

*Step 5: conditioning on a bounded fourth-moment event and taking expectations.* Fix $M \geq 1$ and let $E_M := \{\mu_{4,n} \leq M\}$, which is $\mathcal{F}_n$-measurable. Combining Steps 3 and 4, multiplying by $\mathbf{1}_{E_M}$, taking unconditional expectations, and using Jensen's inequality with the i.i.d. assumption, $\mathbb{E}(\sum_i L_i^4)^{1/4} \leq n^{1/4}\ell_4$ and $\mathbb{E}(\sum_i L_i^2)^{1/2} \leq n^{1/2}\ell_2$, where $\ell_p := (\mathbb{E}L_1^p)^{1/p}$:

$$\mathbb{E}\left[ \mathbf{1}_{E_M} \sup_\theta |U_c(\theta) - U_c(\theta_0)| \right] \leq C \left\{ G_1 M^{1/4} \ell_4 \sqrt{\frac{\log(2qK)}{n}} + D_\Psi \ell_2 \sqrt{\frac{d_\Psi}{n}} \right\}$$

for an absolute constant $C$. Given $\varepsilon > 0$, choose $M$ with $\Pr(E_M^c) < \varepsilon/2$, possible since $\mu_{4,n} = O_p(1)$; Markov's inequality on $E_M$ then gives $\sup_\theta |U_c(\theta) - U_c(\theta_0)| = O_p(\sqrt{\log q/n})$. With Step 1 and Step 0 this proves (37). $\square$

**Verification of Condition** (31)**.** Split $\dot{\mathcal{L}}_n - \dot{\widetilde{R}} = (\dot{\mathcal{L}}_n - \dot{\widehat{R}}) + (\dot{\widehat{R}} - \dot{\widetilde{R}})$. For the empirical part, applying (20) and the conditional tail bound (27) with failure probability $q^{-1}$ (recall $q$ grows of order $n$), we obtain for a sufficiently large fixed $C_\varepsilon$

$$\Pr\left\{ \Lambda_n := \sup_{\theta \in \Theta^{\mathrm{id}}} \max_{j,k} |T_{jk}(\theta)| \leq C_\varepsilon \sqrt{\frac{(1 + \mu_{4,n}) \log(2qK)}{n}} \right\} \longrightarrow 1.$$

Under **(B7)**, this level is $O_p(\sqrt{\log q/n})$; the high-probability bound above does not require a fixed deterministic upper bound for $\mu_{4,n}$. Lemma 10 gives $\Xi_n := \sup_{\theta \in \Theta^{\mathrm{id}}} \|\nabla_\Psi \mathcal{L}_n(\theta) - \nabla_\Psi \widehat{R}(\theta)\|_2 = O_p(\sqrt{\log q/n})$. For the gap, Lemma 6 gives, on $\{d_n \leq \bar{d}_n\}$ and uniformly in $\theta$, $\|\nabla_\gamma(\widehat{R} - \widetilde{R})(\theta)\|_\infty \leq 2\bar{d}_n$ and $\|\nabla_\Psi(\widehat{R} - \widetilde{R})(\theta)\|_2 \leq 2KM_S\bar{d}_n$. Set

$$\lambda_\varepsilon := C_\varepsilon \sqrt{\frac{(1 + \mu_{4,n}) \log(2qK)}{n}} + 2\bar{d}_n, \qquad \Xi'_n := \Xi_n + 2KM_S\bar{d}_n,$$

and, for any fixed $\gamma_{\mathrm{c}} \in (0, 1)$, the nonnegative random remainder $\lambda_* := \Xi_n'^2/(2\gamma_{\mathrm{c}}c_0) = O_p\{(\log q/n + \bar{d}_n^2)/c_0\}$. On the high-probability events for the $\gamma$ bounds and (15), Hölder's inequality bounds the $\gamma$ block of the score deviation by $\lambda_\varepsilon \Omega(\vartheta' - \vartheta_0)$. For the unpenalized block, Young's inequality gives, uniformly on $\mathcal{N}$,

$$\Xi'_n \|\Psi' - \Psi_0\|_2 \leq \Xi'_n \tau(\vartheta' - \vartheta_0)/\sqrt{c_0} \leq \gamma_{\mathrm{c}} G(\tau(\vartheta' - \vartheta_0)) + \lambda_*.$$

Thus Condition (31) holds simultaneously for all $\vartheta' \in \mathcal{N}$ with probability tending to one. The random $\lambda_*$ is permitted because the subsequent oracle argument is pathwise; only its $O_p$ rate is used. The first-stage error enters only through the terms $2\bar{d}_n$ and $2KM_S\bar{d}_n$ supplied by Lemma 6.

#### The global minimizer and auxiliary bounds

**Lemma 11** (The global penalized minimizer lies in the neighbourhood)**.** *Let $\widehat{\theta}$ be the penalized minimizer* (5)*. Suppose that:*

(i) *the label-identified parameter space $\Theta^{\mathrm{id}}$ is compact, with $\Omega(\gamma) \leq G_1$ on it;*

(ii) (plug-in separation) *for some convex neighborhood $\mathcal{N}$ of $\theta_0$,*

$$\inf_{\theta \in \Theta^{\mathrm{id}} \setminus \mathcal{N}} \left\{ \widehat{R}(\theta) - \widehat{R}(\theta_0) \right\} \ \geq \ c_{\mathrm{sep}} > 0$$

*with probability tending to one;*

(iii) *the conditions of Lemma 9 hold — in particular the growth condition* (33), $\log q = o(n)$ *— so that*

$$\sup_{\theta \in \Theta^{\mathrm{id}}} \left| \mathcal{L}_n(\theta; \widehat{\eta}) - \widehat{R}(\theta) \right| = o_p(1);$$

(iv) $\lambda_n G_1 = o_p(1)$.

*Then $\widehat{\theta} \in \mathcal{N}$ with probability tending to one.*

*Proof.* Write $\widehat{\Phi}(\theta) := \mathcal{L}_n(\theta; \widehat{\eta}) - \mathcal{L}_n(\theta_0; \widehat{\eta})$ and $\Phi(\theta) := \widehat{R}(\theta) - \widehat{R}(\theta_0)$. By (iii),

$$\sup_{\theta \in \Theta^{\mathrm{id}}} \left| \widehat{\Phi}(\theta) - \Phi(\theta) \right| \ \leq \ 2 \sup_{\theta \in \Theta^{\mathrm{id}}} \left| \mathcal{L}_n(\theta; \widehat{\eta}) - \widehat{R}(\theta) \right| = o_p(1). \tag{38}$$

No comparison between $\mathcal{L}_n(\cdot; \widehat{\eta})$ and $\mathcal{L}_n(\cdot; \eta)$ is made here. The full score discrepancy has

$$\frac{1}{n} \sum_i \|\widehat{\eta}_i - (\eta_i, 0)\|_2^2 \ \geq \ \frac{1}{n} \sum_i \|\widehat{\eta}_{i, \mathcal{S}_0^c}\|_2^2 \ = \ q - q_0$$

by (3). Thus Theorem 1, which bounds only the leading block, cannot justify replacing the fitted scores by true scores throughout the likelihood; centring at $\widehat{R}$ avoids that comparison.

By the penalty bound

$$\lambda_n \Omega(\gamma_0) \ \leq \ \lambda_n G_1 = o_p(1) \tag{39}$$

from (i) and (iv), optimality of $\widehat{\theta}$ in (5) together with $\Omega(\widehat{\gamma}) \geq 0$ gives

$$\widehat{\Phi}(\widehat{\theta}) \ \leq \ \lambda_n \Omega(\gamma_0) - \lambda_n \Omega(\widehat{\gamma}) \ \leq \ \lambda_n G_1 = o_p(1).$$

Hence, by (38),

$$\Phi(\widehat{\theta}) \ \leq \ \widehat{\Phi}(\widehat{\theta}) + \sup_{\theta} |\widehat{\Phi} - \Phi| \ = \ o_p(1).$$

On the event where this quantity is $< c_{\mathrm{sep}}$ — which holds with probability tending to one — assumption (ii) forces $\widehat{\theta} \in \mathcal{N}$. $\square$

**Remark 7** (Why the global minimizer enters the neighbourhood)**.** *The separation of the fitted-score risk $\widehat{R}$ derived from **(B4)(a)**, **(B5)** and **(B8)**, the uniform criterion bound in Lemma 9, and $\lambda_n G_1 = o_p(1)$ together show that the global penalized minimizer lies in $\mathcal{N}$ with probability tending to one. The uniform criterion bound requires $\log q = o(n)$* (33)*, in place of the $q \log n = o(n)$ that a net-based bound over $\Theta^{\mathrm{id}}$ would require and the $q^2 \log n / n \to 0$ of a level-based bound. Two features remove the ambient dimension. First, controlling the criterion* increment *$D_i(\theta) = m_i(\theta) - m_i(\theta_0)$ rather than the level $m_i(\theta)$ makes the object a Lipschitz function of the $K - 1$ linear predictors $(\widehat{\eta}_i^\top \Delta_k)_k$ vanishing at $\theta_0$. Second, the parameter set is an $\ell_1$ ball and the fitted scores have unit column norms* (3)*, so after contraction the complexity is the $\ell_\infty$ norm of a Rademacher average, $\sqrt{2 \log(2q(K-1))/n}$ by* (36)*; the ambient dimension survives only inside that logarithm. Thus the uniform criterion step requires only $\log q = o(n)$; this condition follows from $(s_\gamma + 1) \log q = o(n)$. The complete Theorem 2 has a narrower regime: **(B7)** requires $q \asymp n$, and the sufficient full-rank condition **(B4)(b)** requires $q \leq |I_n| \leq n$.*

**Lemma 12** (Softmax Lipschitz bounds)**.** *For $u \in \mathbb{R}^q$, coefficients $\gamma = [0, \gamma_2, \ldots, \gamma_K]$ and intercepts $a = (a_1, \ldots, a_K) \in \mathbb{R}^K$, define*

$$s_k(u; \gamma, a) := \frac{\exp(u^\top \gamma_k + a_k)}{\sum_{r=1}^K \exp(u^\top \gamma_r + a_r)}.$$

*Then for all $u, v \in \mathbb{R}^q$, all $\gamma, \gamma'$, all finite $a, a'$ and every $k$,*

$$|s_k(u; \gamma, a) - s_k(v; \gamma, a)| \le 2 \max_r \|\gamma_r\|_2 \, \|u - v\|_2 \ \wedge \ 2 \max_r \|\gamma_r\|_1 \, \|u - v\|_\infty, \tag{40}$$

$$|s_k(u; \gamma, a) - s_k(u; \gamma', a)| \le 2\|u\|_\infty \, \Omega(\gamma - \gamma'), \tag{41}$$

$$|s_k(u; \gamma, a) - s_k(u; \gamma, a')| \le 2 \max_r |a_r - a'_r|. \tag{42}$$

*The bounds are uniform in the remaining arguments and do not depend on $K$.*

*Proof.* Write $s_r := s_r(u; \gamma, a)$, so $s_r \ge 0$ and $\sum_r s_r = 1$. Differentiating,

$$\nabla_u s_k = s_k \Big\{ \gamma_k - \sum_r s_r \gamma_r \Big\}, \qquad \frac{\partial s_k}{\partial a_r} = s_k \big( \mathbf{1}\{r = k\} - s_r \big), \qquad \frac{\partial s_k}{\partial \gamma_r} = s_k \big( \mathbf{1}\{r = k\} - s_r \big) u.$$

For (40), $\sum_r s_r = 1$ gives $\|\gamma_k - \sum_r s_r \gamma_r\| \le \|\gamma_k\| + \max_r \|\gamma_r\| \le 2 \max_r \|\gamma_r\|$ in any norm, and $s_k \le 1$; the $\ell_2$ bound follows by Cauchy–Schwarz along the segment $[u, v]$ and the $\ell_\infty$ bound by Hölder, in both cases via the mean value theorem. For (41), the derivative in the direction $b = \gamma - \gamma'$ is $s_k\{u^\top b_k - \sum_r s_r \, u^\top b_r\}$, bounded in absolute value by $2 \max_r |u^\top b_r| \le 2\|u\|_\infty \max_r \|b_r\|_1 \le 2\|u\|_\infty \Omega(b)$. For (42), the derivative in the direction $d = a - a'$ is $s_k\{d_k - \sum_r s_r d_r\}$, bounded by $2 \max_r |d_r|$. □

#### Oracle inequality and convergence rate

Assume **(B1)–(B6)** and **(B7)–(B8)**. In particular, Theorem 1 supplies $r_n = o_p(1)$ for the leading $q_0$ standardized scores of the rank-$q$ fit, while **(B8)** supplies the deterministic high-probability envelope for the predictor error $d_n$. The margin, restricted-eigenvalue and $\Psi$-identifiability conditions (for $\widetilde{R}$) and the separation condition (for $\widehat{R}$) all concern the complete $q$-coordinate likelihood. By Lemma 11, $\widehat{\vartheta} \in \mathcal{N}$ with probability tending to one. Choose $\delta \in (0, 1)$ as in **(B8)** and $C_\lambda$ large enough that, on the high-probability event $\{d_n \le \bar{d}_n\}$ and the event verifying (31),

$$\lambda_n \ \ge \ 2\lambda_\varepsilon, \qquad \lambda_n = O_p\left( \sqrt{\frac{\log(2qK)}{n}} + \bar{d}_n \right). \tag{43}$$

**Theorem 2.** *Let $\widehat{\vartheta} = (\widehat{\gamma}, \widehat{\Psi})$ be the penalized minimizer* (5)*, and suppose $\widehat{\vartheta} \in \mathcal{N}$ with probability tending to one (Lemma 11). Under Conditions* (13)*,* (14) *and* (31)*, with the oracle at the sparse truth $\vartheta_0 = (\gamma_0, \Psi_0)$ (so $S^\star = \operatorname{supp}(\gamma_0)$, $s_\gamma = |S^\star|$, $\Omega(\vartheta_{0, S^{\star c}}) = 0$), and with $\lambda_n > 2\lambda_\varepsilon$, $0 < \delta < 1$, $\underline{\lambda} = \lambda_n - \lambda_\varepsilon$, $\overline{\lambda} = \lambda_n + \lambda_\varepsilon + \delta \underline{\lambda}$, $L = \overline{\lambda} / ((1 - \delta) \underline{\lambda})$: on the event of Condition* (31)*,*

$$\delta \underline{\lambda} \, \Omega(\widehat{\vartheta} - \vartheta_0) + \widetilde{R}(\widehat{\vartheta}) - \widetilde{R}(\vartheta_0) \ \le \ \frac{1}{1 - \gamma_{\mathrm{c}}} \cdot \frac{\overline{\lambda}^2 s_\gamma}{2c_0} + \lambda_*. \tag{44}$$

*Consequently, under the tuning* (43) *and Condition* (15)*,*

$$\|\widehat{\gamma} - \gamma_0\|_2^2 + \|\widehat{\Psi} - \Psi_0\|_2^2 \ = \ O_p\left( \frac{s_\gamma + 1}{c_0^2} \, \lambda_n^2 \right) \ = \ O_p\left( \frac{s_\gamma + 1}{c_0^2} \left\{ \frac{\log(2qK)}{n} + \bar{d}_n^2 \right\} \right), \tag{45}$$

*and $\Omega(\widehat{\gamma} - \gamma_0) = O_p((s_\gamma + 1)\lambda_n / (\delta c_0))$.*

*Proof.* We give the two-case proof directly, with the unpenalized outcome parameters retained throughout. Both $\widehat{\vartheta}$ and $\vartheta := \vartheta_0$ lie in $\mathcal{N}$ w.p. $\to 1$ (Lemma 11), so the remainder $\mathrm{Rem} := \widetilde{R}(\vartheta) - \widetilde{R}(\widehat{\vartheta}) - \dot{\widetilde{R}}(\widehat{\vartheta})^\top(\vartheta - \widehat{\vartheta}) \geq 0$ (Condition 13), and

$$\widetilde{R}(\widehat{\vartheta}) - \widetilde{R}(\vartheta) + \mathrm{Rem} = -\dot{\widetilde{R}}(\widehat{\vartheta})^\top(\vartheta - \widehat{\vartheta}). \tag{46}$$

*Case 1:* $\dot{\widetilde{R}}(\widehat{\vartheta})^\top(\vartheta - \widehat{\vartheta}) \geq \delta\underline{\lambda}\Omega(\widehat{\vartheta} - \vartheta) - \lambda_* - \gamma_{\mathrm{c}} G(\tau(\widehat{\vartheta} - \vartheta))$. Substituting into (46) with $\mathrm{Rem} \geq 0$, $\gamma_{\mathrm{c}} < 1$, $G(\tau(\cdot)) \leq \mathrm{Rem}$ gives $\delta\underline{\lambda}\Omega(\widehat{\vartheta} - \vartheta) + \widetilde{R}(\widehat{\vartheta}) \leq \widetilde{R}(\vartheta) + \lambda_*$, i.e. (44).

*Case 2:* the reverse holds. By (19), $0 \leq \dot{\mathcal{L}}_n(\widehat{\vartheta}; \widehat{\eta})^\top(\vartheta - \widehat{\vartheta}) + \lambda_n\Omega(\vartheta) - \lambda_n\Omega(\widehat{\vartheta})$; adding and subtracting $\dot{\widetilde{R}}(\widehat{\vartheta})$ and applying Condition 31,

$$-\dot{\widetilde{R}}(\widehat{\vartheta})^\top(\vartheta - \widehat{\vartheta}) + \delta\underline{\lambda}\Omega(\widehat{\vartheta} - \vartheta) \leq \lambda_\varepsilon\Omega(\widehat{\vartheta} - \vartheta) + \lambda_n\Omega(\vartheta) - \lambda_n\Omega(\widehat{\vartheta}) + \lambda_* + \gamma_{\mathrm{c}} G(\tau(\widehat{\vartheta} - \vartheta)) + \delta\underline{\lambda}\Omega(\widehat{\vartheta} - \vartheta).$$

Decompose along $S = S^\star$; with $\Omega(\vartheta_{0,S^c}) = 0$ and the triangle property, the right side is at most $(\lambda_\varepsilon + \lambda_n + \delta\underline{\lambda})\Omega(\widehat{\gamma}_S - \gamma_{0,S}) - (1 - \delta)\underline{\lambda}\,\Omega(\widehat{\gamma}_{S^c}) + \lambda_* + \gamma_{\mathrm{c}} G(\tau(\widehat{\vartheta} - \vartheta))$. Using the Case-2 hypothesis to cancel $\lambda_* + \gamma_{\mathrm{c}} G(\tau(\cdot))$,

$$(1 - \delta)\underline{\lambda}\,\Omega(\widehat{\gamma}_{S^c}) \leq \overline{\lambda}\,\Omega(\widehat{\gamma}_S - \gamma_{0,S}), \tag{47}$$

so the error lies in the cone with stretching $L$. Under (43), $\underline{\lambda} \geq \lambda_n/2$ and $\overline{\lambda} \leq (\tfrac{3}{2} + \delta)\lambda_n$, so $L \leq (3 + 2\delta)/(1 - \delta) = \bar{L}$ and $\widehat{\vartheta} - \vartheta \in \mathcal{C}_{\bar{L}}$; Lemma 5 then gives

$$\Omega(\widehat{\gamma}_S - \gamma_{0,S}) \leq \tau(\widehat{\vartheta} - \vartheta)\sqrt{s_\gamma/c_0}. \tag{48}$$

Returning to the pre-cancellation inequality, inserting (48) and (46), and applying Fenchel $uv \leq G(u) + H(v)$ with $u = \tau(\widehat{\vartheta} - \vartheta)$, $v = \overline{\lambda}\sqrt{s_\gamma/c_0}/(1 - \gamma_{\mathrm{c}})$,

$$\begin{aligned}
\bigl(\widetilde{R}(\widehat{\vartheta}) - \widetilde{R}(\vartheta) + \mathrm{Rem}\bigr) + \delta\underline{\lambda}\Omega(\widehat{\vartheta} - \vartheta) &\leq (1 - \gamma_{\mathrm{c}})H\Bigl(\tfrac{\overline{\lambda}\sqrt{s_\gamma/c_0}}{1-\gamma_{\mathrm{c}}}\Bigr) + (1 - \gamma_{\mathrm{c}})G(\tau(\widehat{\vartheta} - \vartheta)) \\
&\quad + \lambda_* + \gamma_{\mathrm{c}} G(\tau(\widehat{\vartheta} - \vartheta)) = (1 - \gamma_{\mathrm{c}})H\Bigl(\tfrac{\overline{\lambda}\sqrt{s_\gamma/c_0}}{1-\gamma_{\mathrm{c}}}\Bigr) + \mathrm{Rem} + \lambda_*,
\end{aligned}$$

using $G(\tau(\cdot)) \leq \mathrm{Rem}$. Cancelling $\mathrm{Rem}$,

$$\delta\underline{\lambda}\Omega(\widehat{\vartheta} - \vartheta) + \widetilde{R}(\widehat{\vartheta}) - \widetilde{R}(\vartheta) \leq \frac{1}{1 - \gamma_{\mathrm{c}}}\frac{\overline{\lambda}^2 s_\gamma}{2c_0} + \lambda_*,$$

which is (44).

*Rates.* Assume the tuning (43), so that $\underline{\lambda} \geq \lambda_n/2$ and $\overline{\lambda} \leq (\tfrac{3}{2} + \delta)\lambda_n$. By Lemma 6, $\nabla\widetilde{R}(\vartheta_0) = 0$, so Condition (13) at $(\vartheta_1, \vartheta_2) = (\widehat{\vartheta}, \vartheta_0)$ gives, with $b := \widehat{\vartheta} - \vartheta_0$,

$$\widetilde{R}(\widehat{\vartheta}) - \widetilde{R}(\vartheta_0) \;\geq\; \tfrac{1}{2}\tau(b)^2. \tag{49}$$

No first-stage bias term appears here: it has been absorbed into $\lambda_\varepsilon$ and $\lambda_*$ through Condition (31). Inserting (49) into (44),

$$\delta\underline{\lambda}\,\Omega(b) + \tfrac{1}{2}\tau(b)^2 \;\leq\; B_n := \frac{1}{1 - \gamma_{\mathrm{c}}}\frac{\overline{\lambda}^2 s_\gamma}{2c_0} + \lambda_*. \tag{50}$$

Since $\lambda_* = O_p\{(\log q/n + \bar{d}_n^2)/c_0\} = O_p(\lambda_n^2/c_0)$ (see the verification of Condition (31)), we have $B_n = O_p((s_\gamma + 1)\lambda_n^2/c_0)$.

*$\Psi$-block.* By (15) and (50), $\|\widehat{\Psi} - \Psi_0\|_2^2 \leq \tau(b)^2/c_0 \leq 2B_n/c_0$; no cone condition is needed.

*$\gamma$-block.* In Case 2, $b \in \mathcal{C}_{\bar{L}}$, so (14) gives $\|\widehat{\gamma} - \gamma_0\|_2^2 \leq \tau(b)^2/c_0 \leq 2B_n/c_0$. In Case 1 the cone is not available, but Case 1 gives directly $\delta\underline{\lambda}\,\Omega(b) + \widetilde{R}(\widehat{\vartheta}) - \widetilde{R}(\vartheta_0) \leq \lambda_*$, which with (49) yields $\Omega(b) \leq \lambda_*/(\delta\underline{\lambda}) \leq 2\lambda_*/(\delta\lambda_n) = O_p(\lambda_n/(\delta c_0))$, and $\|\widehat{\gamma} - \gamma_0\|_2 \leq \Omega(b)$. In both cases $\|\widehat{\gamma} - \gamma_0\|_2^2 = O_p((s_\gamma + 1)\lambda_n^2/c_0^2)$ for fixed $\delta$, which with the $\Psi$-block gives (45). Finally (50) gives $\Omega(b) \leq B_n/(\delta\underline{\lambda}) \leq 2B_n/(\delta\lambda_n) = O_p((s_\gamma + 1)\lambda_n/(\delta c_0))$. $\square$

**Remark 8** (Stationary points and the EM algorithm)**.** *The proof of Theorem 2 uses $\widehat{\vartheta}$ only through* (19) *and $\widehat{\vartheta} \in \mathcal{N}$. Its conclusions therefore hold for any stationary point of $\mathcal{L}_n(\cdot; \widehat{\eta}) + \lambda_n\Omega(\cdot)$ that lies in $\mathcal{N}$ with probability tending to one. Every fixed point of the EM algorithm of Section 2.4 of the main text that lies in the interior of $\Theta^{\mathrm{id}}$ is such a stationary point, with $\lambda = n\lambda_n$: at a fixed point each M-step block is optimal for the penalized expected complete-data criterion, whose gradient at that point equals the gradient of the observed-data log-likelihood. Lemma 11 is needed only to place the global minimizer in $\mathcal{N}$.*

### S3. Data Generating Models for Simulation Studies

All three scenarios share the multi-view factor model, the subtype-membership link and the clinical outcome model described below. They differ in the latent dimension, the singular-value spectrum of the population loading matrix, and whether the sparse subtype mechanism is specified in the raw latent factors (Scenarios 1 and 2) or directly in the population SVD basis (Scenario 3). Table S1 summarizes the differences.

Table S1: Summary of the three data-generating scenarios. In every scenario $p_1 = 1000$, $p_2 = 800$, $K = 3$, the omics noise variance is $0.01$, and the clinical outcome model is identical.

| | Scenario 1 | Scenario 2 | Scenario 3 |
|---|---|---|---|
| Latent dimension $q_0$ | 29 | 29 | 80 |
| Shared / view-1 / view-2 factors | 3 / 13 / 13 | 3 / 13 / 13 | 20 / 30 / 30 |
| Sparse coefficients specified in | raw factors | raw factors | SVD basis |
| Sparsity of $\gamma_k$ in SVD basis | approximate | approximate | exact |
| Dominant SVD factors | $\{1, \ldots, 5\}$ | $\{1, 2, 6, 10, 14\}$ | $\{1, \ldots, 8\}$ |
| Nonzero SVD coefficients | all 29 | all 29 | 20 |
| Coefficient energy in dominant set, $C(\cdot)$ | $\geq 0.95$ | $\geq 0.95$ | $0.97$ |
| Acceptance rule for $\Lambda_0$ | $C(\mathcal{A}_1) \geq 0.95$ | $C(\mathcal{A}_2) \geq 0.95$ | $d_8/d_9 \geq 2.5$ |

#### Common structure

**Omics model.** There are two omics views with $p_1 = 1000$ and $p_2 = 800$ features, $p = p_1 + p_2 = 1800$, and $K = 3$ subtypes. For subject $i = 1, \ldots, n$, the raw latent factors are $\nu_i \sim N(0, I_{q_0})$, independently across subjects, and the stacked omics vector is

$$X_i = \Lambda_0\nu_i + \varepsilon_i, \qquad \varepsilon_i \sim N(0, 0.1^2 I_p),$$

so that $\Phi_0 = 0.01\, I_p$. A *shared* factor loads on both views. A *view-specific* factor loads on one view only, and its column of $\Lambda_0$ is zero in the rows of the other view.

**Population loading matrix.** Let $\varrho_1 > \varrho_2 > \cdots > \varrho_{q_0}$ be target column norms, and let $r(\cdot)$ be a permutation of $\{1, \ldots, q_0\}$ that assigns raw factor $j$ the target rank $r(j)$. The $j$th column of $\Lambda_0$ is drawn as follows. For a shared factor, a standard Gaussian vector in $\mathbb{R}^p$ is rescaled to Euclidean norm $\varrho_{r(j)}$. For a factor specific to view $v$, a standard Gaussian vector in $\mathbb{R}^{p_v}$ is rescaled to norm $\varrho_{r(j)}$ and placed in the rows of view $v$. Write the population SVD of the noiseless loading matrix, ordered by decreasing singular value as in Section S1, as

$$\Lambda_0 = V_0 D_0 R_0^\top, \qquad D_0 = \mathrm{diag}(d_1, \ldots, d_{q_0}),$$

with $R_0 \in \mathbb{R}^{q_0 \times q_0}$ orthogonal. The population SVD-canonical scores are

$$\eta_i = R_0^\top \nu_i \sim N(0, I_{q_0}).$$

The columns of $\Lambda_0$ are independent random directions in $\mathbb{R}^{1800}$ and are therefore nearly orthogonal, so $d_r \approx \varrho_r$. Where the target norms are well separated, the $r$th canonical factor $\eta_{ir}$ is close to $\pm\nu_{ij}$ for the raw factor $j$ with $r(j) = r$. Because $\Lambda_0$ is random, $R_0$ and the true canonical coefficients below are computed from each realization of $\Lambda_0$. All of these quantities are fixed before the omics noise is added.

**Subtype membership.** With subtype 1 as the reference class and no intercepts, the subtype labels $C_i \in \{1, 2, 3\}$ are drawn from

$$\log \frac{P(C_i = k \mid \nu_i)}{P(C_i = 1 \mid \nu_i)} = \nu_i^\top \alpha_k = \eta_i^\top \gamma_k, \qquad \gamma_k = R_0^\top \alpha_k, \qquad k = 2, 3,$$

with $\alpha_1 = \gamma_1 = 0$. The identity holds because $\nu_i = R_0 \eta_i$, so the true coefficients in the canonical basis are known exactly whether $\alpha_k$ or $\gamma_k$ is specified. For a set $\mathcal{A}$ of canonical directions, the share of subtype coefficient energy it carries is

$$C(\mathcal{A}) = \frac{\sum_{k=2}^{3} \sum_{j \in \mathcal{A}} \gamma_{jk}^2}{\sum_{k=2}^{3} \sum_{j=1}^{q_0} \gamma_{jk}^2}.$$

**Clinical outcome model.** Given $C_i = k$, the three-dimensional outcome is

$$Y_i = (V_i, x_{i1}, x_{i2})\, \beta_k + \epsilon_i, \qquad \epsilon_i \sim N_3(0, \sigma_k^2 I_3),$$

where $V_i \sim N(0, 1)$ is a subject-specific random effect and $x_{i1}, x_{i2} \sim \mathrm{Bernoulli}(0.5)$. The variables $V_i$, $x_{i1}$, $x_{i2}$ and $\epsilon_i$ are mutually independent and independent of $(\nu_i, X_i, C_i)$. The residual standard deviations are $\sigma_1 = 0.5$, $\sigma_2 = 0.8$ and $\sigma_3 = 0.25$, and

$$\beta_1 = \begin{pmatrix} 0.5 & 0.5 & 1 \\ 1 & 0 & 0.5 \\ 2 & 1 & 2 \end{pmatrix}, \qquad \beta_2 = \begin{pmatrix} 1 & 1 & 0.25 \\ 1 & 0 & 0.5 \\ -1 & 1 & 1 \end{pmatrix}, \qquad \beta_3 = \begin{pmatrix} 0.75 & 0.75 & 1.5 \\ 2 & 1 & 0 \\ -1 & 1 & 2 \end{pmatrix}.$$

The rows of $\beta_k$ correspond to $(V_i, x_{i1}, x_{i2})$ and the columns to the three outcome components.

#### Scenarios 1 and 2: sparse mechanism in the raw factors

**Latent structure.** Both scenarios have $q_0 = 29$ raw factors, ordered as 3 shared factors ($j = 1$–$3$), 3 factors specific to view 1 ($j = 4$–$6$), 3 factors specific to view 2 ($j = 7$–$9$), and 10 further factors specific to each of view 1 ($j = 10$–$19$) and view 2 ($j = 20$–$29$). Each view therefore loads on 16 factors. The target norms decay smoothly,

$$\varrho_r = 70\,(0.93)^{r-1} + 8, \qquad r = 1, \ldots, 29,$$

from $\varrho_1 = 78.0$ to $\varrho_{29} \approx 17.2$.

**Subtype mechanism.** Subtype membership depends on the five raw factors $\mathcal{J} = \{1, 2, 4, 7, 8\}$: the first two shared factors, the first factor specific to view 1, and the first two factors specific to view 2. The coefficients are

$$\alpha_{2,\mathcal{J}} = (-0.75,\ 0.90,\ -0.80,\ 0.70,\ -0.60)^\top, \qquad \alpha_{3,\mathcal{J}} = (0.80,\ -0.70,\ 0.85,\ -0.65,\ 0.75)^\top,$$

with $\alpha_{jk} = 0$ for $j \notin \mathcal{J}$, and membership is generated from $\nu_i^\top \alpha_k$. The same $\alpha_k$ are used in both scenarios, which differ only in the singular-value ranks assigned to the factors in $\mathcal{J}$.

**Scenario 1: signal in the leading SVD factors.** The factors in $\mathcal{J}$ receive the five largest target norms, with $r(1) = 1$, $r(2) = 2$, $r(4) = 3$, $r(7) = 4$ and $r(8) = 5$. The remaining 24 factors take ranks $6, \ldots, 29$ in their original order. The dominant canonical set is $\mathcal{A}_1 = \{1, \ldots, 5\}$, so the directions that explain the most omics variation are also those that carry the subtype signal.

**Scenario 2: signal in leading and intermediate SVD factors.** The factors in $\mathcal{J}$ receive ranks $r(1) = 1$, $r(2) = 2$, $r(4) = 6$, $r(7) = 10$ and $r(8) = 14$. The remaining 24 factors fill the other ranks,

$$\{3, 4, 5, 7, 8, 9, 11, 12, 13\} \cup \{15, \ldots, 29\},$$

in their original order. The dominant canonical set is $\mathcal{A}_2 = \{1, 2, 6, 10, 14\}$. Canonical factors 3–5 and 7–9 therefore explain more omics variation than factors 10 and 14 but carry negligible subtype signal. This scenario separates variance importance from subtype relevance and is the harder setting for outcome-guided selection of SVD factors.

**Approximate sparsity in the canonical basis.** Because $R_0$ is close to, but not exactly, a signed permutation, the canonical coefficients $\gamma_k = R_0^\top \alpha_k$ are nonzero in every coordinate, with most of their energy in $\mathcal{A}_1$ or $\mathcal{A}_2$. To guarantee this concentration for every realization, a draw of $\Lambda_0$ is accepted in Scenario $\ell \in \{1, 2\}$ only if $C(\mathcal{A}_\ell) \geq 0.95$; otherwise the loading matrix is redrawn. The true coefficient in these two scenarios is therefore approximately, not exactly, sparse. Condition **(B6)** holds with $S^\star = \{1, \ldots, 29\} \times \{2, 3\}$, so $s_\gamma = 58$, and the scenarios assess performance when a small residual signal is spread over all canonical directions.

#### Scenario 3: exactly sparse mechanism in the SVD basis

**Latent structure.** There are $q_0 = 80$ raw factors: 20 shared ($j = 1$–$20$), 30 specific to view 1 ($j = 21$–$50$) and 30 specific to view 2 ($j = 51$–$80$), so each view loads on 50 factors. Raw factor $j$ receives target rank $r(j) = j$, with

$$\varrho_r = \begin{cases} 120\,(0.70)^{r-1} + 12, & r = 1, \ldots, 8, \\ 4\,(0.96)^{r-9} + 2, & r = 9, \ldots, 80. \end{cases}$$

The leading eight norms fall from 132 to about 21.9 and the remaining 72 from 6.0 to about 2.2, so the spectrum has a sharp break after rank 8. A draw of $\Lambda_0$ is accepted only if the realized population singular values satisfy $d_8/d_9 \geq 2.5$; otherwise the loading matrix is redrawn.

**Subtype mechanism.** The coefficients are specified directly in the canonical basis and are exactly sparse, with support

$$\mathcal{A}_3 = \{1, \ldots, 8\} \cup \mathcal{W}, \qquad \mathcal{W} = \{12, 16, 20, 25, 30, 36, 43, 50, 58, 68, 74, 80\}, \qquad |\mathcal{A}_3| = 20.$$

On the eight leading directions,

$$\begin{aligned} \gamma_{2,1:8} &= (-0.90,\ 0.85,\ -0.80,\ 0.75,\ -0.70,\ 0.65,\ -0.60,\ 0.55)^\top, \\ \gamma_{3,1:8} &= (0.85,\ -0.80,\ 0.75,\ -0.70,\ 0.65,\ -0.60,\ 0.55,\ -0.50)^\top. \end{aligned}$$

On the 12 non-leading directions in $\mathcal{W}$, taken in increasing order, $\gamma_{k,\mathcal{W}} = c\, b_k$ with

$$\begin{aligned} b_2 &= (0.20, -0.18, 0.16, -0.14, 0.12, -0.10, 0.09, -0.08, 0.07, -0.06, 0.05, -0.04)^\top, \\ b_3 &= (-0.18, 0.16, -0.15, 0.13, -0.11, 0.10, -0.09, 0.08, -0.07, 0.06, -0.05, 0.04)^\top. \end{aligned}$$

The scale $c$ is chosen so that the leading eight directions carry exactly 97% of the coefficient energy, $C(\{1, \ldots, 8\}) = 0.97$, which gives

$$c = \left\{ \frac{0.03 \sum_{k=2}^{3} \|\gamma_{k,1:8}\|_2^2}{0.97 \sum_{k=2}^{3} \|b_k\|_2^2} \right\}^{1/2} = \left( \frac{0.03 \times 8.06}{0.97 \times 0.3157} \right)^{1/2} \approx 0.889.$$

All other coordinates of $\gamma_k$ are exactly zero, and subtype membership is generated directly from $\eta_i^\top \gamma_k$. The equivalent raw-factor coefficients $\alpha_k = R_0 \gamma_k$ are generally dense. The sparsity in this scenario therefore holds in the canonical basis, as in condition **(B6)**, with $s_\gamma = 40$ (20 directions for each of the two non-reference subtypes).

#### Parameter evaluation

In every scenario the true canonical coefficients $\gamma_k$ are known for each realization of $\Lambda_0$, so estimation can be assessed directly in the SVD coordinate system. After the estimated canonical factors are matched to the population factors for permutation and sign, the coefficient-wise bias and mean squared error are

$$\mathrm{Bias}(\widehat{\gamma}_{jk}) = \mathbb{E}(\widehat{\gamma}_{jk} - \gamma_{jk}), \qquad \mathrm{MSE}(\widehat{\gamma}_{jk}) = \mathbb{E}\{(\widehat{\gamma}_{jk} - \gamma_{jk})^2\}.$$

Because Scenarios 1 and 2 have small nonzero coefficients outside the dominant set, overall accuracy is also assessed through the subtype linear predictors $\ell_{ik} = \eta_i^\top \gamma_k$ and $\widehat{\ell}_{ik} = \widehat{\eta}_i^\top \widehat{\gamma}_k$, using

$$\mathrm{MSE}_{\mathrm{LP}} = \frac{1}{n(K-1)} \sum_{i=1}^{n} \sum_{k=2}^{K} (\widehat{\ell}_{ik} - \ell_{ik})^2.$$

### S4. Simulations for Tuning Criteria Evaluation

The three tuning criteria exhibited different behaviors in selecting the sparsity level and the number of clusters. As shown in Table S2, under Scenario 1, Bayesian GFA retained, on average, 98.65, 87.07, and 77.40 latent factors for $n = 200$, 400, and 600, respectively. The subsequent sparse subtype-membership model retained a substantially smaller subset of SVD-canonical factors. Cross-validation selected on average 17.09, 25.54, and 23.08 SVD factors, whereas AIC selected 22.15, 13.45, and 16.63. BIC produced the sparsest solutions, retaining only 3.54, 4.64, and 5.26 factors on average. Thus, the SVD canonicalization followed by $\ell_1$-penalized subtype modeling substantially reduced the effective dimension of the GFA representation and concentrated subtype-relevant information in a smaller collection of latent features.

For selection of the number of clusters, the true value was $K = 3$. Cross-validation selected the correct number of clusters in 73% of replicates at $n = 200$ and in 100% of replicates at both $n = 400$ and $n = 600$. BIC selected $K = 3$ in 56% of replicates at $n = 200$ and also reached 100% accuracy at the two larger sample sizes. In contrast, AIC showed a tendency to overestimate the number of clusters, selecting $K = 4$ in 88%, 75%, and 70% of replicates for $n = 200$, 400, and 600, respectively. Taken together, these results suggest that cross-validation provides a favorable balance between recovering the underlying cluster structure and retaining a parsimonious set of subtype-informative SVD-canonical factors.

Table S2: Feature and cluster selection results under Scenario 1. The average GFA dimension denotes the average number of latent factors retained by Bayesian GFA across simulation replicates. Selected CV, AIC, and BIC report the average numbers of SVD factors selected by the corresponding criteria. Cluster-selection proportions are reported in the order $K = 2/K = 3/K = 4$, where the true number of clusters is $K = 3$.

| $n$ | Average GFA dimension | No. selected SVD factors | | | Selected $K = 2, 3, 4$ proportions | | |
|---|---|---|---|---|---|---|---|
| | | CV | AIC | BIC | CV | AIC | BIC |
| 200 | 98.65 | 17.09 | 22.15 | 3.54 | 0.27 / 0.73 / 0.00 | 0.00 / 0.12 / 0.88 | 0.44 / 0.56 / 0.00 |
| 400 | 87.07 | 25.54 | 13.45 | 4.64 | 0.00 / 1.00 / 0.00 | 0.00 / 0.25 / 0.75 | 0.00 / 1.00 / 0.00 |
| 600 | 77.40 | 23.08 | 16.63 | 5.26 | 0.00 / 1.00 / 0.00 | 0.00 / 0.30 / 0.70 | 0.00 / 1.00 / 0.00 |

### S5. Additional Details of the EFIGA Analysis

The proportion of variance explained by Bayesian GFA with 200 factors is shown in Figure S1.

#### S5.1 Data Sources and Preprocessing

**Plasma biomarkers.** The four outcomes were p-tau217, A$\beta$40/A$\beta$42, NfL, and GFAP, which represent complementary aspects of AD-related pathology, neurodegeneration, and neuroinflammation. They were measured in duplicate from a single blood draw on the Quanterix Simoa HD-X platform, following previously described EFIGA assay procedures (Honig et al., 2023). Biomarker values were $\log_{10}$-transformed and standardized before MVClust model fitting.

Figure S1: **Proportion of variance explained by Bayesian group factor analysis (GFA).**

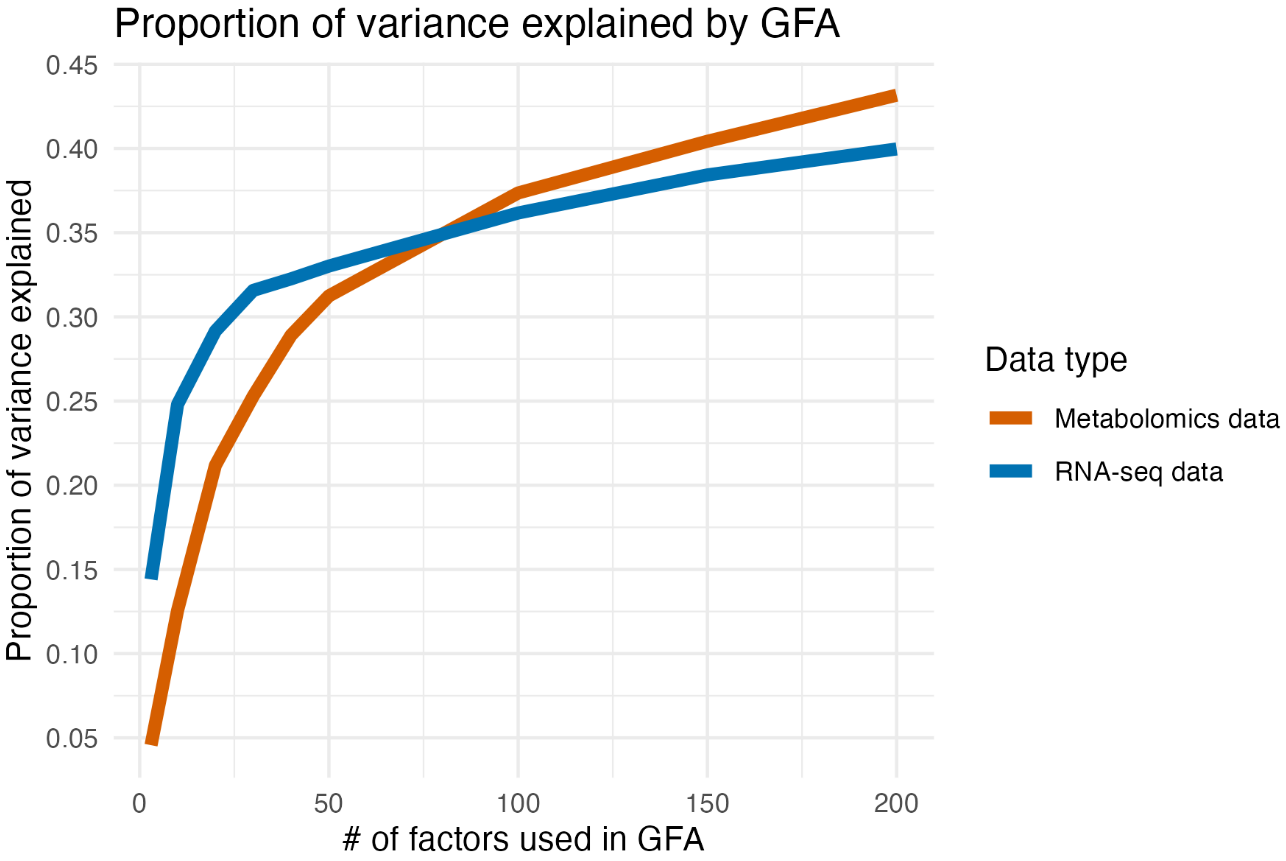

**Cognitive measures.** Longitudinal cognitive performance in EFIGA was assessed using 15 neuropsychological measures covering memory, language, executive function, and visuospatial function (Mukherjee et al., 2023). Higher scores indicate better performance. Baseline cognitive performance summarized in Table S3 corresponds to each participant's earliest recorded cognitive assessment.

**Covariates.** The biomarker outcome models included age, sex, education, APOE $\varepsilon4$ carrier status, hypertension, diabetes, heart disease, and BMI. Clinical assessments were collected longitudinally, whereas plasma biomarkers were measured at a single blood draw. For each participant, we selected the clinical assessment whose evaluation age was closest to the age at blood draw and matched its covariate measurements to the biomarker observations. The age difference between the selected clinical assessment and blood draw was included as an additional adjustment variable in the biomarker outcome models. Hypertension was defined as a prior history of the condition, measured systolic blood pressure $\geq 140$ mmHg or diastolic blood pressure $\geq 90$ mmHg, or the use of antihypertensive medications (e.g., beta-blockers, ACE inhibitors, diuretics, calcium-channel blockers). Diabetes was determined by a self-reported diagnosis or the use of insulin or oral hypoglycemic agents. Heart disease was defined by a self-reported history of myocardial infarction, congestive heart failure, or other cardiac conditions, as well as the use of cardiac medications (e.g., digitalis, digoxin, or other antiarrhythmics) (Lee et al., 2022, 2023).

**RNA sequencing and preprocessing.** Initial RNA-seq processing followed the FunGen-xQTL computational protocol, which provides workflows for sequencing quality control, alignment, and expression quantification (https://github.com/StatFunGen/xqtl-protocol).

For MVClust, processed expression measurements on the log2 scale were adjusted for demographic and sequencing-related covariates. Age and sex were retained throughout covariate selection. Technical covariates were selected iteratively according to their associations with the first 20 principal components of residualized expression data, following the previously described strategy (Lee et al., 2023). All 11 candidate technical covariates were retained: log-transformed estimated library size; percentages of coding, intronic, intergenic, and ribosomal bases; percentage of aligned reads; percentage duplication; median 5-prime bias; median 3-prime bias; median 5-prime-to-3-prime bias; and median coefficient of variation of coverage. Gene-specific expression models were fitted with these 13 covariates, and the resulting residuals were used as the transcriptomic input for MVClust.

**Plasma metabolomics and preprocessing.** Untargeted plasma metabolomics was performed using hydrophilic interaction chromatography under positive ionization (HILPOS) and C18 chromatography under negative ionization (C18NEG), coupled to high-resolution mass spectrometry. Sample preparation, triplicate measurements, feature detection, peak alignment, and batch correction followed previously described procedures (Vardarajan et al., 2024; Kalia et al., 2026). For MVClust, log10-transformed metabolomic measurements were adjusted for age and sex using feature-specific linear regression models fitted separately within each platform. Residuals from the two platforms were combined to form the metabolomic input for MVClust.

#### S5.2 Summary and Comparison of Participant Characteristics

Participant characteristics across the MVClust-identified subgroups are summarized in Table S3. Continuous variables were summarized as means and binary variables as percentages, using nonmissing observations for each variable. Plasma biomarkers were summarized as means of $\log_{10}$-transformed measurements before standardization. Baseline cognitive performance was defined as each participant's earliest recorded cognitive assessment.

Overall comparisons across the three subgroups were performed using Welch's one-way ANOVA for continuous variables and Pearson's chi-squared test for binary variables. All reported $P$-values were unadjusted for multiple comparisons.

#### S5.3 Importance Ranking of Multi-Omics Features Based on MVClust

To quantify the contribution of individual omics features to subtype identification, we propagated the subtype-membership information from the SVD-canonical latent factors back to the original molecular features. Let $\gamma_{rk}$ denote the multinomial logistic regression coefficient of the $r$th SVD-canonical factor for subtype $k$, with subtype 1 serving as the reference class. We first define the importance of SVD-canonical factor $r$ as

$$w_r = \sum_{k=2}^{K} |\gamma_{rk}|.$$

Thus, an SVD-canonical factor receives greater importance when its corresponding latent score is more strongly associated with subtype membership across the non-reference classes. The multinomial intercepts are excluded from this calculation.

Let $L_{rj}$ denote the loading of molecular feature $j$ on the $r$th SVD-canonical factor, where the loadings correspond to the standardized SVD-canonical scores used in the fitted MVClust model. The importance of feature $j$ is then defined as

$$I_j = \sum_{r=1}^{q} |L_{rj}| \, w_r = \sum_{r=1}^{q} |L_{rj}| \left( \sum_{k=2}^{K} |\gamma_{rk}| \right),$$

where $q$ denotes the dimension of the SVD-canonical latent representation. This measure assigns greater importance to molecular features that load strongly on latent factors that are, in turn, strongly associated with subtype membership. Absolute values are used for both the loadings and multinomial coefficients so that contributions in opposite directions do not cancel. RNA-seq and metabolomic features were ranked separately according to $I_j$ for downstream interpretation.

#### S5.4 Differential Expression Analysis And Pathway Enrichment Analysis

Differential gene expression analyses were performed to identify genes whose expression differed between subgroups. For each gene, the covariate-adjusted expression residuals were regressed on subgroup membership for three pairwise contrasts: Broadly altered versus Low-burden, Intermediate-burden versus Low-burden, and Broadly altered versus Intermediate-burden. Within each contrast, genes with a Benjamini–Hochberg false discovery rate (FDR) $< 0.05$ were considered differentially expressed. To evaluate pathway-level differences, gene set enrichment analysis (GSEA; Subramanian et al. (2005)) was performed using Gene Ontology Biological Process terms, implemented in the R package clusterProfiler (Wu et al., 2021). For each contrast, genes were ranked by their estimated subgroup coefficients, and pathways containing 100-500 genes with FDR $< 0.05$ were considered significantly enriched. Pathways with a positive or negative normalized enrichment score were classified as upregulated or downregulated, respectively, in the first subgroup of each contrast relative to the second. The ten pathways with the smallest FDR in each direction are shown in Figure 4b.

Table S3: **Participant characteristics across MVClust-identified subgroups.**

| | *Low-burden* | *Intermediate-burden* | *Broadly altered* | $P$-value |
|---|---:|---:|---:|---:|
| Cohort size | 304 | 52 | 255 | – |
| **Demographic, clinical, and genetic** | | | | |
| Sex (Female) | 33.0% | 46.0% | 33.0% | 0.154 |
| Age at blood draw | 70.12 | 71.19 | 71.25 | 0.210 |
| Education $> 8$ years | 16.0% | 10.0% | 18.0% | 0.361 |
| *APOE* $\varepsilon4$ carrier | 33.0% | 38.0% | 38.0% | 0.447 |
| **Vascular risk factor** | | | | |
| Hypertension | 67.8% | 75.0% | 77.3% | 0.040 |
| Diabetes | 21.1% | 32.7% | 34.1% | 0.002 |
| Heart disease | 4.9% | 11.5% | 6.3% | 0.180 |
| BMI | 27.41 | 28.57 | 27.01 | 0.161 |
| **Plasma biomarkers** | | | | |
| Clinical AD | 13.5% | 21.2% | 32.2% | $< 0.001$ |
| p-tau217 | -0.563 | -0.416 | -0.393 | $< 0.001$ |
| A$\beta$40/A$\beta$42 | 1.278 | 1.450 | 1.307 | $< 0.001$ |
| NfL | 1.017 | 1.417 | 1.316 | $< 0.001$ |
| GFAP | 2.013 | 2.148 | 2.215 | $< 0.001$ |
| **Cognitive performance** | | | | |
| **Memory** | | | | |
| Orientation | 8.93 | 8.85 | 8.66 | 0.102 |
| Total recall | 35.88 | 32.48 | 33.43 | 0.009 |
| Delayed recall | 4.35 | 3.87 | 3.85 | 0.015 |
| Delayed recognition | 9.96 | 9.10 | 9.14 | $< 0.001$ |
| Benton recognition | 4.93 | 4.15 | 4.67 | 0.038 |
| **Executive function** | | | | |
| Similarities | 6.59 | 6.31 | 5.70 | 0.100 |
| Identities/oddities (same) | 7.17 | 6.98 | 7.06 | 0.208 |
| Identities/oddities (different) | 6.42 | 6.06 | 6.12 | 0.061 |
| **Language** | | | | |
| Naming total | 12.17 | 11.88 | 11.85 | 0.221 |
| CFL fluency | 18.86 | 17.19 | 17.69 | 0.452 |
| Animal fluency | 11.98 | 11.71 | 11.84 | 0.879 |
| Repetition | 6.43 | 6.04 | 6.24 | 0.266 |
| Comprehension | 4.39 | 4.41 | 4.33 | 0.871 |
| **Visuospatial** | | | | |
| Rosen | 2.36 | 1.86 | 1.85 | 0.003 |
| Benton matching | 6.44 | 6.00 | 6.06 | 0.169 |
